# How should sub-cellular spatial transcriptomics be quality controlled? A guideline from a benchmark with injected damage

**DOI:** 10.64898/2026.12.23.776539

**Authors:** Chun-Ting Lin, Chia-Shan Hsieh

**Affiliations:** Taiwan Genomic Industry Alliance Inc., Taiwan

**Keywords:** spatial transcriptomics, Visium HD, quality control, binning resolution, spatial outlier detection, sequencing depth, benchmarking

## Abstract

**Background:** Sub-cellular spatial transcriptomics is often analysed in bins smaller than a cell, yet its quality control (QC) methods are largely inherited from single-cell or spot-based assays. Their impact on the data has rarely been quantified, because spatial QC lacks ground truth.

**Results:** We injected synthetic low-quality regions (LQRs) of known position, diameter and type into 40 Visium HD sections at four sequencing depths. We scored each QC method by recall and false-positive rate. On these synthetic LQRs, QC failed in three ways. First, a neighbourhood test recovered a significantly smaller share of each LQR as LQR diameter increased, and flagged almost none of a 256 µm-diameter LQR. Second, a section-wide test removed significantly more non-LQR tissue as sequencing depth dropped, and reduced downstream clustering agreement across depths. Third, a region test detected significantly less of the signal-loss LQRs as sequencing depth dropped. The aggregation-and-projection (A&P) approach, which runs QC on coarser bins and returns each verdict to the native 8 µm bins, mitigated all three failures, but missed the smallest LQRs and removed more intact tissue at the edge. No approach was best in every simulated condition; the best depended on sequencing depth and damage diameter and location.

**Conclusions:** From this simulation benchmark, we propose a QC procedure that sets the test and bin size by sequencing depth and expected damage diameter and location. Its settings are starting points to be checked in each study.

## Background

Quality control (QC) of single-cell transcriptomics data conventionally discards observations whose library size, number of detected genes or mitochondrial fraction lies several median absolute deviations (MADs) from the sample median [1,2]. These rules were established for dissociated single cells, each of which can yield thousands of measured molecules. By contrast, sub-cellular spatial platforms, such as Visium HD [3], Stereo-seq [4] and high-definition spatial transcriptomics (HDST) [5], capture transcripts on grids finer than a cell. Their data are still often analysed in bins that hold only part of a cell. Visium HD, for instance, captures on a 2 µm grid but is usually analysed in 8 µm bins [3]. Two widely used pipelines diverge in how they handle its QC. Seurat retains every in-tissue bin [6,7], so any damaged tissue remains in the analysis. The Bioconductor literature instead describes removing 8 µm bins with fewer than 100 unique molecular identifiers (UMIs) [8], and its worked example keeps 16 µm bins with more than 400 UMIs before applying SpotSweeper. A cutoff stated in absolute counts is simple to apply, yet it may also discard intact bins that were merely sequenced shallowly.

Most QC methods applied to spatial transcriptomics were designed for observations larger than a sub-cellular bin. They fall into three families, distinguished by the criterion that deems a bin damaged. Section-wide tests, such as the MAD threshold [2], compare each bin with thresholds set for the whole section. This family also encompasses the mixture model of miQC [9], fitted to the whole section, and the fixed UMI cutoff described above, which applies a single value to every bin. Neighbourhood tests, such as SpotSweeper [10], compare each bin with its nearest neighbours instead. A region test, such as SpatialArtifacts, couples a section-wide test with a region step [11]. It flags bins with low values of the chosen metric but removes them only where they form a contiguous region. BLADE, by contrast, targets artefacts at particular locations, such as the tissue edge and the border of the capture area [12].

Two intrinsic features of sub-cellular data may challenge each family: (1) each bin holds few molecules, and (2) bins are substantially smaller than the damage. As sequencing depth drops, a section-wide threshold is expected to mistake shallowly sampled intact bins for damaged ones. SpotSweeper was developed mainly on Visium v1 [10,13], whose spots are considerably larger than the bins of Visium HD, although its authors also applied it to 8 µm Visium HD bins [10]. SpotSweeper-py adapts the method to Visium HD by adjusting its neighbourhood parameters [14]. However, a damaged bin may go unflagged when it and its neighbours together cover less area than the damage, as it is then compared mainly with other damaged bins. SpatialArtifacts accepts only the 8 and 16 µm bins of Visium HD. Away from the border of the capture area, it removes only regions of at least 1,280 µm², so smaller damage may be missed. Because its filtering metric is either library size or the number of detected genes [11], damage that raises the mitochondrial fraction may go undetected.

The aggregation-and-projection (A&P) approach runs QC on larger bins summed from the native 8 µm bins and projects each verdict back onto the 8 µm bins they contain, so the analysis retains its resolution. Coarser bins have been used before, for QC on the 16 µm bins of the Bioconductor workflow [8] and, in Pseudovisium, to summarise high-resolution data in hexagonal bins [15]; in both cases, the analysis then proceeds on the coarser bins. We propose it here as a simple remedy for these challenges. Its rationale is straightforward: a larger bin carries more molecules, and its neighbours cover more tissue. We therefore benchmark QC tests with and without A&P.

A fair benchmark, however, requires damage whose position is known. To this end, we inject two types of synthetic low-quality regions (LQRs) of known position and diameter into 40 public Visium HD sections, spanning probe-based and 3′ polyA chemistries. Sections are thinned to four sequencing depths. We then score each QC method by its recall, the share of injected damage it removes, and its false-positive rate, the share of non-LQR tissue it removes (**Figure 1**).

**Figure 1.**
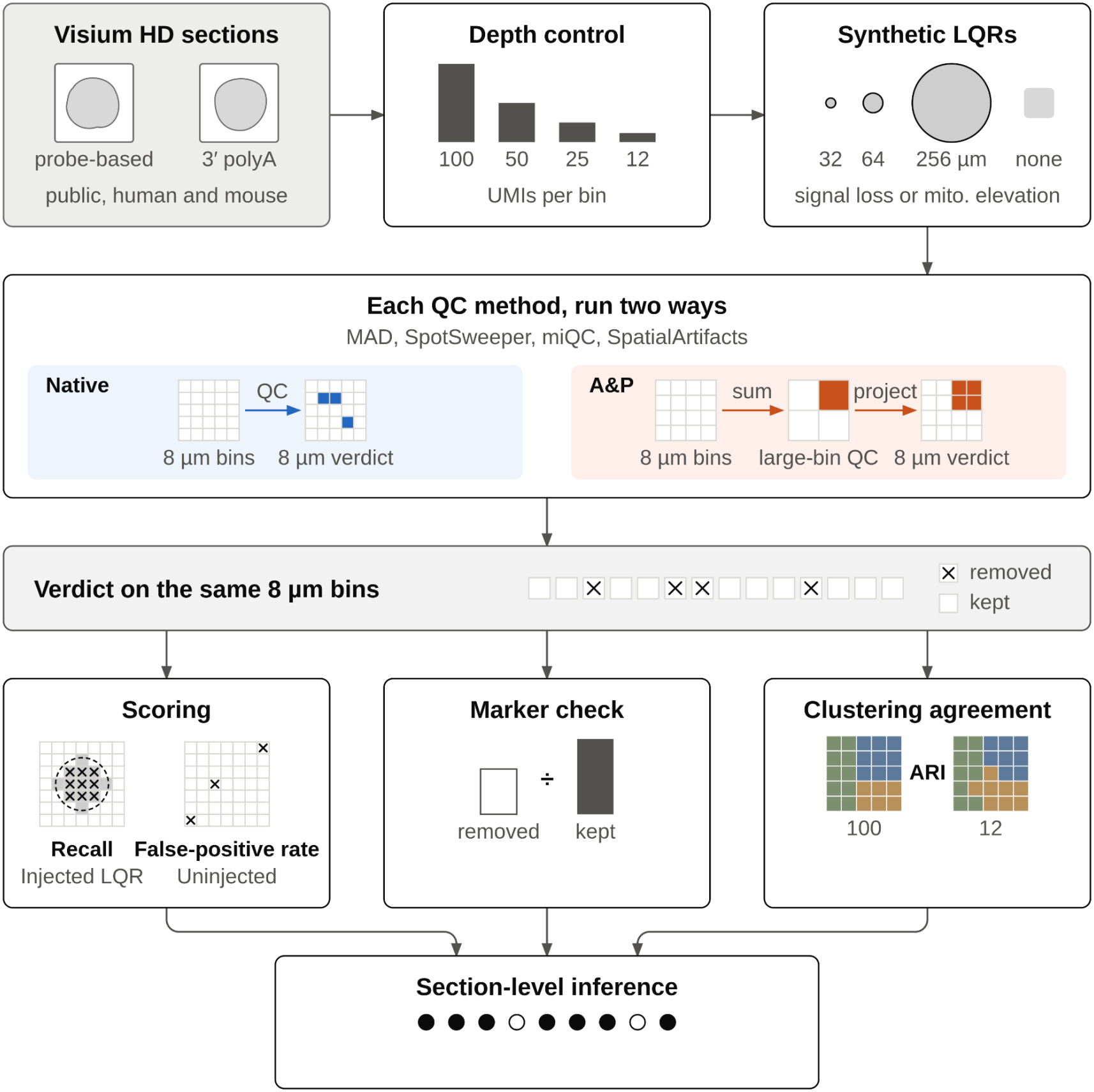
Study design. Boxes are the steps of the benchmark and arrows their order. ×, removed bin; dashed circle, injected LQR. Each dot in the last box is one section, the unit of every test. A&P, aggregation and projection; ARI, adjusted Rand index; LQR, low-quality region; MAD, median absolute deviation; mito., mitochondrial; UMI, unique molecular identifier.

With this design, we measure these problems across sections and sequencing depths, and test whether, and how, A&P resolves them. We also assess the implications of each QC choice for downstream analysis. Together, these analyses serve as the foundation for a QC guideline that researchers can apply to their own sub-cellular spatial transcriptomics data.

## Results

In the seven 3′ polyA sections, each comparison below pointed in the same direction as in the probe-based sections, in every section that differed (*p* ≤ 0.031), unless stated otherwise.

### QC on native bins

On native 8 µm bins, the recall of the neighbourhood test, SpotSweeper, declined as LQR diameter increased (**Figure 2a**). At 100 UMIs per bin it recalled a median of 59.8%, 5.8% and 0.3% of the 32, 64 and 256 µm-diameter signal-loss LQRs in probe-based sections (n = 28), and 72.3%, 6.6% and 0.4% of the mitochondrial LQRs. It recalled less of a 64 µm-diameter LQR than of a 32 µm-diameter LQR in 28 and 27 of 28 probe-based sections for the two LQR types (*p* < 0.001). At 12 UMIs per bin it also missed most of the 32 µm-diameter LQRs (**Figure 2b**), recalling only 19.1% of the signal-loss and 6.2% of the mitochondrial LQRs (n = 33), less than at 100 UMIs per bin in 27 and 28 of 28 probe-based sections (*p* < 0.001). Results for every LQR diameter and depth are shown in **Supplementary Figs. S1 and S2**.

**Figure 2.**
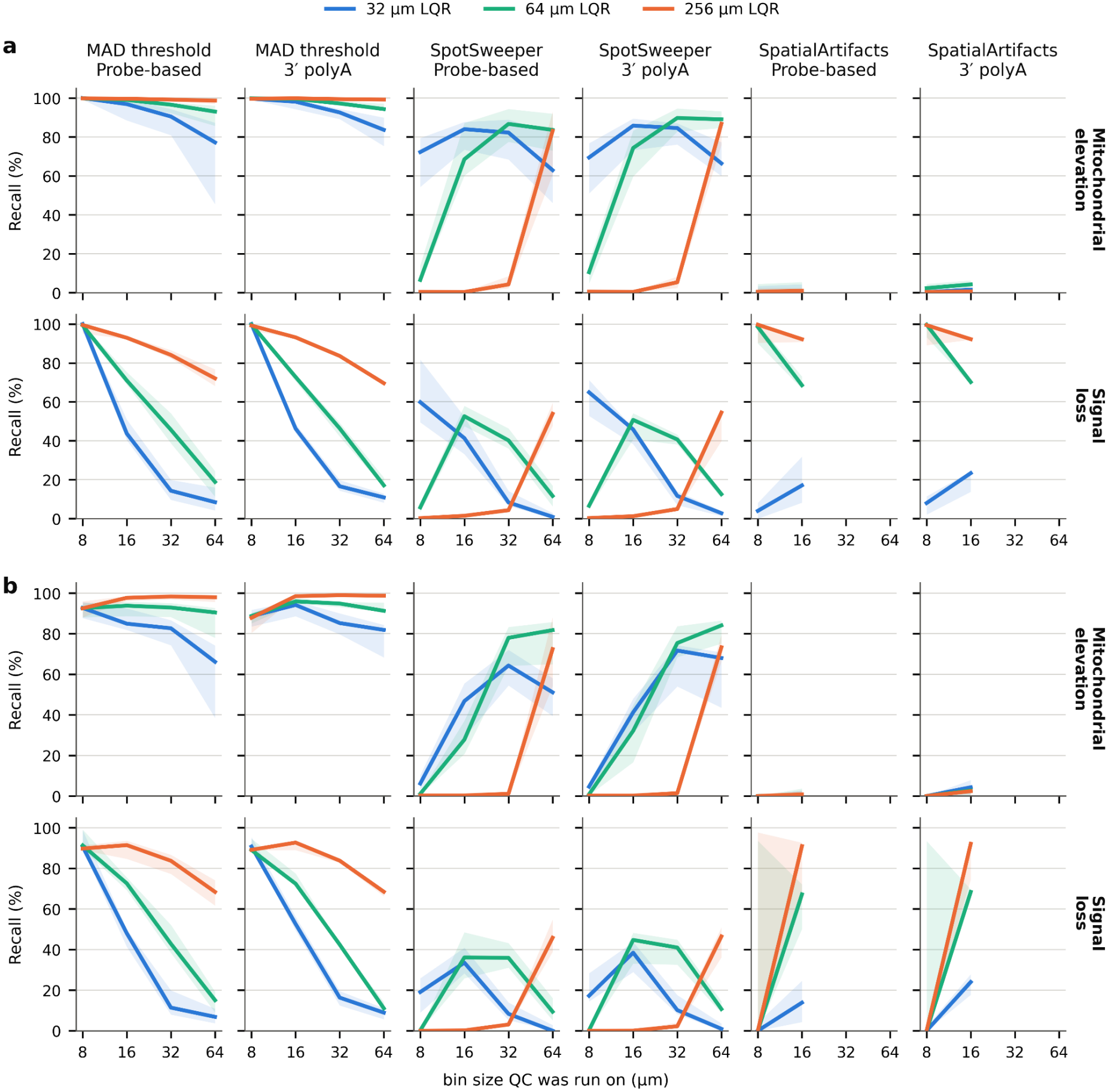
Recall against the bin size QC was run on. Sequencing depth is 100 **(a)** and 12 (**b**) UMIs per 8 µm bin. On the x axis, 8 µm is the native bin; at 16, 32 and 64 µm, QC is run with A&P. Columns are the QC method and chemistry, and rows the LQR type. Colour gives the LQR diameter. Lines are medians over sections, and shaded bands are interquartile ranges. Where recall is bimodal across sections, the band stretches from 0 to nearly 100%, as for SpatialArtifacts on 8 µm bins at 12 UMIs per bin. SpatialArtifacts accepts 8 and 16 µm bins only. Probe-based sections, n = 28 at 100 UMIs per bin and 33 at 12; 3′ polyA sections, n = 7.

The section-wide test, the MAD threshold, removed progressively more non-LQR tissue as sequencing depth dropped (**Figure 3**). In the uninjected condition it removed a median of 7.3%, 9.4%, 21.6% and 33.2% of probe-based tissue at 100, 50, 25 and 12 UMIs per bin (n = 28, 33, 33 and 33). Within a section, the false-positive rate at 12 UMIs per bin exceeded that at 100 in 24 of 28 probe-based sections (*p* < 0.001), by a median of 23.9 percentage points. In 3′ polyA sections it rose from 8.3% to 18.9%, and was higher at 12 in 6 of 7 (*p* = 0.13). SpotSweeper, by contrast, removed little at every depth: 0.3% of probe-based tissue at 100 UMIs per bin and 0.2% at 12 (n = 28 and 33; *p* = 0.18). The bins that the MAD threshold and SpotSweeper removed on 8 µm bins carried less marker RNA than matched kept bins (**Supplementary S1, S2**; **Supplementary Fig. S3**). The two other section-wide tests also failed on native bins: the adapted fixed cutoff of 100 UMIs per 8 µm bin removed most of the tissue at every depth, and miQC [9] often could not be fitted (**Supplementary Fig. S4**; **Supplementary S3, S4**).

**Figure 3.**
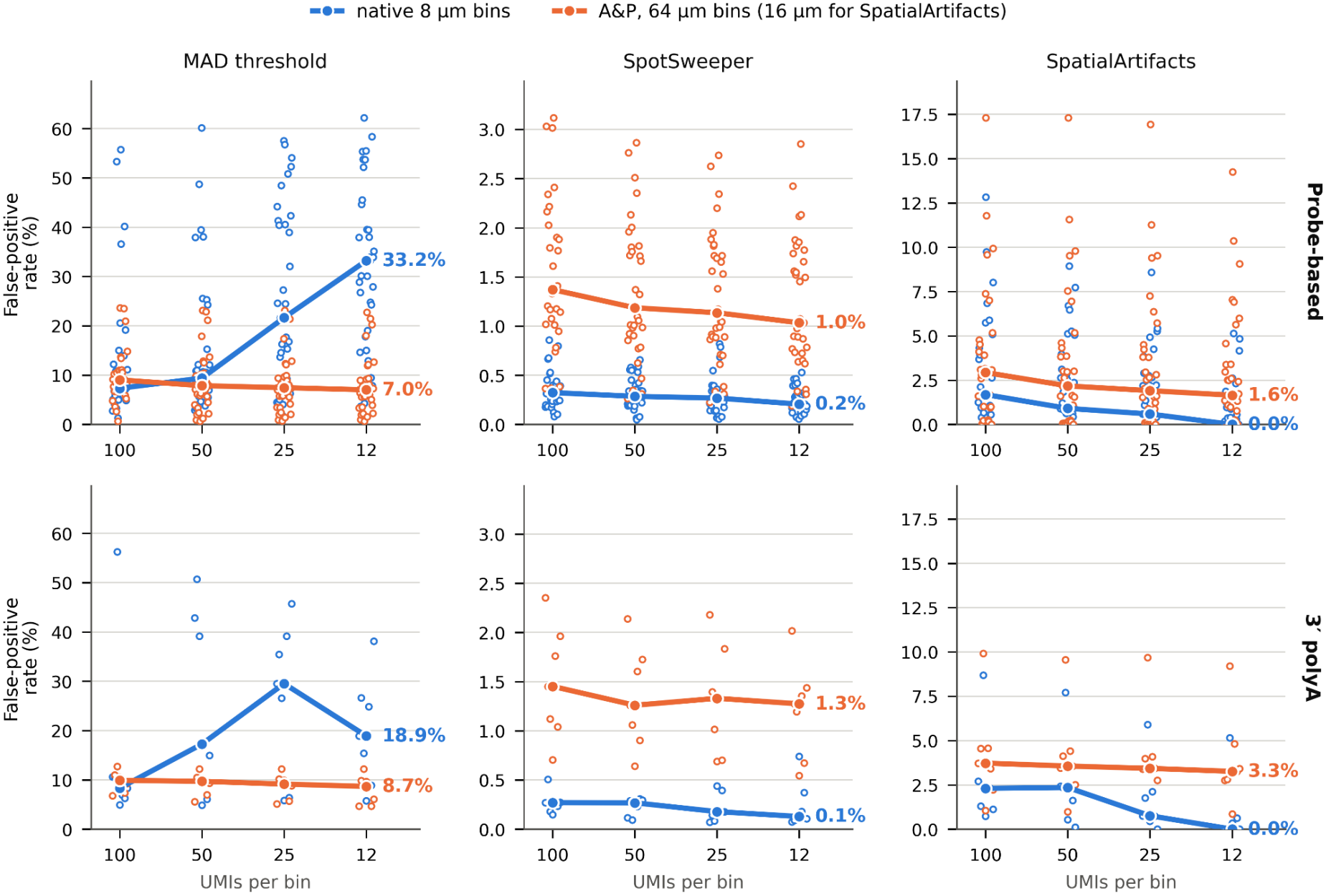
False-positive rate against sequencing depth. The false-positive rate is the share of in-tissue bins removed on the uninjected condition. Columns are the QC method, each with its own y-axis scale, and rows the chemistry. Blue, native 8 µm bins; orange, A&P on 64 µm bins (16 µm for SpatialArtifacts, which accepts 8 and 16 µm bins only). Large dots joined by lines are medians over sections, and small dots are individual sections. The numbers at the right are the medians at 12 UMIs per bin. Probe-based sections, n = 28 at 100 UMIs per bin and 33 at 50, 25 and 12; 3′ polyA sections, n = 7.

The region test, SpatialArtifacts, recalled less of the signal-loss LQRs as sequencing depth dropped (**Figure 2**). On 8 µm bins it recalled 98.5% of the 64 µm-diameter and 99.7% of the 256 µm-diameter signal-loss LQRs at 100 UMIs per bin, but 0.0% of both at 12. Recall was lower at 12 in 24 of 28 probe-based sections for each diameter (*p* < 0.001; **Supplementary Table S1**). Conversely, its false-positive rate fell as depth dropped, from 1.7% to 0.0% in probe-based sections, and was lower at 12 in 23 of 28 (*p* < 0.001; **Figure 3**). At 12 UMIs per bin it removed no bins at all in 17 of 33 probe-based and 4 of 7 3′ polyA sections (**Supplementary S5**).

Without a filter, the clusterings of a section at 100 and 12 UMIs per bin agreed at a median ARI [16] of 0.189 (n = 35; **Figure 4**). The MAD threshold on 8 µm bins lowered the ARI in 23 of 28 probe-based sections, by a median of 0.090 (*p* < 0.001), and in 5 of 7 3′ polyA sections (*p* = 0.45). Neither SpotSweeper nor SpatialArtifacts on 8 µm bins lowered the ARI significantly, with a median drop of 0.003 for each. Among probe-based sections, the ARI was lower in 16 of 28 with SpotSweeper (*p* = 0.57) and in 16 of 24 with SpatialArtifacts after excluding four ties (*p* = 0.15). Across probe-based sections, the change in the MAD threshold’s false-positive rate between 100 and 12 UMIs per bin was correlated with the change in ARI (Spearman ρ = −0.73, *p* < 0.001, n = 28). In the human colon cancer section, the threshold on 8 µm bins removed 45.5% of the bins at 12 UMIs per bin. The clustering then fragmented into 76 clusters, against 23 without a filter and 18 with A&P on 64 µm bins (Figure 4a; four sections in Supplementary Fig. S5).

**Figure 4.**
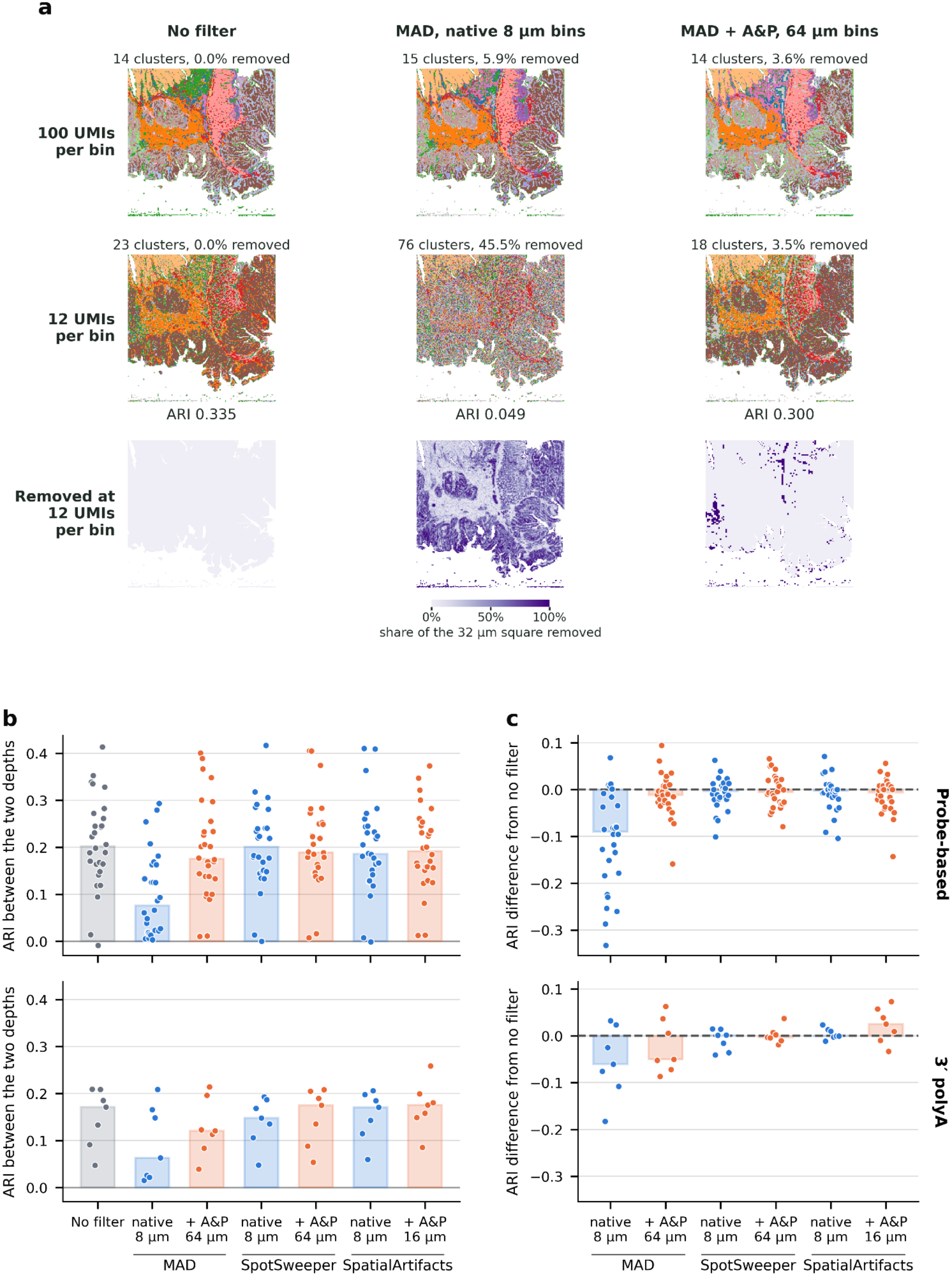
Agreement between the clusterings of one section at two sequencing depths. **a**, One human colon cancer section. Columns are no filter, the MAD threshold on native 8 µm bins and the same threshold with A&P on 64 µm bins. The first two rows are the clusterings at 100 and 12 UMIs per bin, in 32 µm squares. Colours are clusters, matched to those of the unfiltered clustering at 100 UMIs per bin; grey marks a square removed entirely. Above each map are its number of clusters and the share of 8 µm bins removed; below each pair is the ARI between the two clusters. The third row shades each square by the share of its 8 µm bins removed at 12 UMIs per bin. **b**, ARI between the clusterings at 100 and 12 UMIs per bin in every section, after the same QC arm was applied at both depths. **c**, Difference in ARI from no filter in the same section; the dashed line marks no difference. Grey, no filter; blue, native 8 µm bins; orange, A&P. Bars are medians, and dots individual sections. Rows in **b** and **c** are probe-based (n = 28) and 3′ polyA sections (n = 7).

### QC with A&P

With A&P on 64 µm bins, SpotSweeper recalled 53.9% of the 256 µm-diameter signal-loss and 83.2% of the mitochondrial LQRs at 100 UMIs per bin, and 45.8% and 72.4% at 12 (**Figure 2**). This exceeded recall on 8 µm bins in 28 of 28 probe-based sections at 100 UMIs per bin and in 33 and 32 of 33 at 12 (*p* < 0.001). Its F1 for these LQRs rose from below 1% on 8 µm bins to 54.4% and 61.0% on 64 µm bins at 100 UMIs per bin, and to 49.2% and 63.0% at 12 (**Figure 5**). On 16 µm bins, SpotSweeper recalled more of the 64 µm-diameter LQRs of both types than on 8 µm bins at both depths, and more of the 32 µm-diameter LQRs at 12 UMIs per bin. These gains held in at least 26 of 28 probe-based sections at 100 UMIs per bin and 32 of 33 at 12 (*p* < 0.001). On these bins, however, it recalled at most 1.5% of the 256 µm-diameter LQRs. Recall and false-positive rate of each method for 256 µm-diameter LQRs are plotted together in **Supplementary Fig. S6**.

**Figure 5.**
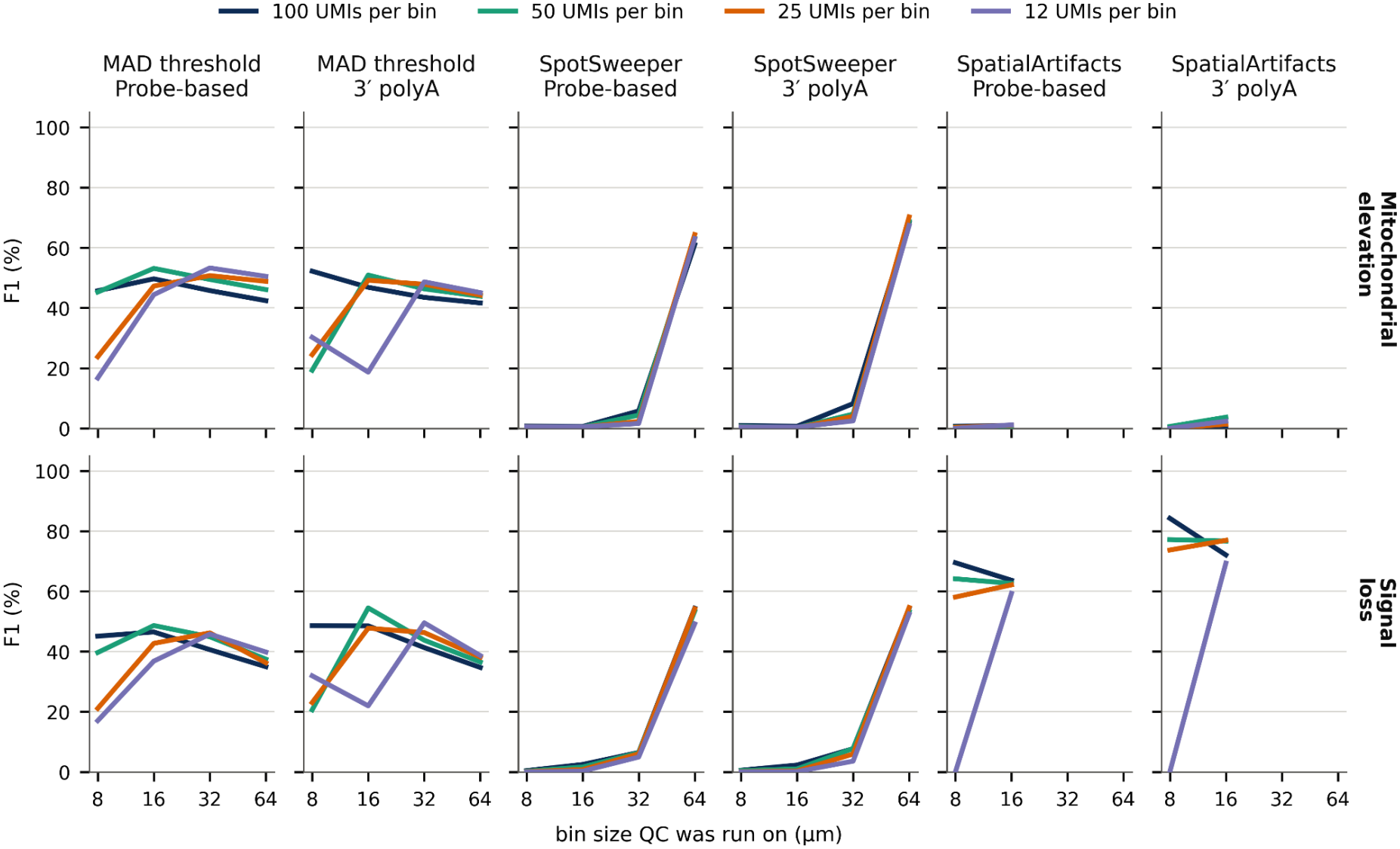
F1 for 256 µm-diameter LQRs against the bin size QC was run on. F1 is the harmonic mean of recall and precision, shown as a percentage. Colour gives the sequencing depth. On the x axis, 8 µm is the native bin; at 16, 32 and 64 µm, QC is run with A&P. Columns are the QC method and chemistry, and rows the LQR type. Lines are medians over sections; interquartile ranges are omitted for legibility. SpatialArtifacts accepts 8 and 16 µm bins only. Probe-based sections, n = 28 at 100 UMIs per bin and 33 at the other depths; 3′ polyA sections, n = 7.

With A&P, the false-positive rate of the MAD threshold no longer rose as sequencing depth dropped (**Figure 3**). On 64 µm bins it removed 9.0%, 7.9%, 7.5% and 7.0% of probe-based tissue at the four depths. Within a section, it fell rather than rose between 100 and 12 UMIs per bin in all 27 probe-based sections whose rate changed (*p* < 0.001). At 12 UMIs per bin, the rate on 16, 32 and 64 µm bins (9.5%, 6.5% and 7.0%) was lower than on 8 µm bins (33.2%) in 27, 32 and 33 of 33 probe-based sections (*p* < 0.001). The false-positive rate of SpotSweeper rose with bin size but stayed below 2%: 1.4% on 64 µm bins at 100 UMIs per bin and 1.0% at 12, more than on 8 µm bins in 28 of 28 and 32 of 33 probe-based sections (*p* < 0.001; **Figure 3**). On 64 µm bins, miQC could be fitted in every section at every depth. Its F1 for 256 µm-diameter mitochondrial LQRs did not differ significantly from that of the MAD threshold on the same bins (*p* = 0.85), whereas for signal-loss LQRs it was significantly lower (*p* < 0.001; **Supplementary S3**; **Supplementary Fig. S6b**).

The region test with A&P on 16 µm bins recalled at least half of the signal-loss LQRs in more sections at 12 UMIs per bin (**Figure 2b**). It did so for the 256 µm-diameter LQRs in 25 of 33 probe-based sections, against 13 on 8 µm bins, and for the 64 µm-diameter LQRs in 25 against 16 (*p* < 0.001 and 0.0039; **Supplementary Table S1**). At 100 UMIs per bin, however, 16 µm bins recalled less than 8 µm bins: 92.2% against 99.7% of the 256 µm-diameter and 68.6% against 98.5% of the 64 µm-diameter LQRs, with lower recall in 21 and 23 of 28 probe-based sections (*p* = 0.0025 and *p* < 0.001).

With A&P on 64 µm bins, the MAD threshold and SpotSweeper lowered the agreement between the clusterings at two depths less than the threshold on 8 µm bins did (**Figure 4**). The ARI was higher than after the threshold on 8 µm bins in 23 and 24 of 28 probe-based sections (*p* < 0.001). As compared with no filter, the threshold with A&P lowered the ARI in 19 of 28 probe-based sections, by a median of 0.012 (*p* = 0.087). SpotSweeper with A&P lowered it in 16 of 28 (*p* = 0.57), and SpatialArtifacts with A&P on 16 µm bins in 16 of 26 after excluding two ties (*p* = 0.33). In 3′ polyA sections no arm changed the ARI significantly (*p* ≥ 0.45).

### Best bin size by method

For SpotSweeper, the bin size with the highest recall rose with LQR diameter (**Figure 2**; **Supplementary Table S2**). At 100 UMIs per bin, the best bin size for signal-loss LQRs was 8, 16 and 64 µm for the 32, 64 and 256 µm-diameter LQRs, in each case a quarter of the diameter. For each diameter, this bin size recalled more than any other in at least 25 of 28 probe-based sections (*p* < 0.001). For 512 µm-diameter LQRs, 128 µm bins recalled significantly more of both LQR types than 64 µm bins (*p* < 0.001; **Supplementary Table S3**).

The best bin size was larger at low sequencing depth and for mitochondrial LQRs (**Figure 2**; **Supplementary Table S1**). Section by section, the best bin size for the 32 µm-diameter LQRs was larger at 12 than at 100 UMIs per bin for both LQR types (*p* < 0.001), and larger for mitochondrial than for signal-loss LQRs of 32 and 64 µm in diameter (*p* < 0.001). Recall at 50 and 25 UMIs per bin is shown in **Supplementary Figs. S7 and S8**. For the 32 µm-diameter mitochondrial LQRs at 12 UMIs per bin, the best bin size was 32 µm in 27 of 33 probe-based sections, whereas 64 µm bins recalled significantly less (*p* < 0.001; **Figure 2b**).

For the MAD threshold, the bin size needed to keep the false-positive rate level grew as sequencing depth dropped (**Figure 3**). On bins that held about 100 molecules or more, the rate did not differ significantly from that on 8 µm bins at 100 UMIs per bin (*p* ≥ 0.18; **Supplementary S4**; **Supplementary Fig. S9**; **Supplementary Table S1**). The bin size with the highest F1 for 256 µm-diameter LQRs rose from 16 µm at 100 and 50 UMIs per bin to 32 µm at 25 and 12 (**Figure 5**). At 12 UMIs per bin, F1 on 32 µm bins was higher than on 8 µm bins in 31 of 33 probe-based sections for both LQR types (*p* < 0.001); at 100 UMIs per bin, by contrast, it was higher in only 8 and 10 of 28 (*p* = 0.036 and 0.18).

### Small LQRs and tissue edges

Large bins, however, recalled less of the smallest LQRs. On 64 µm bins, SpotSweeper recalled 0.9% of the 32 µm-diameter signal-loss LQRs at 100 UMIs per bin and 0.0% at 12, against 59.8% and 19.1% on 8 µm bins, with lower recall in every probe-based section (*p* < 0.001; **Figure 2**). The MAD threshold on 64 µm bins recalled 8.5%, 18.9% and 72.1% of the 32, 64 and 256 µm-diameter signal-loss LQRs at 100 UMIs per bin, against 100.0%, 99.3% and 99.5% on 8 µm bins, with lower recall in all 28 probe-based sections (*p* < 0.001). Its best bin size was 8 µm or, where larger, improved recall over 8 µm bins by at most 5.8 percentage points in probe-based sections (**Supplementary Table S2**).

We next compared a wider neighbourhood on 8 µm bins with A&P on bins whose neighbours cover the same area (**Table 1**; **Supplementary Fig. S10**; **Supplementary Table S4**). At 100 UMIs per bin, 192 and 768 neighbours recalled more of the 32 and 64 µm-diameter signal-loss LQRs than the best A&P bins, in 28 and 26 of 28 probe-based sections (*p* < 0.001). For the mitochondrial LQRs of these diameters, the two did not differ significantly (*p* = 0.70 and 0.57). For the 256 µm-diameter LQRs, 3072 neighbours recalled less of both types than 64 µm bins with A&P, in 22 and 23 of 28 (*p* = 0.0037 and *p* < 0.001). At 12 UMIs per bin, the wider neighbourhood recalled less than A&P for every LQR except the 32 µm-diameter signal-loss LQRs (more in 19 of 33, *p* = 0.49). At the tissue edge at 100 UMIs per bin, 192 and 768 neighbours recalled more of the 32 and 64 µm-diameter signal-loss LQRs than A&P (24 and 23 of 28, *p* < 0.001) but less of the mitochondrial LQRs (21 and 20 of 28, *p* = 0.013 and 0.036).

**Table 1.**
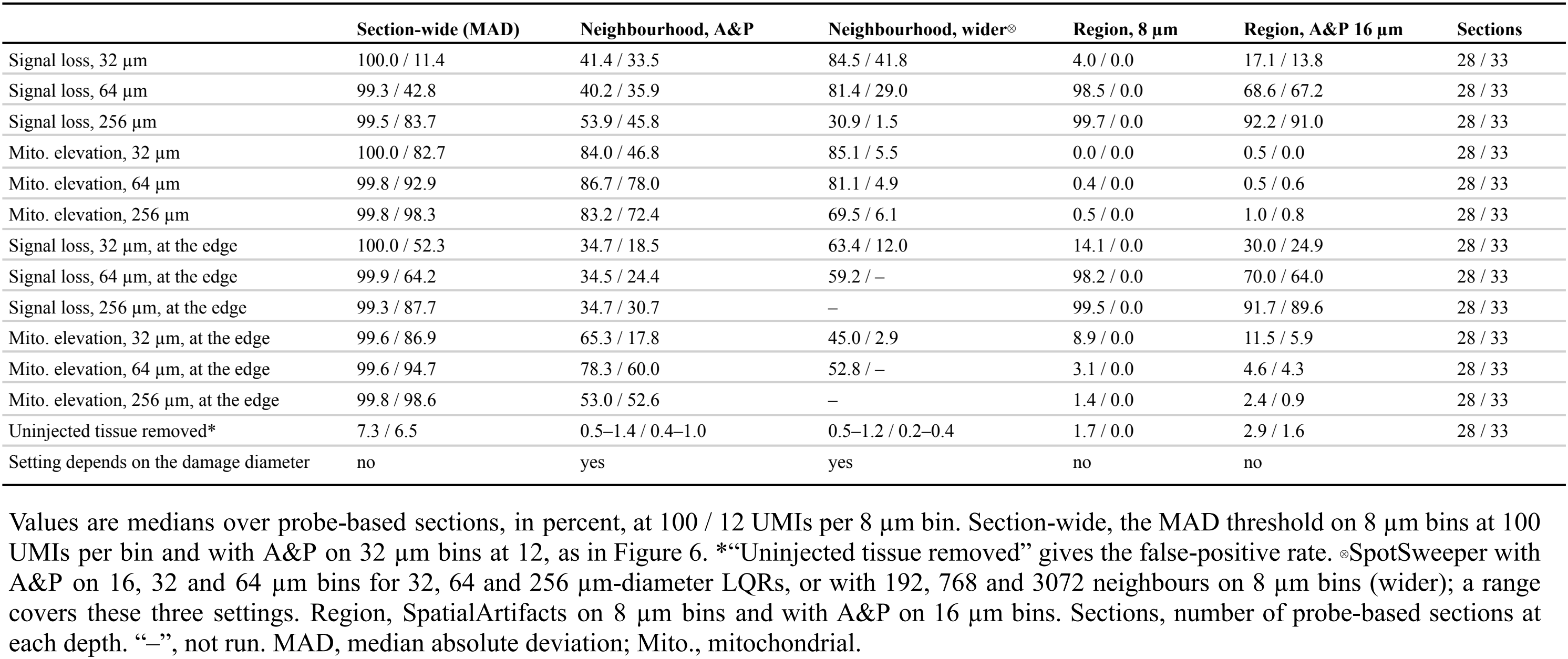
Recall and false-positive rate of each family of QC tests.

|  | **Section-wide (MAD)** | **Neighbourhood, A&P** | **Neighbourhood, wider**⊗ | **Region, 8 µm** | **Region, A&P 16 µm** | **Sections** |
|---|---|---|---|---|---|---|
| Signal loss, 32 µm | 100.0 / 11.4 | 41.4 / 33.5 | 84.5 / 41.8 | 4.0 / 0.0 | 17.1 / 13.8 | 28 / 33 |
| Signal loss, 64 µm | 99.3 / 42.8 | 40.2 / 35.9 | 81.4 / 29.0 | 98.5 / 0.0 | 68.6 / 67.2 | 28 / 33 |
| Signal loss, 256 µm | 99.5 / 83.7 | 53.9 / 45.8 | 30.9 / 1.5 | 99.7 / 0.0 | 92.2 / 91.0 | 28 / 33 |
| Mito. elevation, 32 µm | 100.0 / 82.7 | 84.0 / 46.8 | 85.1 / 5.5 | 0.0 / 0.0 | 0.5 / 0.0 | 28 / 33 |
| Mito. elevation, 64 µm | 99.8 / 92.9 | 86.7 / 78.0 | 81.1 / 4.9 | 0.4 / 0.0 | 0.5 / 0.6 | 28 / 33 |
| Mito. elevation, 256 µm | 99.8 / 98.3 | 83.2 / 72.4 | 69.5 / 6.1 | 0.5 / 0.0 | 1.0 / 0.8 | 28 / 33 |
| Signal loss, 32 µm, at the edge | 100.0 / 52.3 | 34.7 / 18.5 | 63.4 / 12.0 | 14.1 / 0.0 | 30.0 / 24.9 | 28 / 33 |
| Signal loss, 64 µm, at the edge | 99.9 / 64.2 | 34.5 / 24.4 | 59.2 / – | 98.2 / 0.0 | 70.0 / 64.0 | 28 / 33 |
| Signal loss, 256 µm, at the edge | 99.3 / 87.7 | 34.7 / 30.7 | – | 99.5 / 0.0 | 91.7 / 89.6 | 28 / 33 |
| Mito. elevation, 32 µm, at the edge | 99.6 / 86.9 | 65.3 / 17.8 | 45.0 / 2.9 | 8.9 / 0.0 | 11.5 / 5.9 | 28 / 33 |
| Mito. elevation, 64 µm, at the edge | 99.6 / 94.7 | 78.3 / 60.0 | 52.8 / – | 3.1 / 0.0 | 4.6 / 4.3 | 28 / 33 |
| Mito. elevation, 256 µm, at the edge | 99.8 / 98.6 | 53.0 / 52.6 | – | 1.4 / 0.0 | 2.4 / 0.9 | 28 / 33 |
| Uninjected tissue removed* | 7.3 / 6.5 | 0.5–1.4 / 0.4–1.0 | 0.5–1.2 / 0.2–0.4 | 1.7 / 0.0 | 2.9 / 1.6 | 28 / 33 |
| Setting depends on the damage diameter | no | yes | yes | no | no |  |

Values are medians over probe-based sections, in percent, at 100 / 12 UMIs per 8 µm bin. Section-wide, the MAD threshold on 8 µm bins at 100 UMIs per bin and with A&P on 32 µm bins at 12, as in Figure 6. \*“Uninjected tissue removed” gives the false-positive rate. ⊗SpotSweeper with A&P on 16, 32 and 64 µm bins for 32, 64 and 256 µm-diameter LQRs, or with 192, 768 and 3072 neighbours on 8 µm bins (wider); a range covers these three settings. Region, SpatialArtifacts on 8 µm bins and with A&P on 16 µm bins. Sections, number of probe-based sections at each depth. “–”, not run. MAD, median absolute deviation; Mito., mitochondrial.

Relative to the whole section, the MAD threshold and SpotSweeper removed more of the uninjected boundary band on 64 µm bins than on 8 µm bins, in at least 23 of 28 probe-based sections at 100 UMIs per bin and 28 of 33 at 12 (*p* < 0.001; **Supplementary S6**).

At the tissue edge, the neighbourhood test recalled less of the signal-loss LQRs, whereas the region test recalled more (**Table 1**; **Supplementary S5, S6**). Averaged over the two LQR types, SpotSweeper on 64 µm bins with A&P recalled less of the 256 µm-diameter LQRs at the edge than inside the tissue at 12 UMIs per bin, in 31 of 33 probe-based sections (*p* < 0.001). By contrast, SpatialArtifacts recalled more of the 256 and 64 µm-diameter signal-loss edge LQRs than SpotSweeper on 64 µm bins with A&P, on 8 µm bins at 100 UMIs per bin (24 of 28, *p* < 0.001) and on 16 µm bins with A&P at 12 (25 and 26 of 33, *p* ≤ 0.0046). It recalled at most 11.5% of any mitochondrial LQR. Inside the tissue as well, it recalled more of the signal-loss LQRs 64 µm in diameter or larger than SpotSweeper at its best setting, at both depths (*p* ≤ 0.019). On the uninjected boundary band, it removed less tissue than the MAD threshold on 8 µm bins at 100 UMIs per bin. The region step of SpatialArtifacts, applied to the verdict of the MAD threshold, lowered the threshold’s share significantly, but not to that of SpatialArtifacts (*p* < 0.001; **Supplementary S5**).

Removing the bins that either SpotSweeper or the region test flagged, as the procedure of **Figure 6** does, recalled more of the 64 and 256 µm-diameter LQRs than either test alone (**Supplementary Table S5**). This held for both LQR types and at both depths, in every probe-based section that differed (*p* < 0.001). Its false-positive rate, 2.8% to 3.2%, was higher than that of either test (*p* < 0.001), but remained lower than that of the MAD threshold on the bin size the procedure gives it, in at least 27 of 28 and in 31 of 33 sections (*p* < 0.001). For the 512 µm-diameter LQRs, the region test on 8 µm bins at 100 UMIs per bin and on 16 µm bins with A&P at 12 found 99.2% and 93.9% of the signal-loss LQRs, against 59.7% and 51.7% for SpotSweeper on 128 µm bins. It found more in 23 of 27 and 25 of 32 probe-based sections (*p* < 0.001 and *p* = 0.0021). Of the mitochondrial LQRs, however, it found only 0.2% and 0.3%. Removing the bins that either test flagged again recalled more of both LQR types than either test alone (*p* < 0.001), at a false-positive rate of 3.9% and 3.1% (**Supplementary Table S5**).

**Figure 6.**
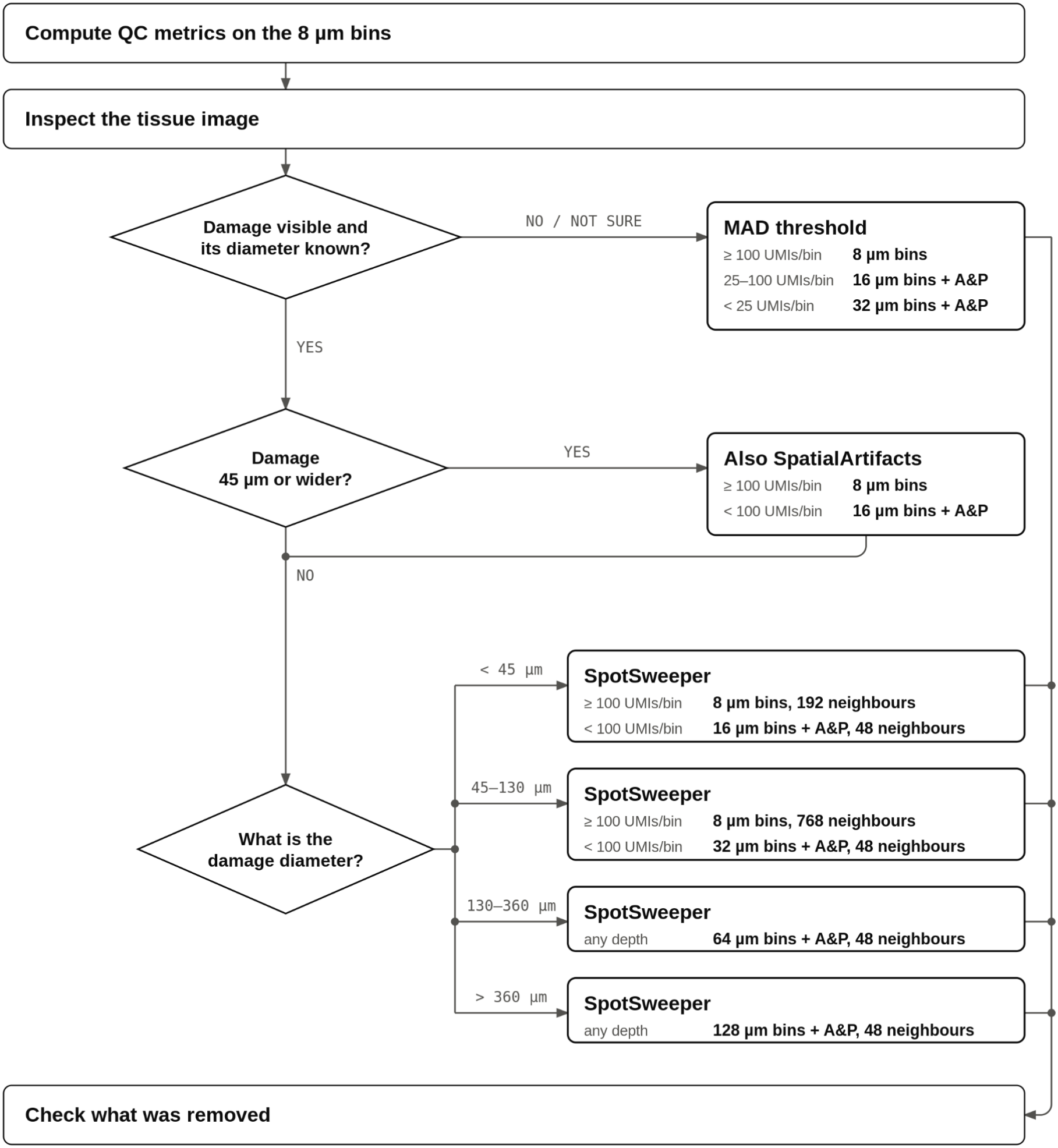
A QC procedure for sub-cellular spatial transcriptomics data. Each step is described in the Discussion, and the rationale behind each setting in Methods. A&P, aggregation and projection; MAD, median absolute deviation; UMI, unique molecular identifier.

### Clustering agreement under guideline settings

Under the settings later combined in the guideline (**Figure 6**), the clusterings of a section at the two sequencing depths agreed more than after the MAD threshold on 8 µm bins at both depths (**Supplementary Table S6**). Each of the five settings gave a higher ARI in probe-based sections (*p* ≤ 0.0037), and none differed significantly from the threshold with A&P on 64 µm bins at both depths (*p* ≥ 0.052). Against no filter, only the setting for damage 130 to 360 µm in diameter lowered the ARI significantly (*p* = 0.013). In 3′ polyA sections no comparison reached significance (*p* ≥ 0.13).

## Discussion

We found that QC of sub-cellular spatial transcriptomics data failed on native 8 µm bins in three ways. The A&P approach mitigated each of them, at the cost of missing the smallest damage and removing more intact tissue at the tissue edge. We tested three families of QC methods: section-wide tests (the MAD threshold, miQC and a fixed cutoff), a neighbourhood test (SpotSweeper) and a region test (SpatialArtifacts). The three families failed on the native bins for distinct reasons, all of which can be attributed to the bin being too small. Finally, we propose a QC guideline scaled to the sequencing depth and to the expected diameter and location of the damage.

### Native bins may simply be too small

We postulate that, on native 8 µm bins, all three families failed at low sequencing depth for a shared, intrinsic reason: each bin held too few molecules. The neighbourhood test faced a second problem: its neighbours covered less tissue than a large LQR. On 8 µm bins, the 48 nearest neighbours of SpotSweeper cover an area about 56 µm wide. A bin inside a wider LQR is therefore compared mainly with other LQR bins and does not stand out. Consistent with this, recall was significantly lower for 64 µm-diameter than for 32 µm-diameter LQRs (**Figure 2a**). This failure is understandable, as SpotSweeper was developed mainly on Visium v1 [10], where its default 36 neighbours cover an area about 600 µm wide, likely larger than most LQRs. On Visium HD, however, even 48 neighbours cover far less tissue.

At low depth, recall was significantly lower even for 32 µm-diameter LQRs, which fit inside the 56 µm area (**Figure 2b**). The two LQR types were likely missed for different reasons. SpotSweeper compares library sizes on a log scale. At low depth, most signal-loss LQR bins held no molecules, but their intact neighbours also held few, so the ratio between the two was often too small to flag (**Supplementary S4**). For mitochondrial LQRs, most bins held no mitochondrial molecule at all, so the MAD of the mitochondrial fraction in the neighbourhood was zero for most LQR bins (**Supplementary S4**). SpotSweeper removes no bin in that case, which might also explain why its false-positive rate did not rise as depth dropped (**Figure 3**).

A section-wide test, by contrast, compares each bin with a single cutoff for the whole section, and its false-positive rate rose as sequencing depth dropped (**Figure 3**). In probe-based sections, most of this rise can be attributed to the mitochondrial fraction (**Supplementary S4**). At the lowest depth, at least half of the 8 µm bins in most sections held no mitochondrial molecule, and the median and the MAD of the fraction were both zero. Unlike SpotSweeper, the MAD threshold then removed every bin that held even one mitochondrial molecule. The same reason may explain why miQC often could not be fitted on 8 µm bins at low depth: its mixture model is designed for a non-trivial number of compromised cells [9], and many bins then held no mitochondrial molecule (**Supplementary Fig. S6b**). Our fixed cutoff adapted from the Bioconductor spatial book [8] removed most of the tissue at every depth, because it is stated in absolute counts (**Supplementary Fig. S4**).

The region test recalled significantly less of the signal-loss LQRs as depth dropped (**Figure 2; Supplementary Table S1**), while its false-positive rate fell (**Figure 3**). This trend runs opposite to that of the section-wide test, a difference that may be attributed to how the two treat zeros. SpatialArtifacts 1.0.0 adds one molecule to each bin before taking the log, so an empty bin sits at zero and escapes removal whenever the cutoff falls below zero.

In aggregate, on native bins at low depth, a neighbourhood or region test leaves damage in the data, whereas a section-wide test removes intact tissue. Where a section cannot be sequenced deeper, the A&P approach offers a simple way to rescue QC. Summing the 2 µm grid into segmented cells, as Space Ranger 4.0 [17] and Bin2cell [18] allow, would also give QC a unit larger than the 8 µm bin. We did not benchmark this route, which relies on segmentation succeeding in damaged tissue and, at low depth, may still leave few molecules in each cell.

### How the A&P approach mitigates QC failures

For the neighbourhood test, A&P appears to have resolved both problems. On 64 µm bins, the 48 neighbours cover an area about 450 µm wide, larger than a 256 µm-diameter LQR, and SpotSweeper recalled significantly more of these LQRs than on 8 µm bins (**Figure 2a**). At low depth, a 16 µm bin holds four times the molecules of an 8 µm bin, and SpotSweeper with A&P on 16 µm bins recalled significantly more of the 32 µm-diameter LQRs of both types (**Figure 2b**). An empty signal-loss bin likely stands out more against intact neighbours that hold more molecules. Likewise, the MAD of the mitochondrial fraction is likely less often zero when fewer neighbours lack mitochondrial molecules (**Supplementary S4**).

For the section-wide test, A&P on 64 µm bins kept the false-positive rate level as depth dropped (**Figure 3**). At 12 UMIs per 8 µm bin, a 64 µm bin holds about 770 molecules. Almost every such bin held at least one mitochondrial molecule, almost none was empty, and the median and the MAD of the fraction were no longer zero (**Supplementary S4**). The A&P approach also enabled miQC to run on Visium HD: on 64 µm bins it was fitted in every section at every depth (**Supplementary Fig. S6b**). Its F1 for mitochondrial LQRs did not differ significantly from that of the MAD threshold, whereas it found significantly less of the signal-loss LQRs, as expected for a model built on the mitochondrial fraction.

For the region test, the scope of A&P was limited, as SpatialArtifacts accepts only 8 and 16 µm bins. Even so, at the lowest depth it found most of the signal-loss LQRs in significantly more sections with A&P than without (**Figure 2b; Supplementary Table S1**), likely because its cutoff stayed above zero in more sections (**Supplementary S5**). At high depth, by contrast, A&P lowered its recall significantly (**Figure 2a; Supplementary Table S1**), possibly because a 16 µm bin on the rim of an LQR also holds intact tissue and is not flagged. The region test is therefore best run on 8 µm bins at high depth and on 16 µm bins with A&P at low depth.

On these bins, the region test found significantly more of the signal-loss LQRs ≥64 µm in diameter than the neighbourhood test, at both depths, at the edge and inside the tissue (**Figure 2**; **Table 1**; **Supplementary S5**). However, it missed most of the mitochondrial LQRs, which the neighbourhood test detected. We therefore ran both tests and removed the bins that either flagged, as the guideline below does. This union recalled significantly more of both LQR types than either test alone, at both depths. Its false-positive rate was significantly higher than that of either test, but significantly lower than that of a section-wide test on the same bins (**Supplementary Table S5**). For a study that expects large damage of unknown type, running both tests therefore tips the balance in favour of recall, while the false-positive rate stays below that of a section-wide test.

### Effects of QC on downstream analysis

Recall and the false-positive rate show which bins a QC test removes, but not whether the removal alters downstream analysis. We therefore clustered each section at high and low sequencing depth under the same test and compared the two clusterings. The rationale is simple: the two depths hold the same tissue, yet their clusterings differ even without QC. We hypothesised that a QC test that lowers their agreement further removes different tissue at the two depths. This has practical implications when the samples of one study differ in sequencing depth. Depth alone already separates such samples downstream [19], and a test of this kind widens that separation by an amount that reflects QC rather than the treatment.

The neighbourhood test did not lower agreement significantly on either bin size (**Figure 4**), in line with its false-positive rate, which stayed low as depth dropped (**Figure 3**). SpatialArtifacts did not lower it significantly either, but this does not indicate that it found damage. At low depth it removed nothing in about half of the sections (**Supplementary S5**), and a test that removes nothing trivially keeps the same tissue as no filter. A study that runs SpatialArtifacts at low depth should check that it removed bins in every sample.

The MAD threshold on 8 µm bins lowered agreement significantly (**Figure 4**), as its depth-dependent false-positive rate would predict (**Figure 3**). With A&P on 64 µm bins, its false-positive rate no longer rose as depth dropped, and agreement no longer differed significantly from that without a filter (**Figure 4**). In light of the lower agreement on native bins, a study whose samples differ in sequencing depth should avoid running a section-wide test on these bins.

The guideline assigns different bin sizes to samples sequenced to different depths (**Figure 6**). Even so, clusterings at the two depths agreed significantly more under its settings than after the MAD threshold on native bins, and did not differ significantly from those with the MAD threshold on 64 µm bins at both depths (**Supplementary Table S6**). A study whose samples differ in sequencing depth can therefore apply the guideline to each sample at its own depth.

### The best A&P bin size for a neighbourhood test

For a neighbourhood test, the false-positive rate rose significantly with the A&P bin size but stayed low on every bin size (**Supplementary Table S1**). The A&P bin size is therefore chosen on the basis of recall. F1, which also accounts for precision, likewise favoured large bins for large LQRs (**Figure 5**).

The ideal A&P bin size must satisfy two conditions: (1) the neighbours must cover more tissue than the LQR, and (2) the bin cannot be larger than the LQR. The first condition was discussed above. The second is needed because a bin larger than the LQR also contains intact tissue, which dilutes the LQR and attenuates its signal. For example, a 32 µm-diameter LQR covers about a fifth of a 64 µm bin, and even when signal loss removes almost every UMI in the LQR, the bin keeps about four fifths of its library size. Indeed, at high depth, SpotSweeper recalled significantly more of the signal-loss LQRs on bins a quarter of the LQR diameter wide than on any other bin size. These were 8, 16 and 64 µm bins for 32, 64 and 256 µm-diameter LQRs (**Figure 2a; Supplementary Table S2**), and 128 µm bins for 512 µm-diameter LQRs (**Supplementary Table S3**). This quarter rule might pertain only to SpotSweeper with 48 neighbours, the number its authors give for square grids (Methods).

The best A&P bin size grew in two cases. At low depth it was significantly larger than at high depth (**Figure 2**), because a larger bin pools more molecules. For mitochondrial LQRs it was significantly larger than for signal-loss LQRs of the same diameter (**Figure 2; Supplementary Table S1**). This likely reflects the small number of mitochondrial molecules per bin: even at high depth, a bin holds few, so the mitochondrial fraction varies more by chance than library size does. The two effects might compound: for 32 µm-diameter mitochondrial LQRs at low depth, the best bin size was 32 µm, the LQR diameter itself (**Figure 2b; Supplementary Table S1**). This is the upper limit set by the second condition, “the bin cannot be larger than the LQR”.

### Can a wider neighbourhood replace A&P?

The A&P approach helps a neighbourhood test in two ways: a larger area and more molecules per bin. To disentangle these effects, we ran SpotSweeper on 8 µm bins with a wider neighbourhood; 3072 neighbours on 8 µm bins cover the same area, about 450 µm wide, as 48 neighbours on 64 µm bins. Against 48 neighbours on 8 µm bins, the wider neighbourhood shows the effect of area alone; against A&P, it shows what pooling adds (**Figure 7**).

**Figure 7.**
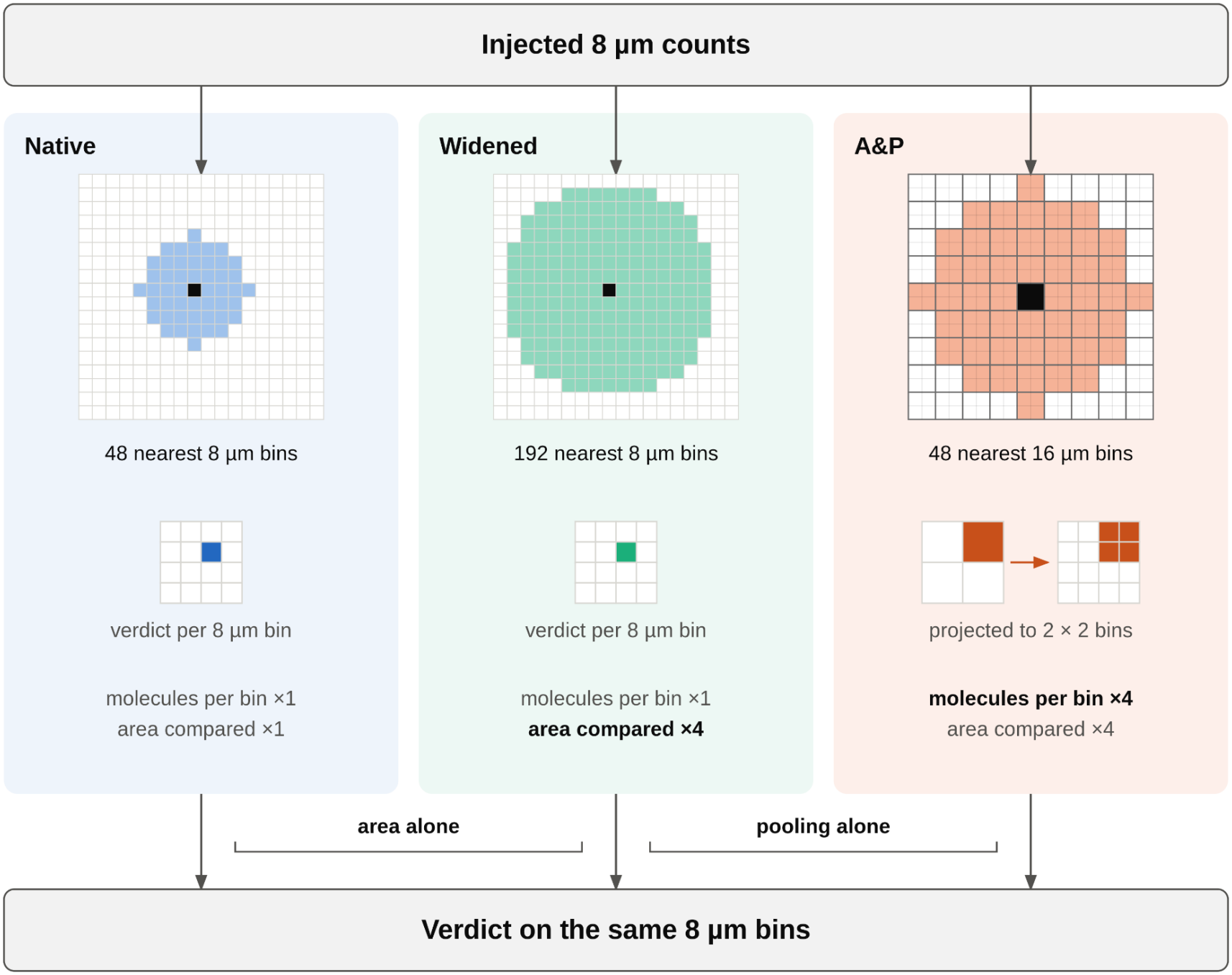
What each arm compares a bin with, and the two effects of A&P. The black bin is the bin being tested, and coloured bins are the neighbours it is compared with; A&P is shown for 16 µm bins. Native, 48 neighbours on 8 µm bins. Widened, 192 neighbours on 8 µm bins, which cover the same area as in A&P. A&P, 48 neighbours on bins summed from 2 × 2 native bins, with the verdict projected back to the four bins inside. Under each arm are the two quantities that A&P changes, molecules per bin and area compared, relative to the native arm; bold marks a change from the arm to the left. Brackets mark the two comparisons: native against widened isolates the effect of area, and widened against A&P that of pooling.

The two effects mattered at different depths. At high depth, area alone sufficed for small LQRs. The wider neighbourhood recalled significantly more of the small signal-loss LQRs than A&P, possibly because native bins do not dilute a small LQR with intact tissue. For small mitochondrial LQRs the two did not differ significantly (**Supplementary Table S4**). Here, pooling may steady the mitochondrial fraction enough to counterbalance the dilution. For large LQRs, by contrast, area alone repaired only part of the failure, and A&P remained necessary. At the tissue edge, the wider neighbourhood again recalled significantly more of the small signal-loss LQRs than A&P, but significantly less of the small mitochondrial LQRs (**Table 1**).

At low depth, pooling mattered more. The wider neighbourhood recalled significantly less than A&P with a neighbourhood of the same area for all but the 32 µm-diameter signal-loss LQRs (**Supplementary Table S4**), as widening the neighbourhood adds no molecules to the bin being judged. A wider neighbourhood is therefore a viable alternative to A&P only where sequencing depth is high and the damage is small (**Table 1**).

### The best A&P bin size for a section-wide test

For a section-wide test, the false-positive rate determines the A&P bin size, because its recall did not favour larger bins (**Supplementary Table S2**). The test compares each bin with one cutoff for the whole section, so it gains nothing from a wider neighbourhood, whereas a larger bin dilutes a small LQR with intact tissue.

Its false-positive rate on 8 µm bins rose as sequencing depth dropped, so the best A&P bin size should grow as depth drops (**Figure 3**), as F1 also indicated (**Figure 5**). A 16 µm bin at 12 UMIs per bin and an 8 µm bin at 50 hold about 50 molecules each, and, consistent with this, their false-positive rates did not differ significantly (**Supplementary Table S1**). More generally, the false-positive rate stayed level as long as every bin held about ≥100 molecules (**Supplementary Fig. S9; Supplementary Table S1**). We term this the 100-molecule rule: a section-wide test should run on the smallest A&P bin that holds about ≥100 molecules.

### The tissue edge needs its own check

Edge effects are common, and tissue lifting and folding have been proposed as possible causes [12]. We therefore also injected LQRs at the tissue edge. Even with A&P, both the section-wide and the neighbourhood tests performed worse at the edge than inside the tissue (**Supplementary S6**).

A section-wide test removed significantly more intact tissue along the edge than in the whole section, and A&P raised this excess significantly (**Supplementary S6**). A bin that straddles the edge is partly background, so its counts likely fall below the cutoff for the whole section; a larger bin includes even more background. A neighbourhood test, in turn, recalled significantly less of the LQRs at the edge than inside the tissue. SpotSweeper draws its neighbours from the tissue only. A&P widened the neighbourhood and raised recall at the edge too. However, the neighbourhood remains one-sided, and more of its neighbours straddle the edge and hold fewer molecules, so an LQR bin likely stands out less against them.

SpatialArtifacts, by contrast, performed better on both counts. This region test recalled significantly more of the signal-loss edge LQRs than the neighbourhood test, and removed significantly less of the intact edge than the section-wide test (**Supplementary S5**). Two features of its algorithm might explain this. First, it judges every bin against one cutoff for the whole section, wherever the bin lies. Second, away from the border of the capture area, it removes low-count bins only where they form a contiguous region of at least 1,280 µm², as an LQR does. To delineate the contribution of each feature, we ran only the region step of SpatialArtifacts on the bins that the MAD threshold flagged. This removed less of the intact edge than the MAD threshold alone, but still more than SpatialArtifacts, suggesting that its cutoff contributes more than its region step (**Supplementary S5**).

At low sequencing depth, SpatialArtifacts still needed A&P on 16 µm bins, because on native bins its cutoff fell below zero in about half of the sections. As we ran SpatialArtifacts on library size with a minimum region size of 1,280 µm², the detection of mitochondrial damage, and of damage about ≤45 µm in diameter at the edge, depends on the neighbourhood test. At the edge, a QC test may thus both retain damage and remove intact tissue, so the bins removed there warrant a marker-gene check (**Supplementary S1**), as described in the guideline below.

### A QC guideline for sub-cellular spatial transcriptomics data

The three families have complementary strengths, which a guideline can combine into a single framework (**Table 1**; **Figure 6**). Two quantities determine the settings: (1) the mean UMIs per bin, which gives the sequencing depth, and (2) the expected diameter of any damage. The location of the damage, however, determines what to check after QC (step 5). We have built a command-line advisor that applies these rules to the output of Space Ranger and reports the settings (see Availability of data and materials).

1. **Compute the QC metrics on the 8 µm bins and note two baselines:** the mean UMIs per bin and the mean mitochondrial fraction. Exclude the truncated last row and column of the array from outlier detection.
2. **Inspect the tissue image.** Estimate the diameter of any damage and note whether it lies at the tissue edge.
3. **If the damage diameter is known, run a neighbourhood test scaled to it.** Figure 6 gives the bin size or the number of neighbours for each diameter and depth. For damage about ≤130 µm in diameter at 100 UMIs per bin or more, widen the neighbourhood on 8 µm bins instead of using A&P. For damage about ≥45 µm in diameter, also run a region test and remove the bins that either test flags.
4. **Otherwise, run a section-wide test on the smallest bin that holds ∼100 molecules.** Figure 6 gives the bin size for each depth. Where the false-positive rate must stay level in every sample, use 64 µm bins.
5. **Check what was removed, and report it.** Removed bins should lie on the damage, not on one cell type or along the tissue edge. Compare their marker genes with those of matched kept bins. At low depth, check that the region test removed bins in every sample. Report the two baselines, the test, the bin size, the number of neighbours and the share of tissue removed.
6. **Avoid four settings.** A fixed cutoff of 100 UMIs on 8 µm bins removes most of the tissue at every depth. A fixed mitochondrial cutoff near the section’s baseline removes healthy mitochondria-rich tissue [20] (**Supplementary S7; Supplementary Fig. S11**). miQC often cannot be fitted on 8 µm bins at low depth. SpotSweeper’s default of 36 neighbours was derived for a hexagonal grid [10], and on 8 µm bins it recalled significantly less than 48 neighbours (**Supplementary S8; Supplementary Table S7**).

Because these failures follow from bins being smaller than a cell, they may extend to other sub-cellular platforms such as Stereo-seq [4] and HDST [5], which remains to be tested. The bin sizes and depth cuts in Figure 6 were measured on Visium HD and would need to be re-established on other platforms. Two rules, however, may carry over, as they are stated in molecules and tissue dimensions rather than in bins: the 100-molecule rule for a section-wide test and the quarter rule for a neighbourhood test.

### Limitations

We acknowledge that our injected LQRs simplify real damage. They are circular and uniform, and they sit on tissue that already carries unlabelled damage. Recall is therefore exact for the injected LQRs, whereas the false-positive rate is an upper bound. The marker check corroborated this: in probe-based sections on native bins, the bins removed by the MAD threshold and by SpotSweeper carried significantly less marker RNA than matched kept bins (**Supplementary S2**). Signal loss kept 1% of the counts, whereas real damage may lose only part of its signal; tissue folds, which raise counts, irregular shapes and lateral diffusion were not simulated. We did not validate the guideline on annotated real artefacts. The settings in Figure 6 are therefore starting points, and step 5 of the procedure, checking what was removed, remains necessary.

The benchmark did not cover every condition the guideline addresses. Edge LQRs reached at most 256 µm in diameter, and 512 µm-diameter LQRs were placed inside the tissue only. For 256 and 512 µm-diameter LQRs, the largest bin size tested was a quarter of the diameter, and a larger bin might recall more of them. Although many probe-based sections in this study natively held more than ∼300 UMIs per bin (**Supplementary Table S8**), the highest sequencing depth tested was 100 UMIs per bin, and 200 for the false-positive rate of the MAD threshold (**Supplementary Fig. S9**). The mechanisms proposed here, as well as the 100-molecule and quarter rules, were inferred from the benchmark rather than tested directly, and detailed follow-up studies are needed to confirm them.

The benchmark was also run on bins only. Space Ranger 4.0 and later can segment Visium HD data into cells [17], yet segmentation is not designed to detect damaged tissue, and segmented data may therefore still need QC. Whether our findings apply to cells is not known. Cells are generally smaller than the 64 and 256 µm-diameter LQRs we injected, so a neighbourhood test on cells might face the same limitation we observed on 8 µm bins. Cells may hold more molecules than an 8 µm bin, but whether the 100-molecule rule holds at the cell level was not tested. QC verdicts from coarse bins could in principle be projected to cells, as in A&P, which remains to be evaluated. A dedicated benchmark on segmented data is therefore warranted.

The composition of the panel also limits conclusions about chemistry. Every 3′ polyA section is fresh frozen, and a difference between the chemistries therefore cannot be attributed to chemistry alone. Where one tissue type appears under more than one preparation, the best bin size for the neighbourhood test was the same in most pairs. By contrast, the extent of the rise in the false-positive rate of the section-wide test as sequencing depth dropped differed within a tissue type (**Supplementary S9**; **Supplementary Table S9**).

Finally, the downstream analysis measured only one kind of effect. Clustering agreement across depths shows whether a QC test removes different tissue at the two depths, but not whether removing damage improves the analysis, for example by preventing clusters formed by damaged tissue alone.

## Conclusions

In a benchmark with synthetic damage of known position, diameter and type, QC of sub-cellular spatial transcriptomics failed on native bins in three ways, and the A&P approach mitigated each of them, at the cost of missing the smallest damage and removing more intact tissue at the tissue edge. Where sequencing depth was high, a section-wide test and a region test worked on native bins without A&P. No single approach therefore suited every simulated condition: the best test and bin size followed the sequencing depth and the diameter and location of the damage. Because the injected damage was circular and uniform, and limited to signal loss and mitochondrial elevation, the settings of the guideline are starting points to be checked against what is removed in each study, rather than validated thresholds for real damage. Because these failures follow from bins being smaller than a cell, they may extend to other sub-cellular platforms, which remains to be tested. To support its use, a command-line advisor applies the guideline to recommend QC settings and reports the recall and false-positive rates measured in the benchmark (see Availability of data and materials).

## Methods

### Sections

The panel comprises 40 public Visium HD sections: 33 probe-based and seven 3′ polyA, 28 human and 12 mouse (**Supplementary Table S8**). Each section is crossed with sequencing depth, LQR and QC method, and scored against the injected LQRs (**Figure 1**). Thirty-five sections were released by 10x Genomics, four of them from Oliveira et al. [3], and five by Cervilla et al. [21]. Their selection and sources are listed in **Supplementary S10** and **Supplementary Table S10**.

### Sequencing depth control

Native sequencing depth ranges from 52 to 1,885 UMIs per 8 µm bin. Each section is subsampled to a mean of 100, 50, 25 and 12 UMIs per 8 µm bin by binomial sampling of each count. Because counts can be removed but not added, the five probe-based sections natively below 100 UMIs per bin contribute only three depths. A run is one section at one depth. Throughout, “high depth” refers to 100 UMIs per 8 µm bin and “low depth” to 12. For the MAD threshold alone, every section is also thinned, without injected LQRs, to 13 further depths from 3 to 200 UMIs per bin (**Supplementary Fig. S9**).

### Synthetic LQRs

We define an LQR as a contiguous area of bins whose measurements reflect damage rather than biology. We inject synthetic LQRs of known position, diameter and type (**Figure 8**). Hereafter, the term LQR refers to a synthetic LQR.

**Figure 8.**
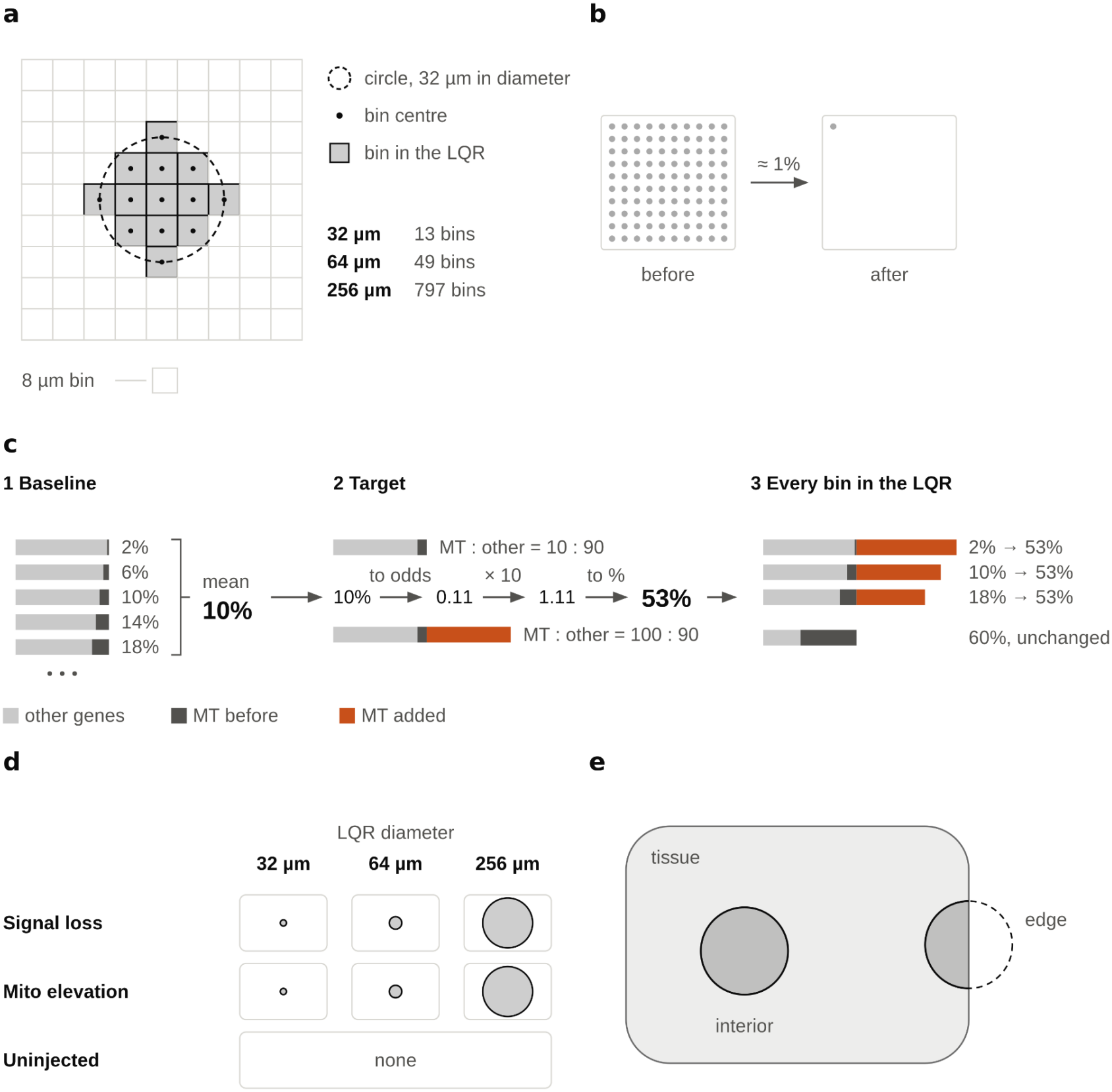
How synthetic LQRs are built. **a**, An LQR is the set of 8 µm bins (grey) whose centres (dots) fall inside a circle (dashed); the number of bins in an LQR of each diameter is listed on the right. **b**, Signal loss: each dot is a count, and about 1% are kept. **c**, Mitochondrial elevation: each bar is one bin, and numbers 1 to 3 are the steps from the section’s baseline to the target fraction. Light grey, other genes; dark grey, mitochondrial (MT) counts before injection; orange, MT counts added. A bin already above the target is left unchanged. **d**, The seven core conditions: two LQR types at three diameters, and the uninjected condition. **e**, LQRs lie inside the tissue or at its edge, where only the part on tissue (grey) is scored.

Every run carries seven core conditions: no LQR, and each of two LQR types at diameters of 32, 64 and 256 µm, with 25 circular LQRs placed at random over in-tissue bins in each condition. Diameters of 32 and 64 µm represent focal damage, and 256 µm for damage on the scale of the oxygen diffusion distance [22].

- **Signal loss**, representing detached tissue [12]: each count inside the LQR is kept with probability 0.01.
- **Mitochondrial elevation**, representing compromised cells [23]: mitochondrial counts are added to each bin in the LQR until its mitochondrial fraction reaches a target. The target is the fraction whose odds are ten times the section’s baseline odds, with a minimum of 25%.

Injection is performed once, on the 8 µm matrix. Larger bins are summed from the injected 8 µm bins, so every QC setting sees the same LQRs.

Two further sets of conditions were added. Edge LQRs repeat the six LQR conditions with each circle centred within one radius of the tissue boundary. The boundary band comprises the in-tissue 8 µm bins within 128 µm of that boundary. In addition, eight 512 µm-diameter LQRs per condition are injected inside the tissue at 100 and 12 UMIs per bin on the 38 sections large enough to hold them; these are also tested on 128 µm bins.

### Arms

An arm is one QC method run at one bin size (**Figure 7**). On bins larger than 8 µm, the method runs on the summed bins and each verdict is projected back to the 8 µm bins it contains (A&P). Every arm therefore returns a verdict on the same 8 µm bins. Bins in the truncated last row and column of the array are excluded from outlier detection. **Supplementary Table S11** lists every arm and its settings.

- **Section-wide tests**: the MAD threshold (scuttle [2]) at 3 MADs on library size, genes detected and mitochondrial fraction, on 8 to 64 µm bins; miQC [9] on 8 and 64 µm bins; and a fixed cutoff adapted from the Bioconductor spatial book [8]. For this cutoff, bins with at most 100 UMIs are removed at 8 µm, and the cutoff is scaled by bin area at 64 µm.
- **Neighbourhood test**: SpotSweeper [10] on the same metrics and bin sizes, with the 48 neighbours its authors recommend for a square grid [10,14]. The 48 neighbours cover an area about seven bins wide. A bin a quarter of the LQR diameter wide is therefore the smallest bin size whose neighbours cover more tissue than the LQR. Widened arms keep the 8 µm bins but increase the number of neighbours to 192, 768 and 3072, which cover the same area as 48 neighbours on 16, 32 and 64 µm bins, respectively.
- **Region test**: SpatialArtifacts [11] on library size, on 8 and 16 µm bins, the only two sizes version 1.0.0 accepts. Within 80 µm of the border of the capture area, it flags any low-count bin; elsewhere, it flags only regions of such bins of at least 1,280 µm². To separate the contribution of its cutoff from that of this region step, the region step is also applied to the verdict of the MAD threshold on the same bins (**Supplementary S5**).
- **Reference**: no filter, as in the Seurat vignette [6,7].

### Scoring

All arms are scored on in-tissue 8 µm bins against the injected LQRs. Recall is the share of LQR bins an arm removes. The false-positive rate is the share of in-tissue bins an arm removes on the uninjected condition. It is not measured on the injected conditions and is an upper bound, as some removed bins may be genuine damage already present in the data. F1 is the harmonic mean of recall and precision. Because precision depends on the share of the section that the LQRs cover, F1 is reported for 256 µm-diameter LQRs only.

### Marker check

Bins that an arm removes outside the LQRs may be genuine damage. The marker check, adapted from SpatialArtifacts [11], compares the share of counts from the 20 most abundant non-mitochondrial genes between removed and kept bins on the uninjected condition (**Supplementary Fig. S12**). The full method is described in **Supplementary S1** and **Supplementary Fig. S13.**

### Downstream consistency

For each section with runs at 100 and 12 UMIs per bin, the same arm is applied at each depth on the uninjected condition (**Figure 9**). The surviving 8 µm bins are summed into 32 µm squares, because 8 µm bins do not cluster stably at 12 UMIs per bin. Each depth is clustered separately with scanpy [24] and Leiden [25] at fixed settings and a fixed seed, given in the code. The two clusterings are compared with the ARI [16]. Two controls calibrate the ARI: no filter, which gives the agreement attributable to depth alone, and a second seed on the same bins, which gives the intrinsic noise of the clustering. The settings of the QC procedure (**Figure 6**) are compared in the same way, with each depth filtered at the setting that the procedure assigns to it. This yields five pairs: one for the section-wide test and one for each of the four damage-diameter classes of the neighbourhood test, combined with the region test where the procedure adds it.

**Figure 9.**
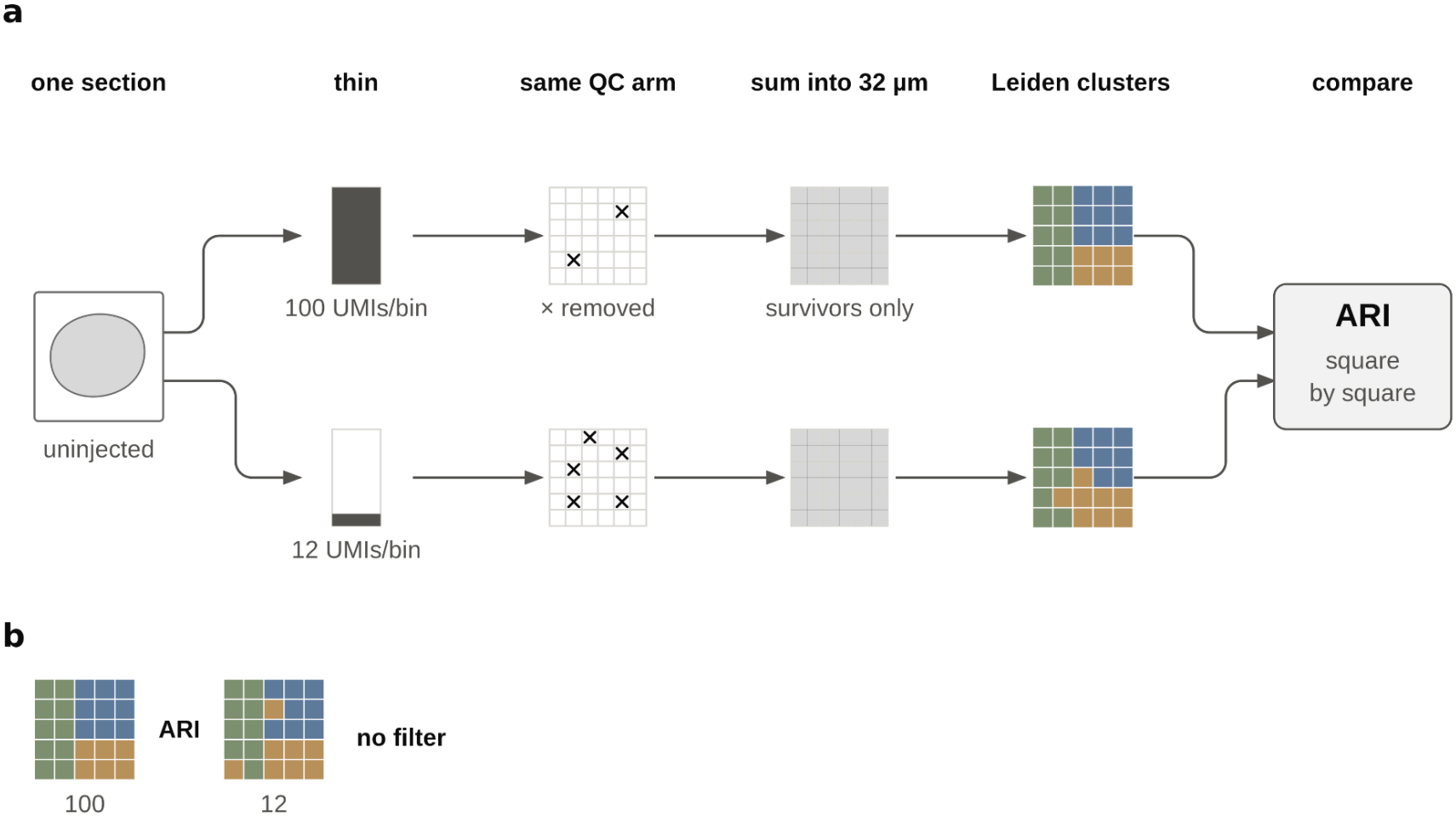
The clustering-agreement design. **a**, One uninjected section is thinned to two sequencing depths, and the same QC arm is applied at each (×, removed bin). The kept bins are summed into 32 µm squares and clustered with Leiden. The two clusterings are compared square by square with the ARI. **b**, The no-filter control: the clusterings at 100 and 12 UMIs per bin are compared without QC, giving the agreement from depth alone.

### Settings of the QC procedure

Every setting in **Figure 6** is derived from the scored benchmark by fixed rules. For the neighbourhood test, the setting for each LQR diameter and depth is the bin size with the highest median recall over probe-based sections, averaged over the two LQR types. A wider neighbourhood on 8 µm bins replaces this bin size where it recalled more than 1 percentage point more. The diameter classes are cut at the geometric midpoints between the LQR diameters tested. The region test is added for every class above the smallest, because its regions must cover more area than a 32 µm-diameter LQR. For the section-wide test, the bin size at each depth is the smallest whose median false-positive rate stays within 1.25 times its rate at 100 UMIs per bin in both chemistries. The recall achieved by each setting is given in **Supplementary Table S5**, and the exact rules are in the code.

### Inference and implementation

The section is the unit of inference. Every test runs within one chemistry, because the probe panel determines which genes can be counted, including mitochondrial genes. Unless another test is named, *P* values are from the exact two-sided sign test on paired sections, and values below 0.001 are reported as *p* < 0.001. A comparison that does not reach significance is reported by its effect size, not as the absence of an effect.

All arms and analyses run in one container, with R 4.6.1 [26], Bioconductor 3.23 [27], scuttle 1.22.0, SpotSweeper 1.8.0, SpatialArtifacts 1.0.0, miQC 1.20.0, Python 3.12.3 and scanpy 1.11.5. The code can regenerate every figure, table and number (see Availability of data and materials).

## Declarations

### Ethics approval and consent to participate

This study analyses only data that had already been released to the public. The human sections were generated and released by 10x Genomics, by Oliveira et al. [3] and by Cervilla et al. [21]. Ethics approval and consent to participate were therefore not required.

### Consent for publication

Not applicable.

### Availability of data and materials

#### Source

Every section in the panel is publicly available; **Supplementary Table S8** gives the dataset name of each. The download URL and licence of every section are listed in **Supplementary Table S10** and in the file sources.tsv of the Zenodo deposit described below.

#### Data in this study

The following data are deposited in Zenodo (https://doi.org/10.5281/zenodo.24153095):

- the injection parameters and random seed of every condition
- the ground truth of every condition
- the verdict of every arm on every condition it was run on, given as the list of bins it discards (the deposit’s README lists the arms run on only part of the conditions)
- the scored tables of these verdicts, along with their marker checks

### Code

The benchmark code, including the implementation of A&P, covers depth control, LQR injection, the arms, scoring, the statistical tests and the figures. It is available at https://github.com/jorbioinfo/visiumhd-qc-benchmark under the MIT licence. The version used here, v1.2.0, is archived in Zenodo at https://doi.org/10.5281/zenodo.24190007.

### QC advisor

The command-line Visium HD QC Advisor reads the filtered 8 µm count matrix and barcodes from Space Ranger and computes the mean UMIs per bin. Users estimate the diameter of visible damage from the tissue image and indicate whether it lies at the edge. The advisor recommends the tests, bin sizes and, for SpotSweeper, the number of neighbours, following **Figure 6**. It then writes a standalone HTML report giving the rationale for each choice and the benchmark medians for the relevant tested conditions. Its code and instructions are available in the benchmark repository.

### Authors’ contributions

C-TL conceived the study, designed and carried out the benchmark and the analyses, and wrote the manuscript. C-SH reviewed the results and revised the manuscript. All authors read and approved the final manuscript.

### Use of artificial intelligence tools

Claude (Anthropic) assisted the authors in debugging the code and editing the language of the manuscript. No figure was produced by an image-generating model. The authors directed the study and its analyses, reviewed the code, results and text, and take full responsibility for the content of the manuscript.

## Acknowledgements

We thank 10x Genomics and the authors of [3] and [21] for releasing their data, and Taiwan Genomic Industry Alliance Inc. for its support.

