## Supplementary Figures S1-S13 for "How should sub-cellular spatial transcriptomics be quality controlled? A guideline from a benchmark with injected damage"

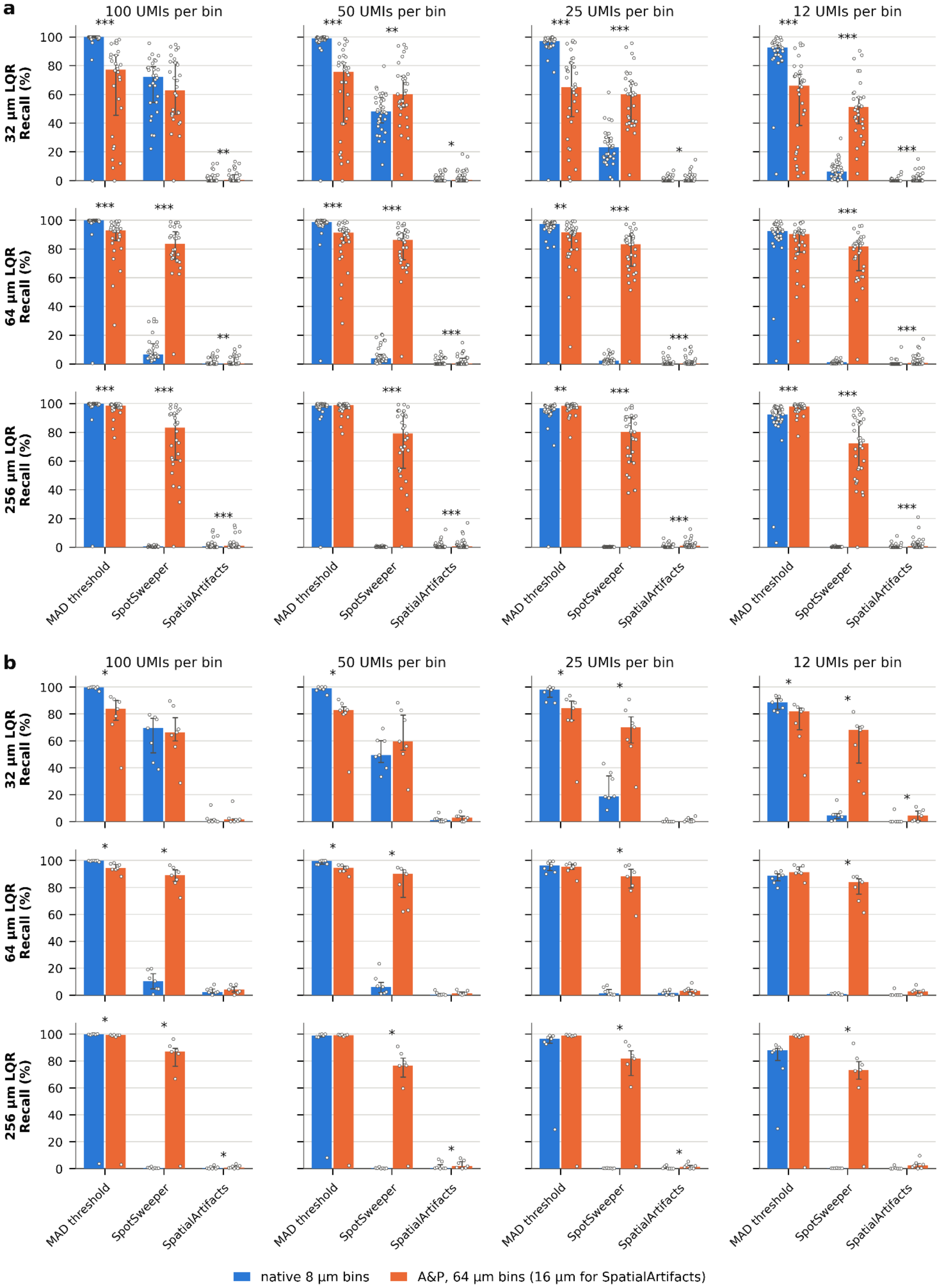

**Supplementary Fig. S1. Recall for mitochondrial elevation at every LQR diameter and sequencing depth.** Probe-based (**a**) and 3′ polyA sections (**b**). Rows are LQR diameters and columns sequencing depths. Blue, native 8 µm bins; orange, A&P on 64 µm bins (16 µm for SpatialArtifacts). Bars show medians over sections, whiskers interquartile ranges and dots individual sections. Stars mark a significant difference between A&P and native bins of the same method (exact two-sided sign test, Holm-corrected over the three methods within each subplot). * $p < 0.05$, ** $p < 0.01$, *** $p < 0.001$. Probe-based sections, $n = 28$ at 100 UMIs per bin and 33 at the other depths; 3′ polyA sections, $n = 7$.

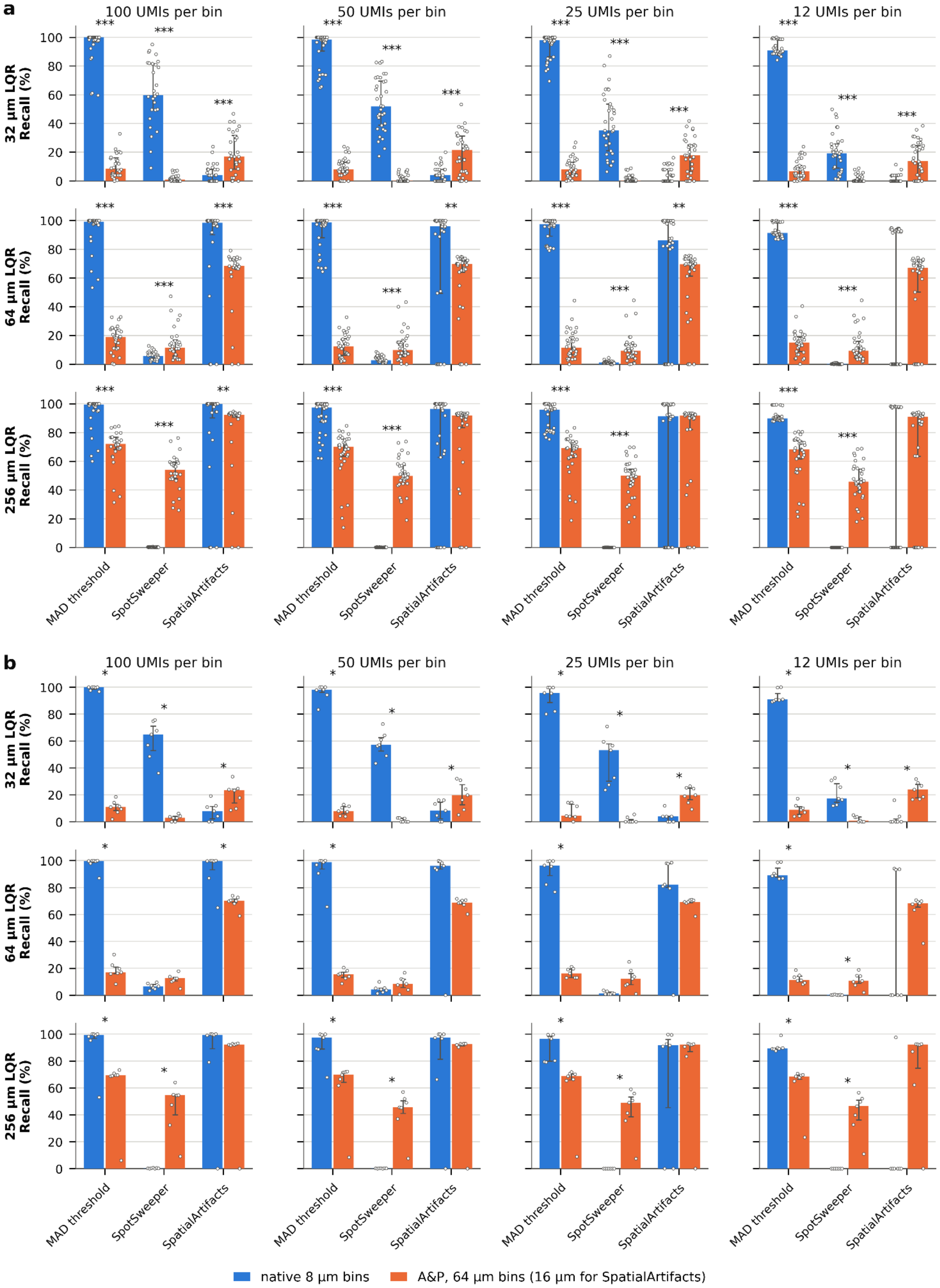


**Supplementary Fig. S2. Recall for signal loss at every LQR diameter and sequencing depth.** Laid out as in **Supplementary Fig. S1**.

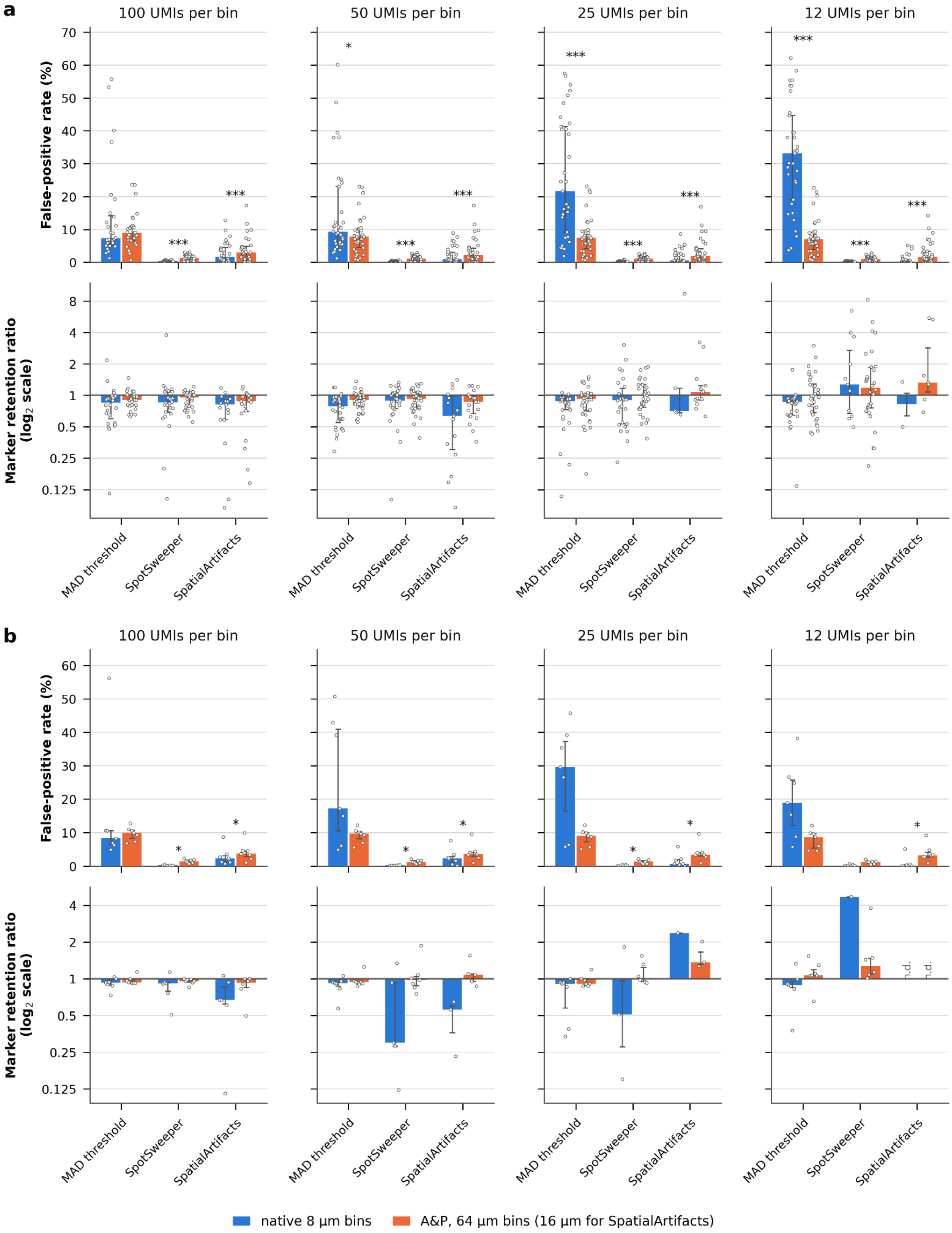


**Supplementary Fig. S3. False-positive rate and marker retention ratio by sequencing depth.** Probe-based (**a**) and 3′ polyA sections (**b**). Top row, false-positive rate. Bottom row, marker retention ratio of the removed bins on a $log_2$ scale. The line at 1 marks the ratio expected if removed bins were indistinguishable from kept bins. Colours, bars, whiskers, dots and stars are as in **Supplementary Fig. S1**; stars are drawn in the top row only. n.d., too few removed bins to match. Probe-based sections, $n = 28$ at 100 UMIs per bin and 33 at the other depths; 3′ polyA sections, $n = 7$.

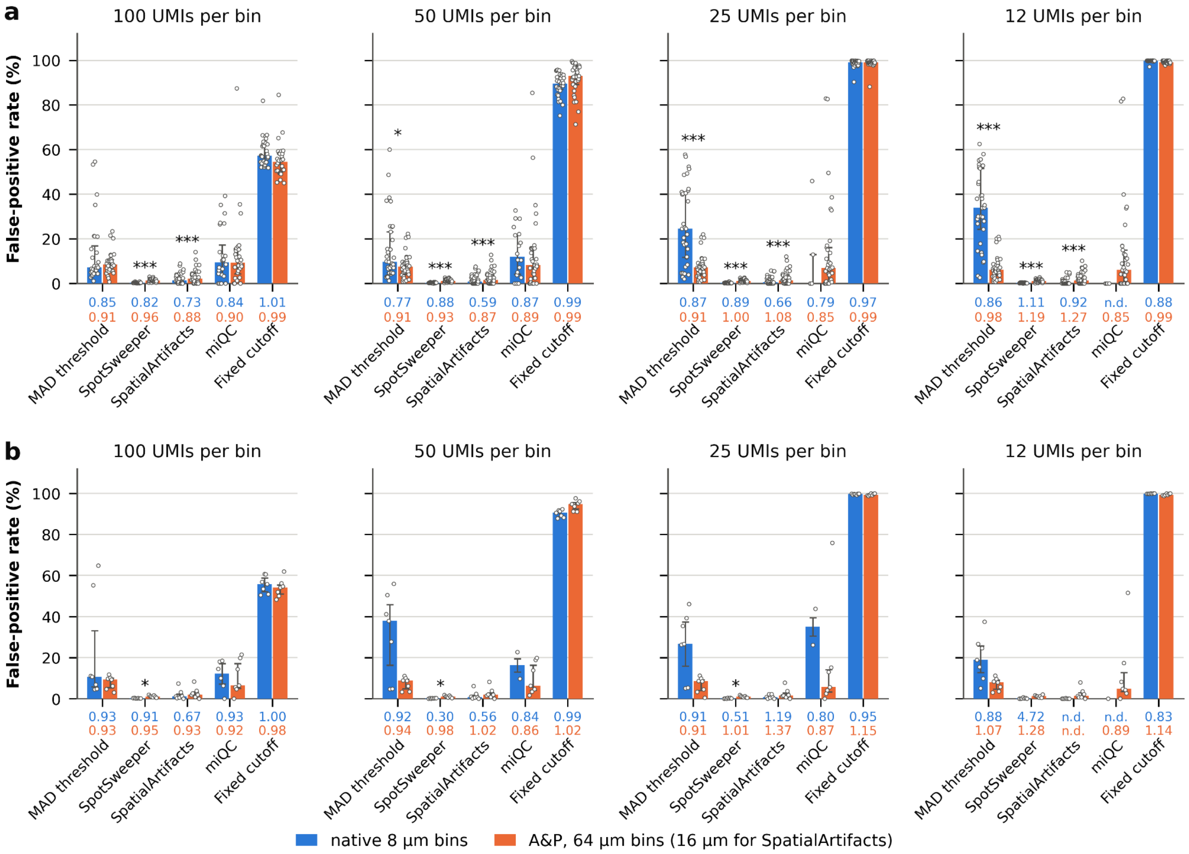



**Supplementary Fig. S4. False-positive rate of every method at every sequencing depth.** Probe-based (**a**) and 3′ polyA sections (**b**). The layout follows **Supplementary Fig. S1** but has one row per chemistry, because the false-positive rate is measured on the uninjected condition and does not depend on the LQR. miQC and the fixed cutoff are added and drawn without tests. The two numbers under each method are the median marker retention ratios of the bins it removed, printed in the colour of the corresponding bar. n.d., not determined. miQC on native bins is drawn only for the sections in which it could be fitted. In probe-based sections, these were 24 of 28 at 100 UMIs per bin, 18 to 20 of 33 at 50, 3 to 5 at 25 and 3 or 4 at 12. In 3′ polyA sections they were 6 or 7 of 7 at 100, 2 at 50 and at 25, and at most 1 at 12.

**a**

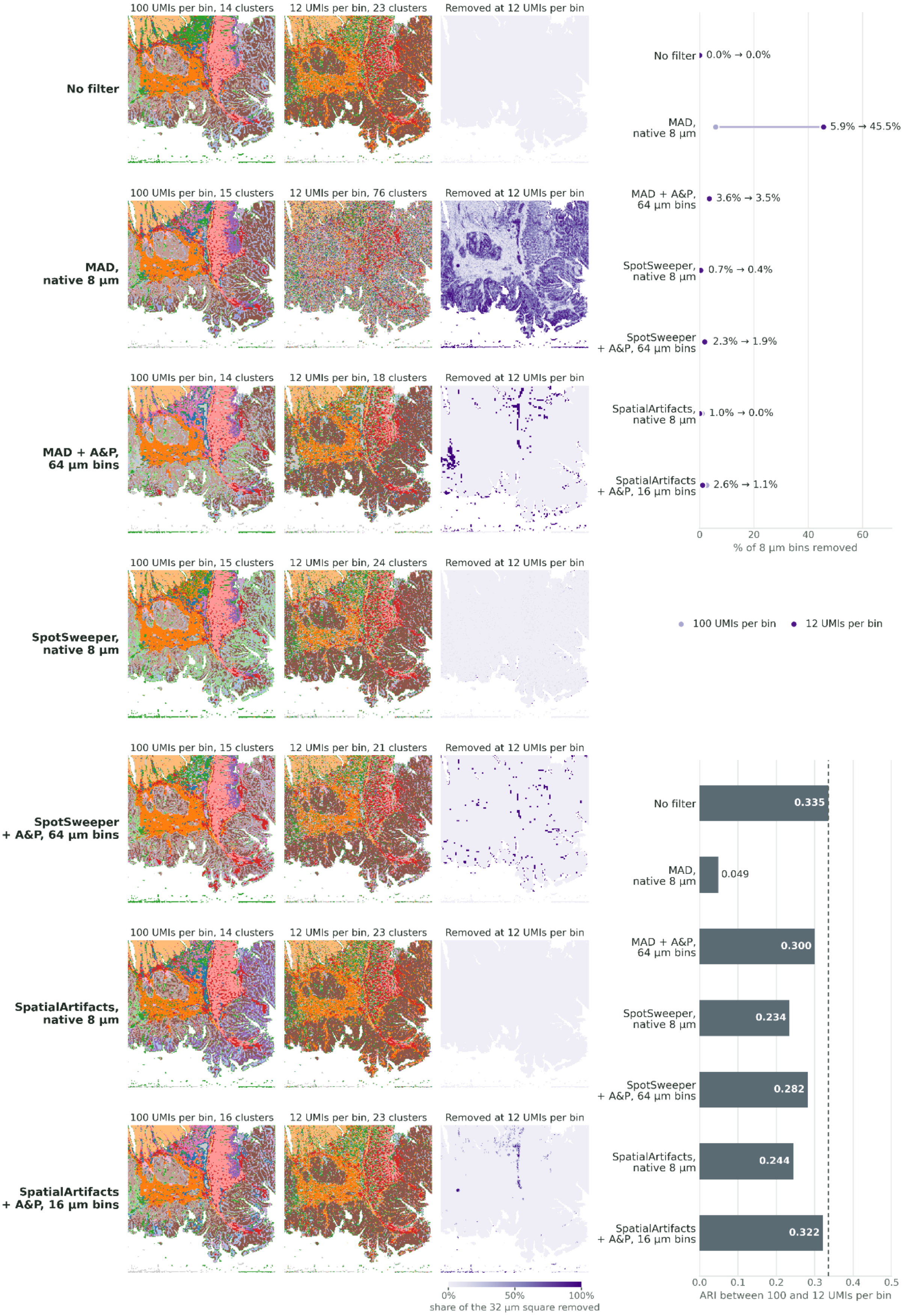

No filter
100 UMIs per bin, 14 clusters
12 UMIs per bin, 23 clusters
Removed at 12 UMIs per bin
MAD, native 8 µm
100 UMIs per bin, 15 clusters
12 UMIs per bin, 76 clusters
Removed at 12 UMIs per bin
MAD + A&P, 64 µm bins
100 UMIs per bin, 14 clusters
12 UMIs per bin, 18 clusters
Removed at 12 UMIs per bin
SpotSweeper, native 8 µm
100 UMIs per bin, 15 clusters
12 UMIs per bin, 24 clusters
Removed at 12 UMIs per bin
SpotSweeper + A&P, 64 µm bins
100 UMIs per bin, 15 clusters
12 UMIs per bin, 21 clusters
Removed at 12 UMIs per bin
SpatialArtifacts, native 8 µm
100 UMIs per bin, 14 clusters
12 UMIs per bin, 23 clusters
Removed at 12 UMIs per bin
SpatialArtifacts + A&P, 16 µm bins
100 UMIs per bin, 16 clusters
12 UMIs per bin, 23 clusters
Removed at 12 UMIs per bin
0% 50% 100%
share of the 32 µm square removed
No filter 0.0% → 0.0%
MAD, native 8 µm 5.9% → 45.5%
MAD + A&P, 64 µm bins 3.6% → 3.5%
SpotSweeper, native 8 µm 0.7% → 0.4%
SpotSweeper + A&P, 64 µm bins 2.3% → 1.9%
SpatialArtifacts, native 8 µm 1.0% → 0.0%
SpatialArtifacts + A&P, 16 µm bins 2.6% → 1.1%
0 20 40 60
% of 8 µm bins removed
100 UMIs per bin
12 UMIs per bin
No filter 0.335
MAD, native 8 µm 0.049
MAD + A&P, 64 µm bins 0.300
SpotSweeper, native 8 µm 0.234
SpotSweeper + A&P, 64 µm bins 0.282
SpatialArtifacts, native 8 µm 0.244
SpatialArtifacts + A&P, 16 µm bins 0.322
0.0 0.1 0.2 0.3 0.4 0.5
ARI between 100 and 12 UMIs per bin

**b**

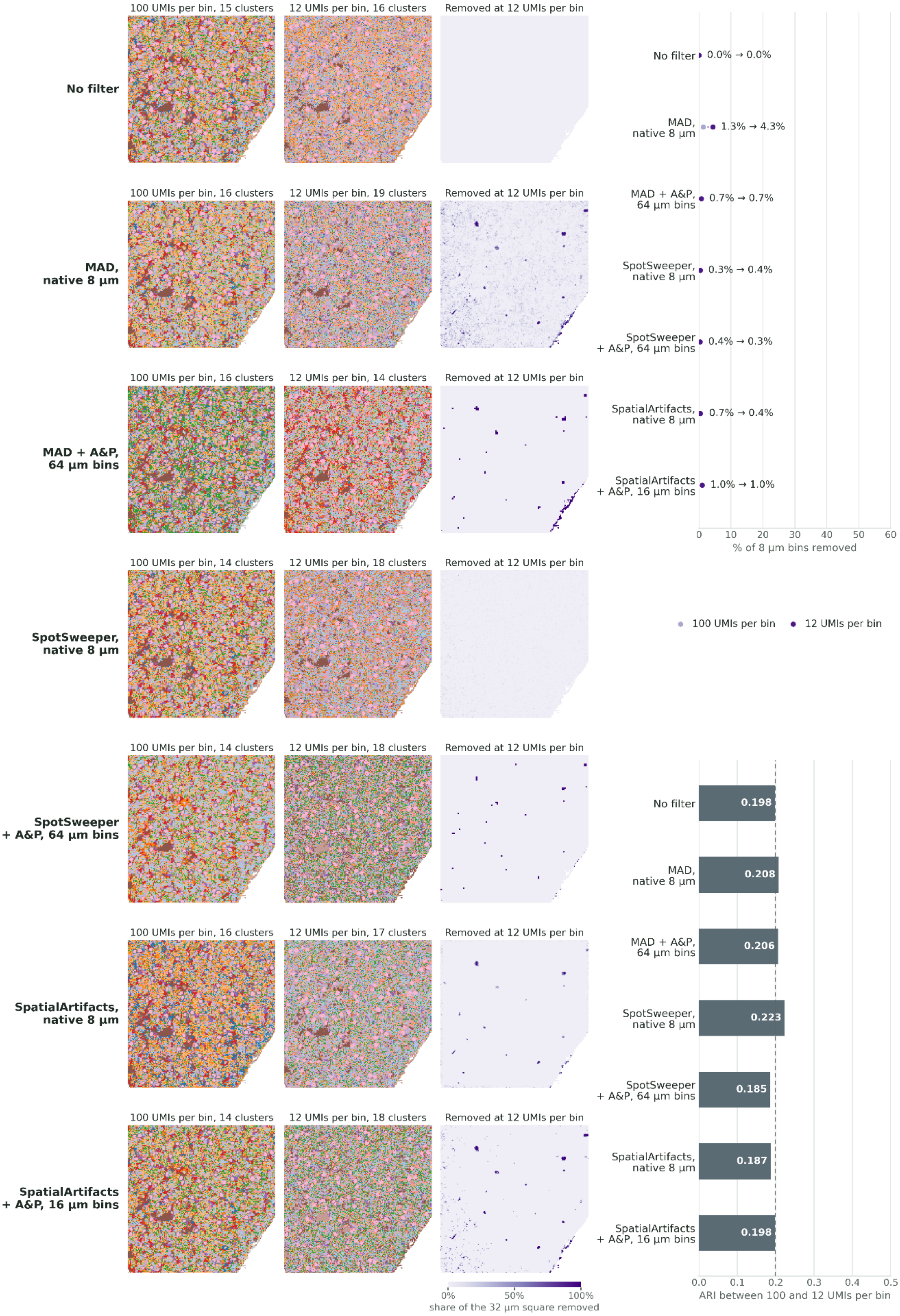

No filter
100 UMIs per bin, 15 clusters
12 UMIs per bin, 16 clusters
Removed at 12 UMIs per bin
MAD, native 8 µm
100 UMIs per bin, 16 clusters
12 UMIs per bin, 19 clusters
Removed at 12 UMIs per bin
MAD + A&P, 64 µm bins
100 UMIs per bin, 16 clusters
12 UMIs per bin, 14 clusters
Removed at 12 UMIs per bin
SpotSweeper, native 8 µm
100 UMIs per bin, 14 clusters
12 UMIs per bin, 18 clusters
Removed at 12 UMIs per bin
SpotSweeper + A&P, 64 µm bins
100 UMIs per bin, 14 clusters
12 UMIs per bin, 18 clusters
Removed at 12 UMIs per bin
SpatialArtifacts, native 8 µm
100 UMIs per bin, 16 clusters
12 UMIs per bin, 17 clusters
Removed at 12 UMIs per bin
SpatialArtifacts + A&P, 16 µm bins
100 UMIs per bin, 14 clusters
12 UMIs per bin, 18 clusters
Removed at 12 UMIs per bin
0% 50% 100%
share of the 32 µm square removed
No filter 0.0% → 0.0%
MAD, native 8 µm 1.3% → 4.3%
MAD + A&P, 64 µm bins 0.7% → 0.7%
SpotSweeper, native 8 µm 0.3% → 0.4%
SpotSweeper + A&P, 64 µm bins 0.4% → 0.3%
SpatialArtifacts, native 8 µm 0.7% → 0.4%
SpatialArtifacts + A&P, 16 µm bins 1.0% → 1.0%
0 10 20 30 40 50 60
% of 8 µm bins removed
100 UMIs per bin
12 UMIs per bin
No filter 0.198
MAD, native 8 µm 0.208
MAD + A&P, 64 µm bins 0.206
SpotSweeper, native 8 µm 0.223
SpotSweeper + A&P, 64 µm bins 0.185
SpatialArtifacts, native 8 µm 0.187
SpatialArtifacts + A&P, 16 µm bins 0.198
0.0 0.1 0.2 0.3 0.4 0.5
ARI between 100 and 12 UMIs per bin

**c**

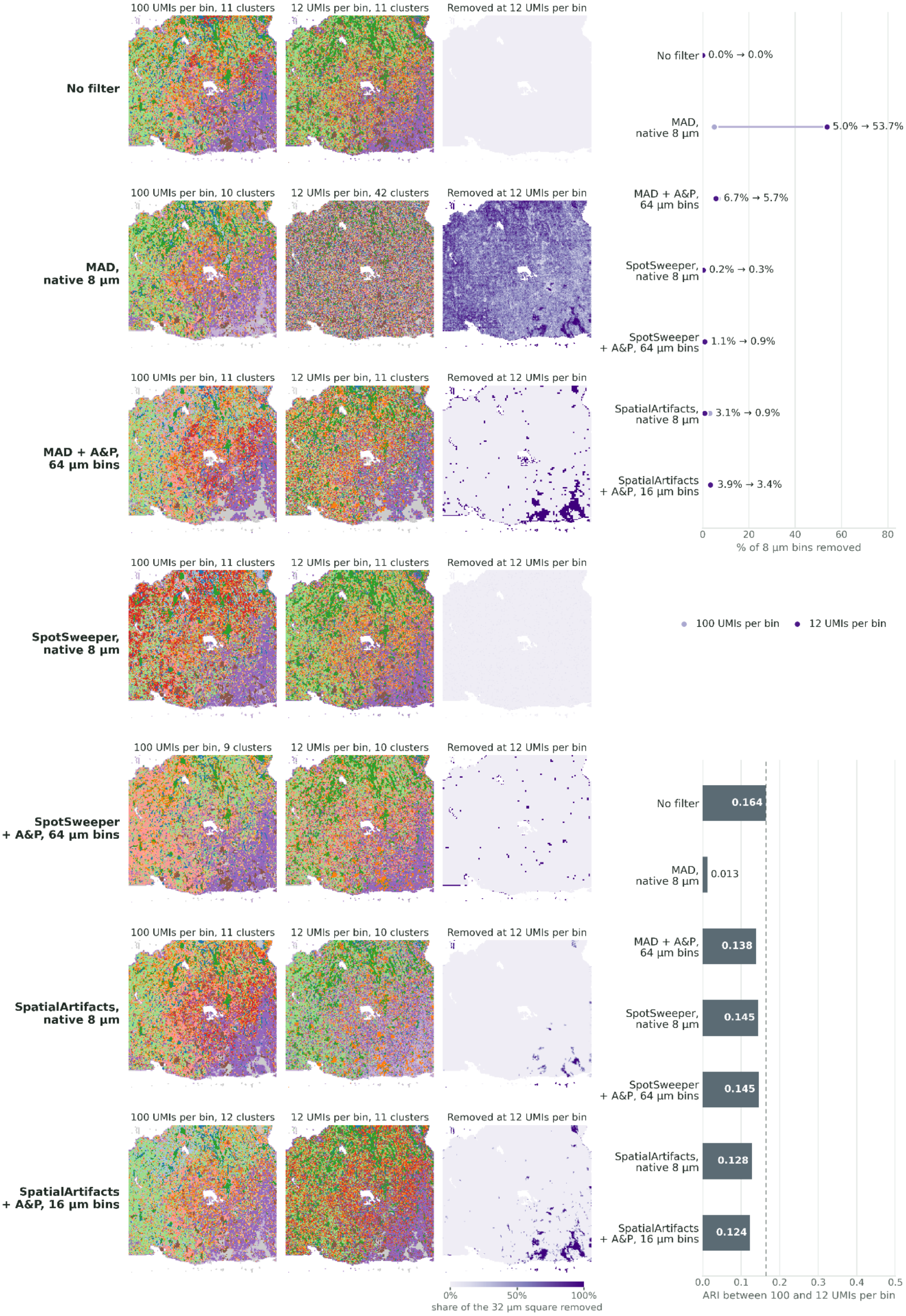


No filter
100 UMIs per bin, 11 clusters
12 UMIs per bin, 11 clusters
Removed at 12 UMIs per bin
MAD, native 8 µm
100 UMIs per bin, 10 clusters
12 UMIs per bin, 42 clusters
Removed at 12 UMIs per bin
MAD + A&P, 64 µm bins
100 UMIs per bin, 11 clusters
12 UMIs per bin, 11 clusters
Removed at 12 UMIs per bin
SpotSweeper, native 8 µm
100 UMIs per bin, 11 clusters
12 UMIs per bin, 11 clusters
Removed at 12 UMIs per bin
SpotSweeper + A&P, 64 µm bins
100 UMIs per bin, 9 clusters
12 UMIs per bin, 10 clusters
Removed at 12 UMIs per bin
SpatialArtifacts, native 8 µm
100 UMIs per bin, 11 clusters
12 UMIs per bin, 10 clusters
Removed at 12 UMIs per bin
SpatialArtifacts + A&P, 16 µm bins
100 UMIs per bin, 12 clusters
12 UMIs per bin, 11 clusters
Removed at 12 UMIs per bin
0% 50% 100%
share of the 32 µm square removed
No filter 0.0% → 0.0%
MAD, native 8 µm 5.0% → 53.7%
MAD + A&P, 64 µm bins 6.7% → 5.7%
SpotSweeper, native 8 µm 0.2% → 0.3%
SpotSweeper + A&P, 64 µm bins 1.1% → 0.9%
SpatialArtifacts, native 8 µm 3.1% → 0.9%
SpatialArtifacts + A&P, 16 µm bins 3.9% → 3.4%
0 20 40 60 80
% of 8 µm bins removed
100 UMIs per bin
12 UMIs per bin
No filter 0.164
MAD, native 8 µm 0.013
MAD + A&P, 64 µm bins 0.138
SpotSweeper, native 8 µm 0.145
SpotSweeper + A&P, 64 µm bins 0.145
SpatialArtifacts, native 8 µm 0.128
SpatialArtifacts + A&P, 16 µm bins 0.124
0.0 0.1 0.2 0.3 0.4 0.5
ARI between 100 and 12 UMIs per bin

**d**

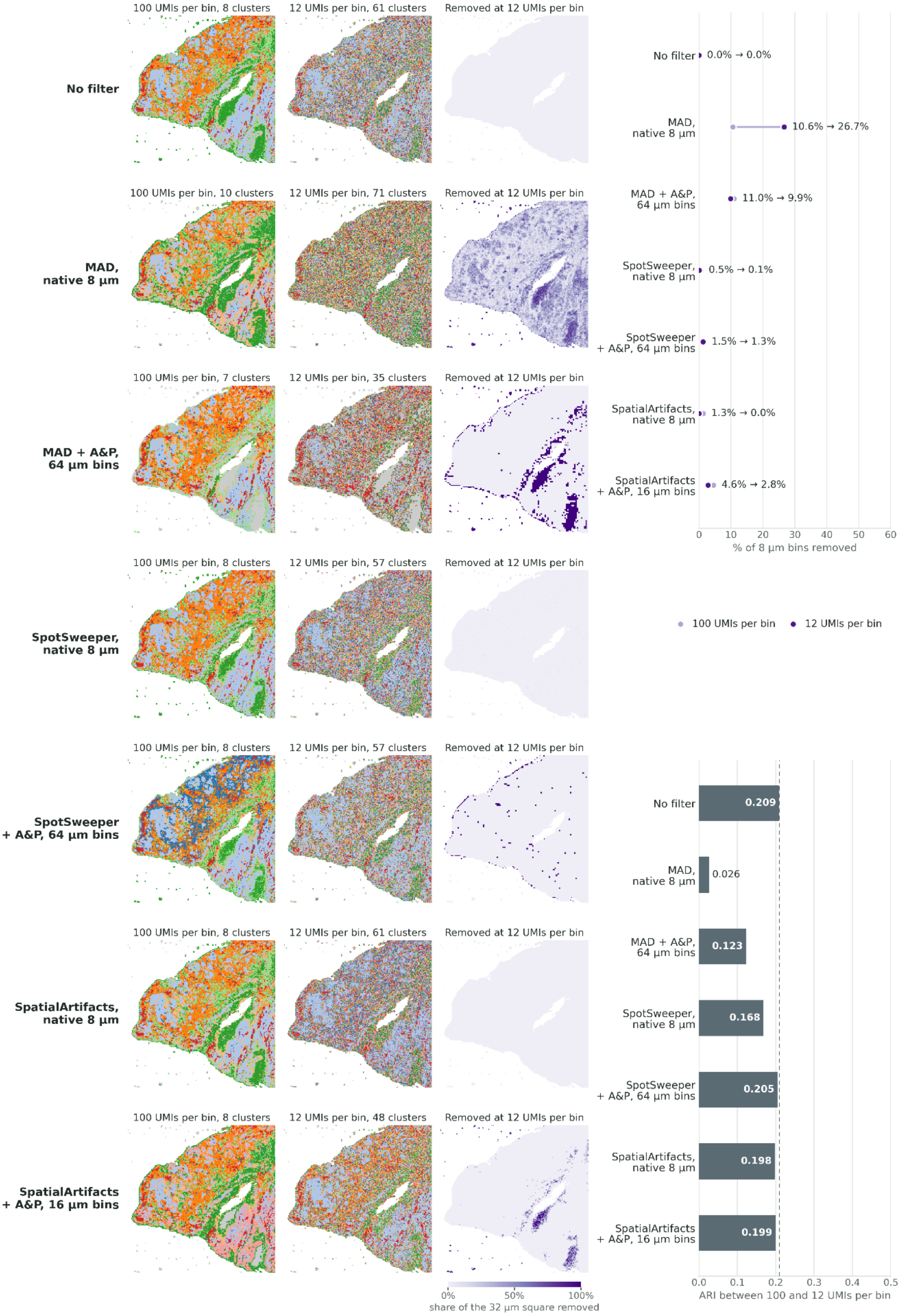

No filter
100 UMIs per bin, 8 clusters
12 UMIs per bin, 61 clusters
Removed at 12 UMIs per bin
MAD, native 8 µm
100 UMIs per bin, 10 clusters
12 UMIs per bin, 71 clusters
Removed at 12 UMIs per bin
MAD + A&P, 64 µm bins
100 UMIs per bin, 7 clusters
12 UMIs per bin, 35 clusters
Removed at 12 UMIs per bin
SpotSweeper, native 8 µm
100 UMIs per bin, 8 clusters
12 UMIs per bin, 57 clusters
Removed at 12 UMIs per bin
SpotSweeper + A&P, 64 µm bins
100 UMIs per bin, 8 clusters
12 UMIs per bin, 57 clusters
Removed at 12 UMIs per bin
SpatialArtifacts, native 8 µm
100 UMIs per bin, 8 clusters
12 UMIs per bin, 61 clusters
Removed at 12 UMIs per bin
SpatialArtifacts + A&P, 16 µm bins
100 UMIs per bin, 8 clusters
12 UMIs per bin, 48 clusters
Removed at 12 UMIs per bin
0% 50% 100%
share of the 32 µm square removed
No filter 0.0% → 0.0%
MAD, native 8 µm 10.6% → 26.7%
MAD + A&P, 64 µm bins 11.0% → 9.9%
SpotSweeper, native 8 µm 0.5% → 0.1%
SpotSweeper + A&P, 64 µm bins 1.5% → 1.3%
SpatialArtifacts, native 8 µm 1.3% → 0.0%
SpatialArtifacts + A&P, 16 µm bins 4.6% → 2.8%
0 10 20 30 40 50 60
% of 8 µm bins removed
100 UMIs per bin
12 UMIs per bin
No filter 0.209
MAD, native 8 µm 0.026
MAD + A&P, 64 µm bins 0.123
SpotSweeper, native 8 µm 0.168
SpotSweeper + A&P, 64 µm bins 0.205
SpatialArtifacts, native 8 µm 0.198
SpatialArtifacts + A&P, 16 µm bins 0.199
0.0 0.1 0.2 0.3 0.4 0.5
ARI between 100 and 12 UMIs per bin

**Supplementary Fig. S5. Clustering maps of four sections at two sequencing depths.** Human colon cancer FFPE (**a**), human kidney FFPE (**b**), human lung cancer FFPE (**c**) and 3′ polyA human ovarian cancer (**d**). Rows are the QC arms of **Figure 4b**. The first two columns are the clusterings at 100 and 12 UMIs per bin, drawn in 32 µm squares, with the number of clusters above each map. Colours denote clusters, matched to the clustering without a filter at 100 UMIs per bin. Grey marks a square that was removed entirely. The third column shades each square by the share of it removed at 12 UMIs per bin. Top right, the share of 8 µm bins that each arm removed at 100 (light dot) and 12 (dark dot) UMIs per bin. Bottom right, the ARI between the two clusterings; the dashed line is the ARI without a filter.

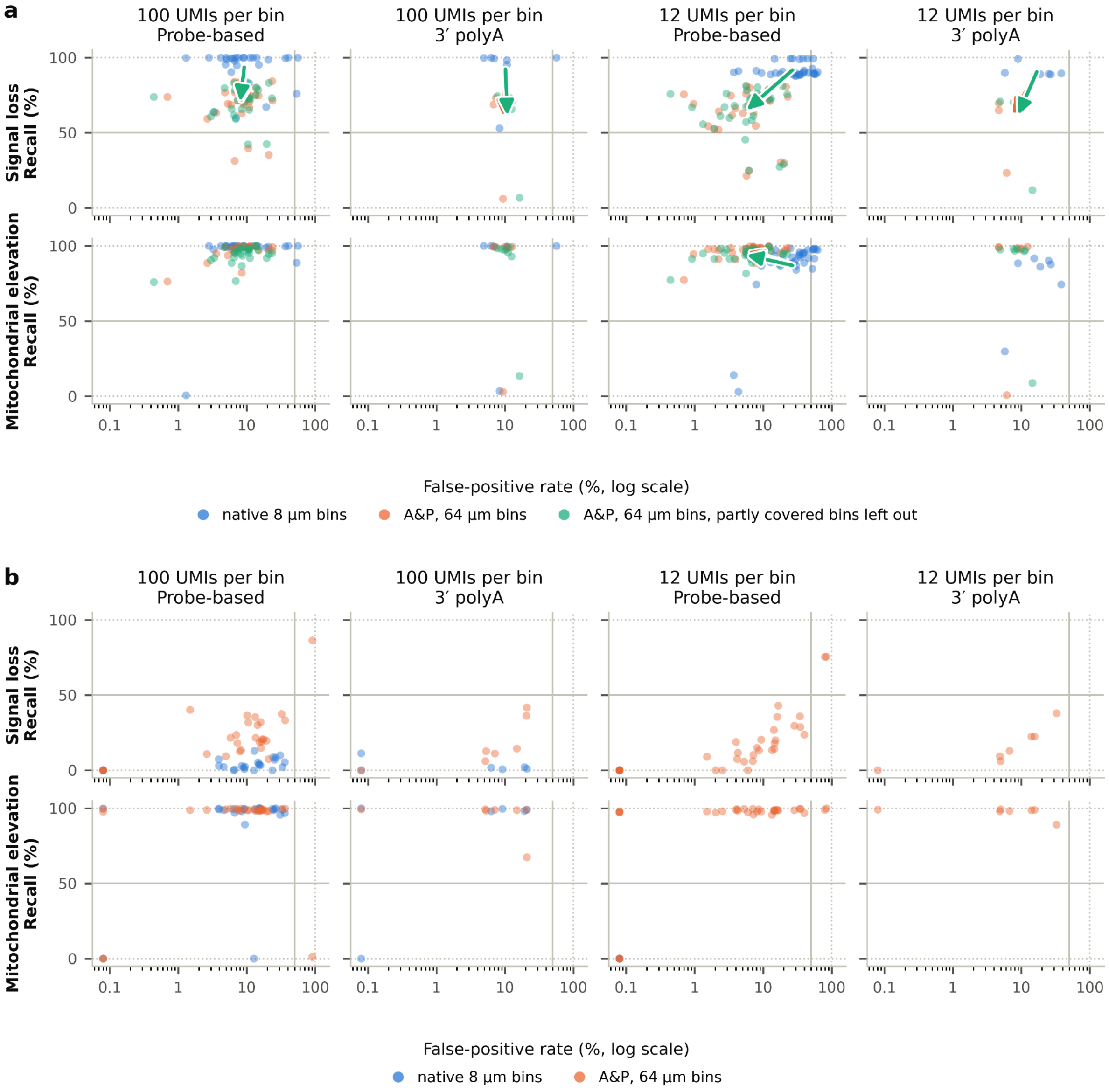

a
100 UMIs per bin Probe-based
100 UMIs per bin 3′ polyA
12 UMIs per bin Probe-based
12 UMIs per bin 3′ polyA
Signal loss Recall (%)
100
50
0
Mitochondrial elevation Recall (%)
100
50
0
0.1 1 10 100
0.1 1 10 100
0.1 1 10 100
0.1 1 10 100
False-positive rate (%, log scale)
native 8 µm bins
A&P, 64 µm bins
A&P, 64 µm bins, partly covered bins left out
b
100 UMIs per bin Probe-based
100 UMIs per bin 3′ polyA
12 UMIs per bin Probe-based
12 UMIs per bin 3′ polyA
Signal loss Recall (%)
100
50
0
Mitochondrial elevation Recall (%)
100
50
0
0.1 1 10 100
0.1 1 10 100
0.1 1 10 100
0.1 1 10 100
False-positive rate (%, log scale)
native 8 µm bins
A&P, 64 µm bins

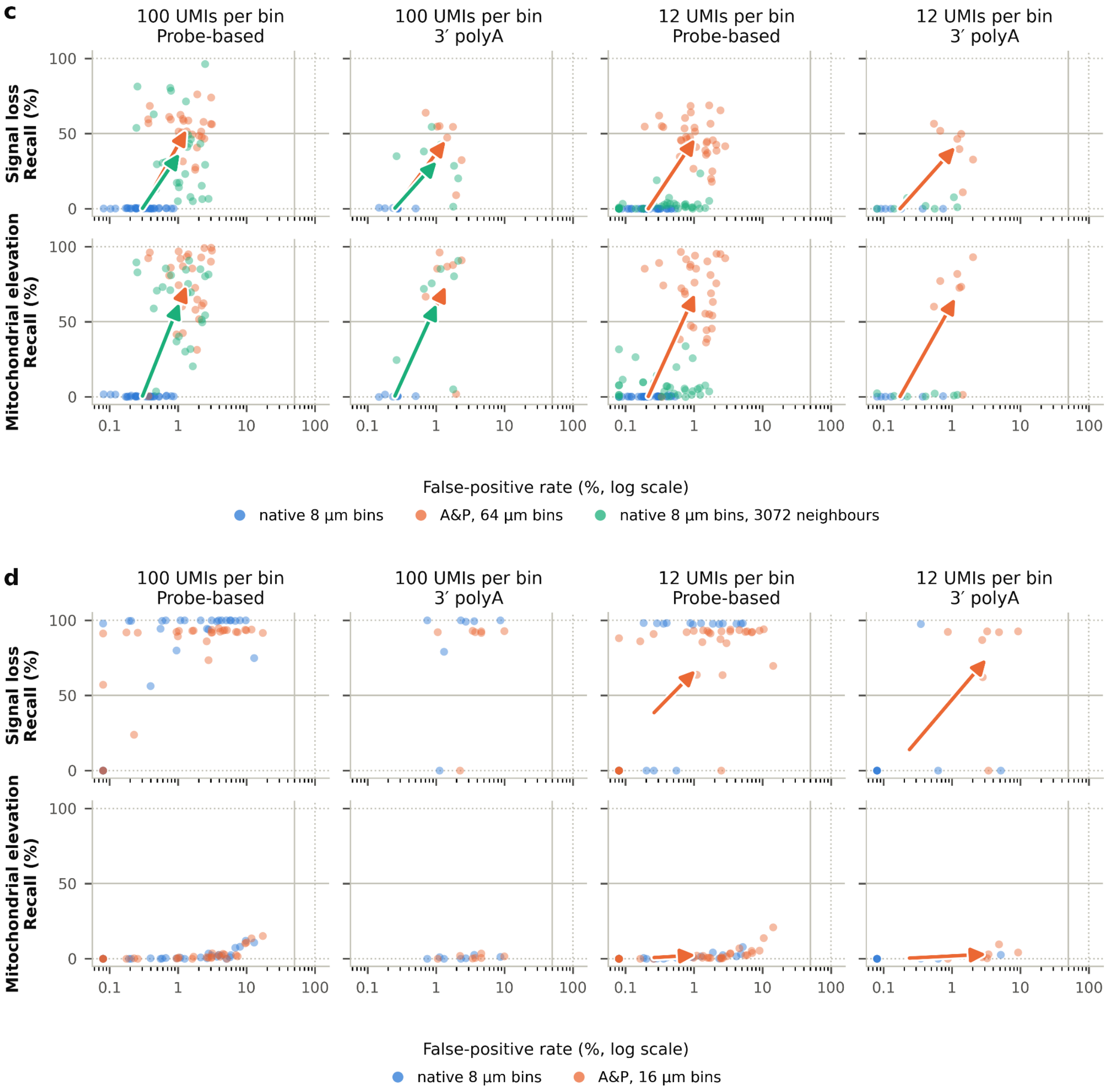


**Supplementary Fig. S6. Recall against false-positive rate for 256 µm-diameter LQRs.** The MAD threshold (a), miQC (b), SpotSweeper (c) and SpatialArtifacts (d). Columns are the sequencing depth and chemistry, and rows the LQR type. Each dot is one section. Blue, native 8 µm bins; orange, A&P on 64 µm bins (16 µm for SpatialArtifacts). Green in a, A&P that leaves partly covered bins out of the threshold; green in c, 3072 neighbours on native 8 µm bins. Arrows run from the mean on native bins to the mean of each other arm, in that arm’s colour. An arrow is drawn only where both means rest on at least five sections and clearly differ. Solid grey lines mark 50% on both axes, and dotted grey lines 0% and 100% recall and 100% false-positive rate. False-positive rates below 0.08% are plotted at 0.08% on the log scale. Probe-based sections, n = 28 at 100 UMIs per bin and 33 at 12; 3′ polyA sections, n = 7. miQC on native 8 µm bins could be fitted on 24 probe-based and six 3′ polyA sections at 100

UMIs per bin. At 12 UMIs per bin, it could be fitted on 3 probe-based sections for signal loss, 2 for mitochondrial elevation and no 3′ polyA section.

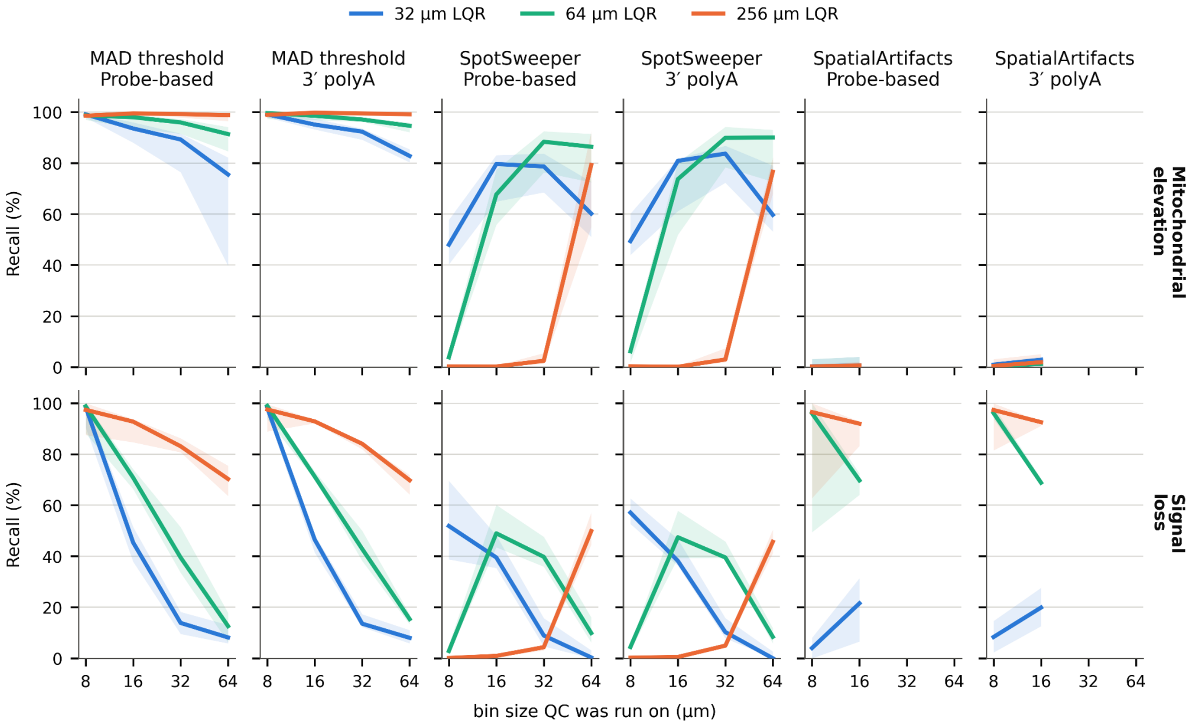


**Supplementary Fig. S7. Recall against bin size at a sequencing depth of 50 UMIs per bin.** Laid out as in **Figure 2**. Probe-based sections, n = 33; 3′ polyA sections, n = 7.

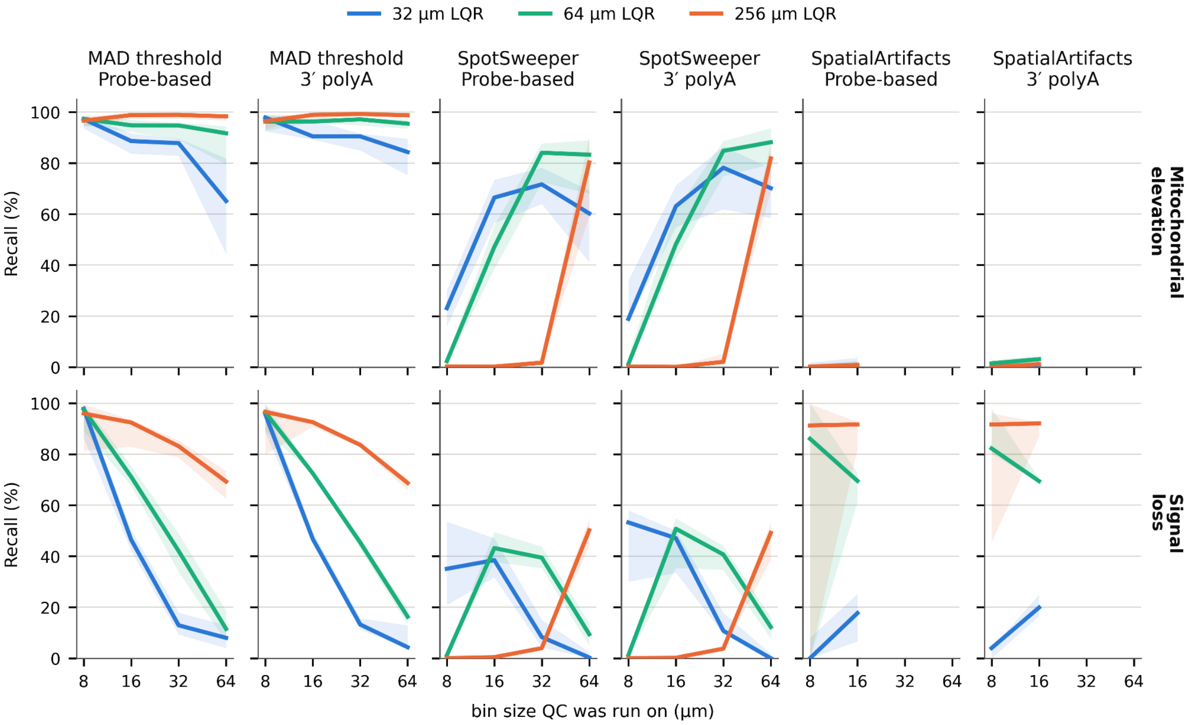


**Supplementary Fig. S8. Recall against bin size at a sequencing depth of 25 UMIs per bin.** Laid out as in **Figure 2**. Probe-based sections, n = 33; 3′ polyA sections, n = 7.

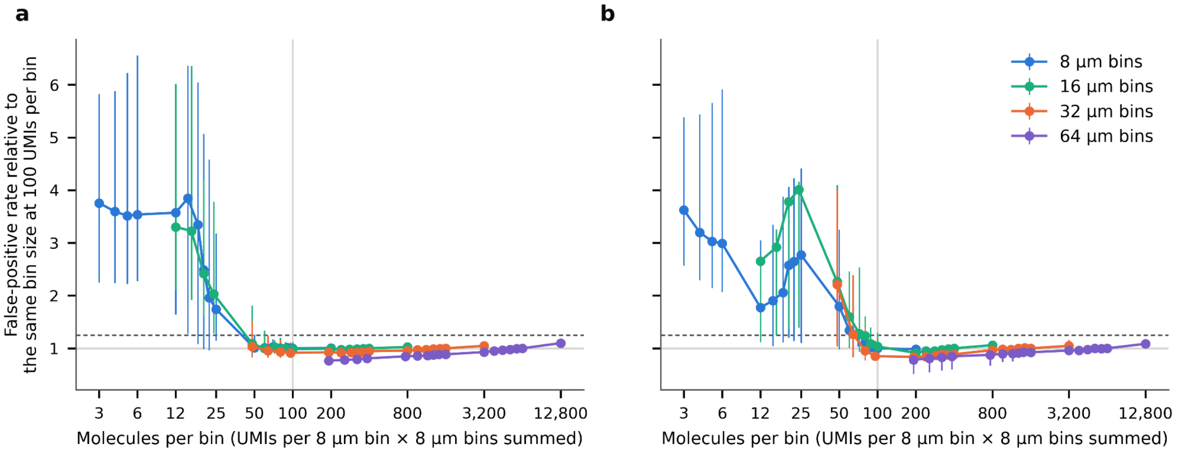


**Supplementary Fig. S9. False-positive rate of the MAD threshold against molecules per bin.** Probe-based (a, n = 28) and 3′ polyA sections (b, n = 7), on the uninjected condition. Depths comprise the four benchmark depths and 13 further depths from 3 to 200 UMIs per bin. Molecules per bin are the UMIs per 8 µm bin times the number of 8 µm bins summed. The y axis is each section’s false-positive rate divided by its rate on the same bin size at 100 UMIs per bin. Colour indicates bin size. Dots are medians over sections and vertical bars interquartile ranges. Grey horizontal line, a ratio of 1; dashed line, a ratio of 1.25, the limit used in the QC procedure; grey vertical line, 100 molecules per bin. No combination of depth and bin size gave between 25 and 48 molecules per bin. At 200 UMIs per bin, n = 25 (a) and 5 (b).

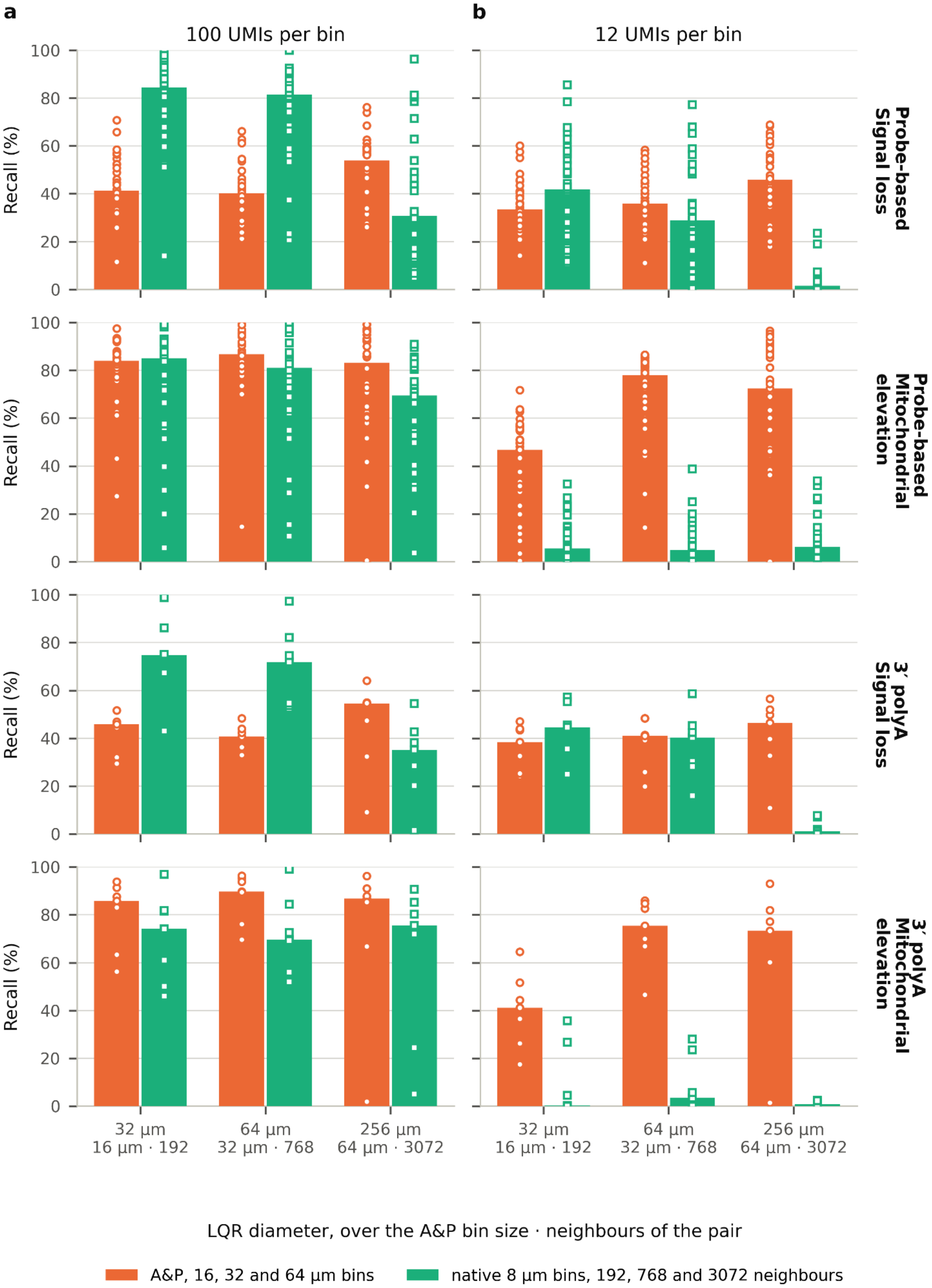



**Supplementary Fig. S10. Recall with A&P and with a widened neighbourhood of the same area.** Sequencing depth is 100 (a) and 12 (b) UMIs per 8 µm bin, and rows are the chemistry and LQR type. Each LQR diameter is paired with one A&P bin size and the widened arm of the same area, as labelled under each diameter. The pairs are 16 µm bins and 192 neighbours for 32 µm-diameter LQRs, 32 µm bins and 768 neighbours for 64 µm, and 64 µm bins and 3072 neighbours for 256 µm. Orange, SpotSweeper with A&P; green, SpotSweeper on 8 µm bins with the widened neighbourhood. Bars show medians over the sections that carry both arms of a pair, and markers show individual sections. Probe-based sections, $n = 28$ at 100 UMIs per bin and 33 at 12; 3′ polyA sections, $n = 7$.

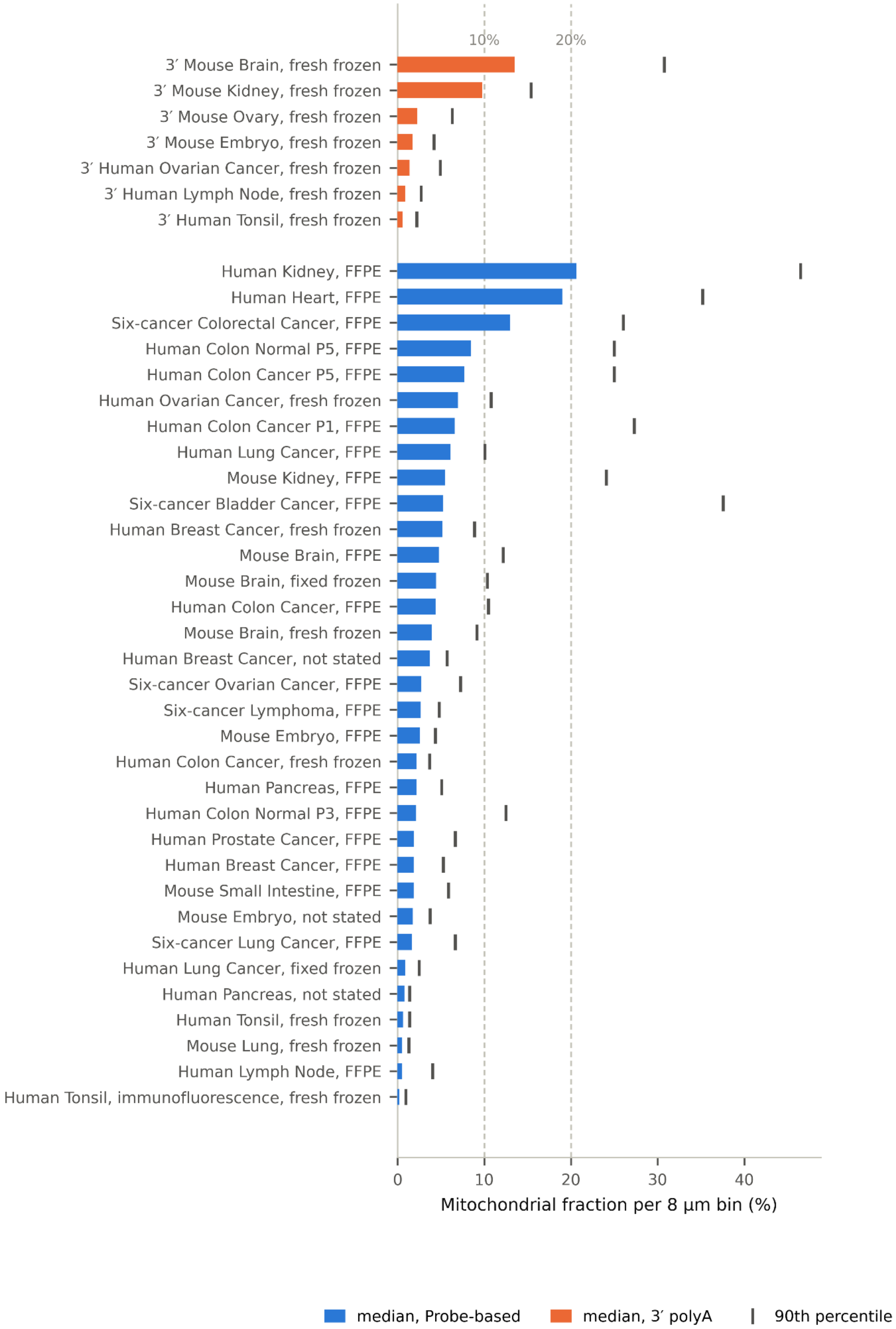



**Supplementary Fig. S11. Baseline mitochondrial fraction of each section.** Fraction of counts from mitochondrial genes in the in-tissue 8 µm bins before any injection. Bars show medians, coloured by chemistry, and ticks 90th percentiles. Dashed lines mark 10% and 20%.

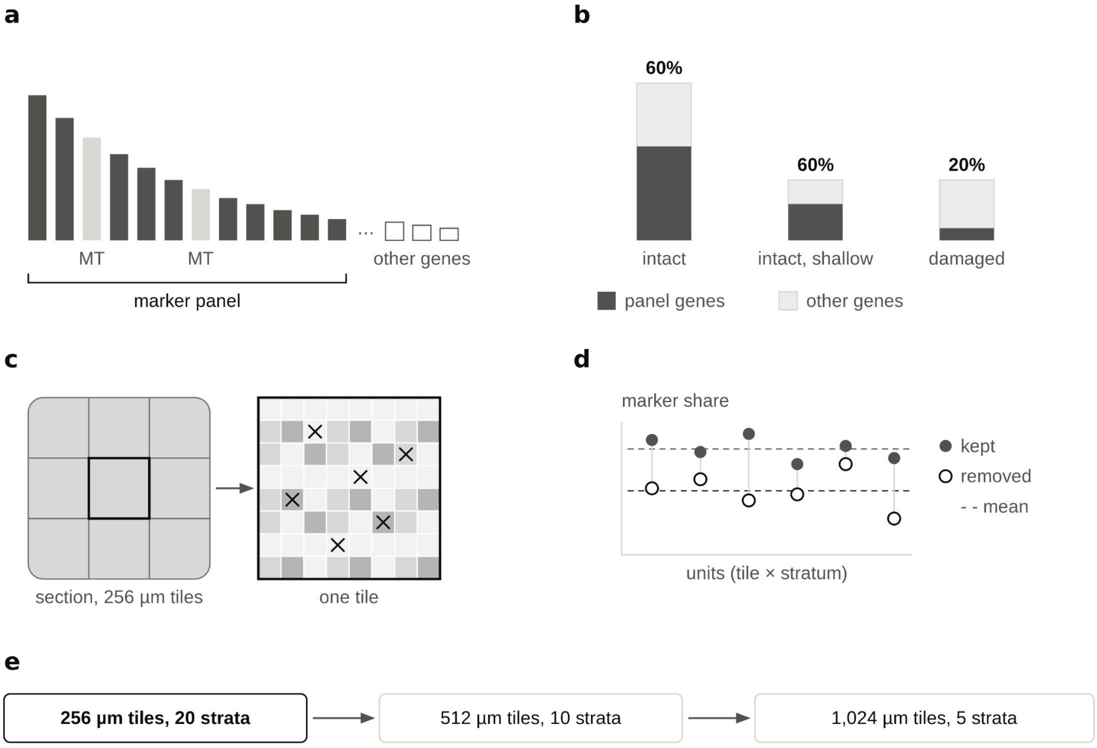


**Supplementary Fig. S12. The marker check.** **a**, Genes ranked by total count; the marker panel (dark) comprises the 20 most abundant genes once mitochondrial (MT) genes are left out. **b**, The marker share of a bin is the share of its counts from panel genes (dark); it stays the same in a shallower intact bin but falls in a damaged one. **c**, Removed (×) and kept bins are compared within one tile and one library-size stratum (shade). **d**, Each pair of dots is one such unit. Dashed lines are the means over units, and the ratio of the removed mean to the kept mean is the marker retention ratio. **e**, Matching levels, tried from left to right until enough units qualify.

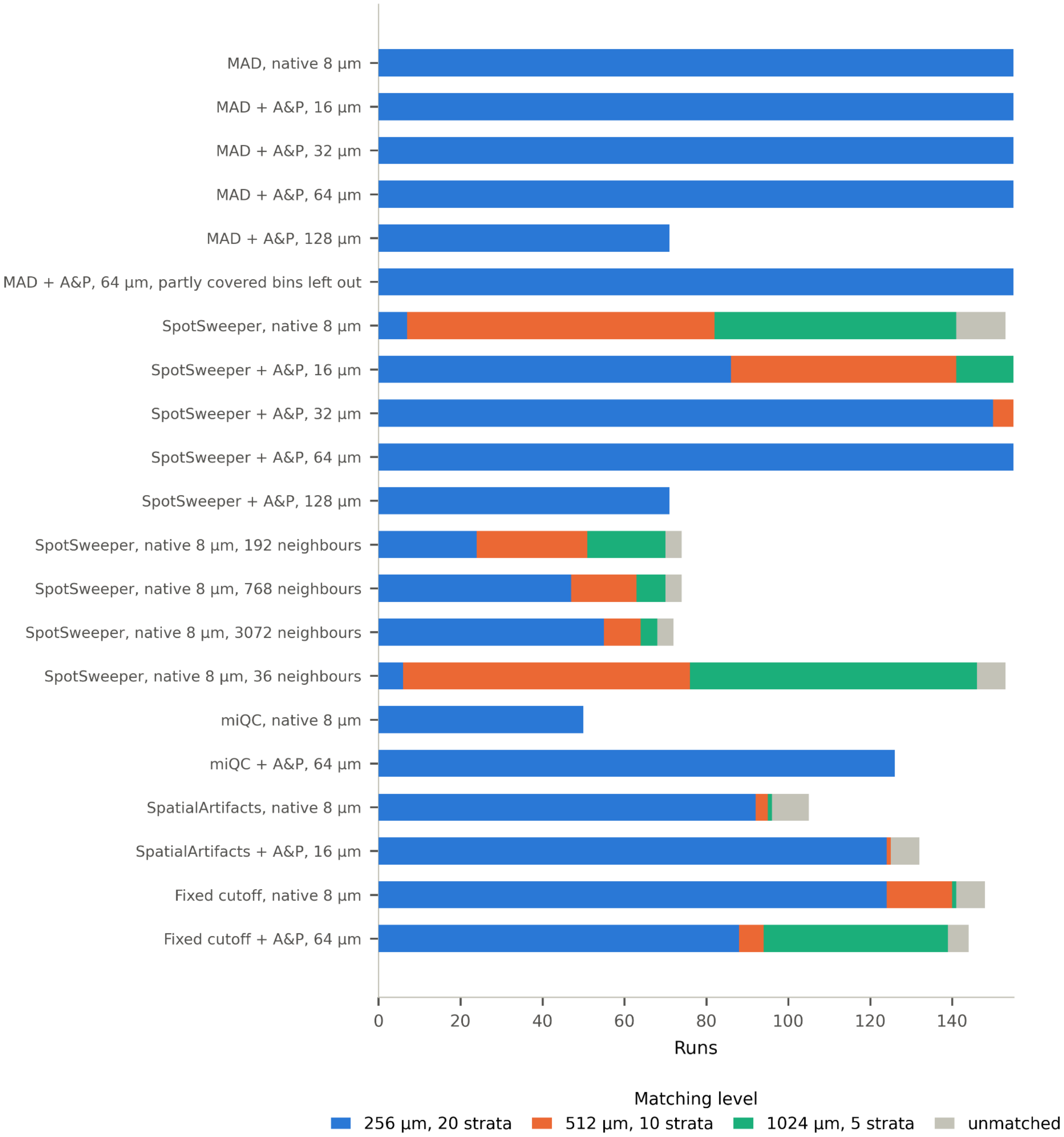


**Supplementary Fig. S13. Matching level reached by the marker check.** Each bar is one arm (**Supplementary Table S11**, with the two variants of the supplementary analyses), and its length gives the number of runs with that arm. Colours give the matching level at which removed and kept bins could be compared, from the finest (256 µm tiles, 20 library-size strata) to the coarsest (1024 µm tiles, 5 strata); grey, no level qualified.
