## Supplementary Methods for "How should sub-cellular spatial transcriptomics be quality controlled? A guideline from a benchmark with injected damage"

### S1. Marker retention ratio

The marker check characterises the removed tissue on the uninjected condition of every run (**Supplementary Fig. S12**).

The comparison follows the marker validation of SpatialArtifacts (main text reference 11), which compared the expression of tissue marker genes between flagged and normal spots. Two aspects differ, for the reasons given below: the panel is taken from the data rather than chosen by hand, and removed and kept bins are compared only within units matched for location and library size.

*Panel.* The 20 most abundant non-mitochondrial genes of the section by total count. Mitochondrial genes are excluded because mitochondrial elevation is one of the injected LQR types. The panel’s share of all counts varies by tissue, from 4.0% in human kidney FFPE to 74.8% in human pancreas (n = 40 sections).

*Per-bin statistic.* Marker share = panel counts ÷ total counts in the bin.

*Matching.* Removed and kept bins are compared only within a matched unit defined jointly by location (a 256 µm tile, 32 × 32 bins) and library size (one of 20 strata, the percentiles of $\log_{10}(\text{total} + 1)$). A unit contributes if it holds at least 10 bins of each group, and an arm is reported if at least 5 units qualify. Where an arm removes too few bins to match at that resolution, the grid is coarsened along a ladder fixed in advance (256 µm and 20 strata, then 512 µm and 10, then 1024 µm and 5), stopping at the first level that qualifies. The level reached is reported with the ratio.

*Statistic.* Within each unit, the median marker share is taken for each group, and the ratio is the mean of the removed medians over the mean of the kept medians. A ratio of 1.00 is expected if removed bins are indistinguishable from the kept tissue, whereas a ratio below 1.00 indicates that part of what was counted as false positives was real damage. Over the six main arms (MAD and SpotSweeper on 8 and 64 µm bins, SpatialArtifacts on 8 and 16 µm bins) and every run in both chemistries, there were 855 arm-by-run estimates. Of these, 688 resolved at the finest matching level, 79 at the second and 60 at the third, and 28 could not be matched at any level (**Supplementary Fig. S13**). Of the 827 matched estimates, 123 gave no ratio, because in every matched unit more than half of the kept bins carried no panel counts, which made the kept median, and therefore the denominator of the ratio, zero. These were mostly at low sequencing depth: 59 at 12 UMIs per bin, 38 at 25, 20 at 50 and 6 at 100. Such an estimate is reported as missing rather than as a ratio of 1, and 704 of the 855 estimates therefore carry a ratio. The ratio is plotted beside the share of tissue it qualifies, for every arm and sequencing depth, in **Supplementary Fig. S3**.

### S2. What the removed tissue was

Most QC arms remove bins that carry less tissue RNA than the bins they keep. Part of what the main text counts as false positives is therefore likely to be real damage.

Matching on location and library size alters the estimate. At 100 UMIs per bin, the unmatched comparison gives a ratio of 0.55 for the MAD threshold on 8 µm bins, whereas the matched comparison gives 0.85 ($n = 28$). On 64 µm bins with A&P the estimate moves from 0.54 to 0.91 ($n = 28$), and for SpatialArtifacts on 8 µm bins from 0.00 to 0.73 ($n = 21$), likely because the bins it removes carry almost no counts. For SpotSweeper on 8 µm bins it moves from 0.83 to 0.82 ($n = 26$). Without matching, removed bins are compared with kept bins that carry more counts, so the comparison partly reflects library size.

Across all probe-based runs, the matched ratio lies below 1 for most arms. It does so most consistently for the MAD threshold on 8 µm bins, median 0.85 and below 1 in 114 of 125 runs ($p < 0.001$), and for SpatialArtifacts on 8 µm bins, median 0.66 and below 1 in 40 of 49 runs ($p < 0.001$). The MAD threshold on 64 µm bins gives 0.93, below 1 in 82 of 126 runs ($p < 0.001$), SpotSweeper on 8 µm bins 0.87, in 61 of 94 ($p = 0.0035$), and SpatialArtifacts on 16 µm bins 0.92, in 41 of 63 ($p = 0.023$). SpotSweeper on 64 µm bins lies on both sides of 1, median 0.97 and below 1 in 64 of 124 runs ($p = 0.79$). SpotSweeper has a ratio in fewer runs on 8 µm bins than on 64 µm bins, and 20 of the 33 runs without one are at 12 UMIs per bin. In the 93 runs with a ratio on both bin sizes, it lies below 1 in 60 on 8 µm bins ($p = 0.0046$) and in 51 on 64 µm bins ($p = 0.41$). The ratio is read as a share of what matched kept bins carry: a ratio of 0.85 thus means that the removed bins held 85% of the kept bins’ panel fraction.

The other two section-wide tests behave differently. miQC removes bins with less marker RNA, median 0.85 on 8 µm bins, below 1 in 40 of the 43 runs where it could be fitted, and 0.88 on 64 µm bins, in 76 of 102 ($p < 0.001$ for both). The fixed cutoff removes a median of 95.7% of the tissue on 8 µm bins and 98.3% on 64 µm bins, and its median ratio is 0.99 on both, below 1 in 64 of 109 runs on 8 µm bins ($p = 0.084$) and in 68 of 113 on 64 µm bins ($p = 0.038$).

The two MAD arms differ more in how much they remove than in what they remove. Their median ratios are 0.85 on 8 µm bins and 0.93 on 64 µm bins, whereas the median shares of tissue they remove across all runs are 13.3% and 6.6%.

The ratio shows considerable variation between sections. For the MAD threshold on 8 µm bins, it ranges from 0.06 in human kidney FFPE to 1.13 in human breast cancer fresh frozen (median over sequencing depths, $n = 33$ sections).

### S3. Why the mixture model keeps detached tissue

miQC is designed to find compromised cells from their mitochondrial fraction and number of detected genes. By default it keeps every observation whose mitochondrial fraction lies below the fitted line of intact cells, a setting its documentation recommends keeping in almost all cases. A bin that has lost its counts has lost its mitochondrial counts too. It therefore sits below that line and is kept. A second default removes observations with both low complexity and a high mitochondrial fraction, the opposite corner of the plane, and therefore does not reach such a bin. Keeping every observation below the intact line protects intact cells with low mitochondrial content, which suits dissociated cells, the data miQC was built for. On a tissue section, however, low counts with low mitochondrial content are also the signature of detached or mechanically lost tissue. The same default therefore also keeps lost tissue.

On 8 µm bins, miQC could not be fitted in 12.2% of the fits at 100 UMIs per bin and in 92.2% at 12. On 64 µm bins it was fitted in every section at every depth (**Supplementary Fig. S6b**). Its F1 for 256 µm-diameter LQRs at 100 UMIs per bin was 0.456 for mitochondrial elevation, against 0.424 for the MAD threshold on the same bins (higher in 15 of 28 probe-based sections, $p = 0.85$). For signal loss, it was 0.092, against 0.349 (lower in 28 of 28, $p < 0.001$).

### S4. Why the tests fail on native bins at low depth

Three checks, recomputed from the count matrices, establish the premises of the account in the Discussion of why QC fails on native 8 µm bins at low sequencing depth and why larger bins repair it. Each recomputation follows the arm it explains and was validated against that arm’s own verdicts.

**The section-wide test.** The MAD threshold of the 8 µm arm was recomputed on the uninjected condition as its implementation applies it, at 3 MADs for each metric. Library size and genes detected are taken on a $\log_2$ scale without a pseudo-count and flagged in the lower tail, and the mitochondrial fraction is flagged in the upper tail. The recomputed false-positive rate differed from the arm’s by at most 0.55 percentage points in every run. At 100 UMIs per bin, the median probe-based section lost 7.3% of its tissue, 3.9 percentage points through the mitochondrial fraction alone and 3.5 through library size or genes detected (n = 28). At 12 UMIs per bin it lost 33.2%, 23.3 points through the mitochondrial fraction alone and 6.1 through library size or genes detected, of which 4.1 were bins without any molecule (n = 33). Within a section, the false-positive rate rose by a median of 23.9 points from 100 to 12 UMIs per bin, 22.3 of them through the mitochondrial fraction alone. That part rose more than the part through library size or genes detected in 21 of 28 sections ($p = 0.013$). In 3′ polyA sections the rate rose by 8.3 points, 6.6 of them through the mitochondrial fraction alone, and that part rose more in 4 of 7 sections ($p = 1.0$). At 12 UMIs per bin, half or more of the 8 µm bins held no mitochondrial molecule in 28 of 33 probe-based and 5 of 7 3′ polyA sections (a median of 71.0% and 80.2% of bins). In exactly these sections, the median and the MAD of the mitochondrial fraction were both zero. The upper cutoff then sits at zero, and every bin that holds a mitochondrial molecule is removed.

**The neighbourhood test.** SpotSweeper with 48 neighbours on 8 µm bins was recomputed for every bin of the 32 µm-diameter LQRs as its implementation applies it. Each bin receives a modified z score against itself and its 48 nearest neighbours, for log library size and log genes detected in the lower tail and the mitochondrial fraction in the upper tail. A non-finite score is set to zero, and the cutoff is 3. The recomputed verdicts agreed with the arm’s on at least 98.1% of the LQR bins of every run (median 100%). For mitochondrial LQRs at 12 UMIs per bin, the MAD of the mitochondrial fraction in the neighbourhood was zero for a median of 58.8% of LQR bins in probe-based sections and 81.5% in 3′ polyA sections, against 4.8% and 13.5% at 100 UMIs per bin. The share was higher at 12 in 28 of 28 and 7 of 7 sections ($p <$

0.001 and $p = 0.016$). Such a bin scores zero and is kept, and these bins made up 69.6% and 86.0% of the mitochondrial LQR bins that SpotSweeper missed at 12 UMIs per bin. For signal-loss LQRs, the median gap between an LQR bin’s log library size and the median of its neighbourhood narrowed from 3.57 natural-log units at 100 UMIs per bin to 2.08 at 12 in probe-based sections (narrower in 28 of 28, $p < 0.001$). In 3′ polyA sections, it narrowed from 3.59 to 2.08 (narrower in 7 of 7, $p = 0.016$). The MAD of the neighbourhood did not widen significantly, 0.67 against 0.76, wider in 18 of 28 ($p = 0.18$), and 0.65 against 0.72 in 3′ polyA sections, wider in 6 of 7 ($p = 0.12$). The LQR bins had little left to lose, since signal loss keeps each count with probability 0.01, while their intact neighbours moved towards zero as depth dropped.

**Larger bins.** On the uninjected condition at 12 UMIs per bin, the median share of bins without a mitochondrial molecule was 71.0% on 8 µm bins and 33.8%, 13.2% and 3.3% on 16, 32 and 64 µm bins in probe-based sections (n = 33). In 3′ polyA sections, the corresponding shares were 80.2%, 48.0%, 22.6% and 7.6% (n = 7). The median and the MAD of the mitochondrial fraction were both zero in 28, 7, 1 and 0 probe-based sections on the four bin sizes, and in 5, 3, 0 and 0 3′ polyA sections. The median share of empty bins was 4.07% on 8 µm bins and 0.20% on 64 µm bins in probe-based sections, and 6.00% and 0.35% in 3′ polyA sections.

Two further results on the section-wide tests on native bins follow.

**The false-positive rate against molecules per bin.** For the MAD threshold, the bin size needed to keep the false-positive rate level grew as sequencing depth dropped (**Supplementary Table S1**). On 8 µm bins, the rate at 12 UMIs per bin exceeded 1.25 times that at 100 in 27 of 35 sections, on 16 µm bins in 16, on 32 µm bins in 1 and on 64 µm bins in none. Bins that held about 100 molecules or more, namely 16 µm bins at 25 and 50 UMIs per bin and 32 µm bins at 12, had false-positive rates of 7.2%, 7.4% and 7.1%. These did not differ significantly from the 7.3% of 8 µm bins at 100 UMIs per bin ($p \geq 0.18$, n = 28). On 16 µm bins at 12 UMIs per bin and on 8 µm bins at 50, which hold about as many molecules, the rate did not differ significantly either: 9.5% against 9.4% in probe-based sections, higher in 19 of 33 ($p = 0.49$). Over 13 further depths from 3 to 200 UMIs per bin, the rate stayed within 1.25 times that at 100 UMIs per bin on every bin size at which a bin held 48 molecules or more in probe-based sections, and 80 or more in 3′ polyA sections (**Supplementary Fig. S9**).

**The fixed cutoff.** The fixed cutoff of 100 UMIs per 8 µm bin removed 57.3% of probe-based tissue at 100 UMIs per bin and 99.9% at 12 (**Supplementary Fig. S4**).

### S5. Scope of the region test

Because SpatialArtifacts finds low-count damage, it is evaluated here on signal loss, and its recall is read against what it removes from the uninjected boundary band. On 8 µm bins at 100 UMIs per bin it found 99.5% and 98.2% of the 256 and 64 µm-diameter signal-loss LQRs at the edge, while removing 4.9% of the boundary band on the uninjected condition and 1.7% of the section ($n = 28$). At the edge, it recalled more of these LQRs than SpotSweeper with 48 neighbours on the bin size with the highest median recall there. On 8 µm bins at 100 UMIs per bin, it recalled more in 24 of 28 probe-based sections for both the 64 and 256 µm-diameter LQRs ($p < 0.001$). On 16 µm bins with A&P at 12, it recalled more in 26 and 25 of 33 ($p = 0.0013$ and $0.0046$), and in 6 or 7 of 7 3′ polyA sections ($p \leq 0.13$). On the uninjected condition, it removed less of the boundary band than the MAD threshold at the bin size the procedure gives each depth. At 100 UMIs per bin, it removed 4.9% against 16.6% on 8 µm bins (lower in 28 of 28 probe-based sections); at 12, it removed 4.9% on 16 µm bins against 18.4% on 32 µm bins (lower in 33 of 33; $p < 0.001$ for both). It also removed less in 7 and 6 of 7 3′ polyA sections ($p = 0.016$ and $0.13$). Inside the tissue it found 99.7% of 256 µm LQRs, since it also flags low-count regions in the interior. Mitochondrial elevation leaves library size intact and thus lies outside what its criterion tests; accordingly, it found at most 11.5% of any mitochondrial LQR. This is the expected result rather than a failure.

The limit of SpatialArtifacts on 8 µm bins is sequencing depth. It still found 97.9% of 256 µm-diameter edge LQRs at 50 UMIs per bin and 92.2% at 25, but a median of 0.0% at 12, where it found less than 1% of them in 19 of 33 sections and at least half in the other 14 (**Supplementary Table S1**). On 16 µm bins with A&P it found 89.6% of them at 12 UMIs per bin, at least half in 25 of 33 sections, while removing 4.9% of the boundary band on the uninjected condition ($n = 33$). This is why **Figure 6** runs it on 16 µm bins below 100 UMIs per bin.

SpatialArtifacts flags a bin when its $\log_{10}(\text{library size} + 1)$ lies more than three scaled MADs below the median of the in-tissue bins. At 12 UMIs per bin this cutoff fell below zero on 8 µm bins in 21 of 40 sections, 17 of 33 probe-based and 4 of 7 3′ polyA, and these were exactly the 21 sections in which it removed nothing on the uninjected condition. On 16 µm bins it fell below zero in 8 of 40 sections, and the two counts agreed in 39 of 40; in the remaining section the cutoff was $-0.01$. An empty bin lies at $\log_{10}(0 + 1) = 0$, above such a cutoff, and nothing can then be flagged. Of the bins it removed on the uninjected condition, a median of about 45% lay in the boundary band.

The region step explains only part of the difference between SpatialArtifacts and the MAD threshold at the edge. To separate the two, the verdict of the MAD threshold on the same bins (8 µm at 100 UMIs per bin and 16 µm with A&P at 12) was passed through the region step of SpatialArtifacts 1.0.0 in place of its own cutoff. This was done on the uninjected and the six edge conditions of every section. The region step was copied from the package unchanged and, given its own cutoff, reproduced its verdicts bin for bin on the conditions checked. On 8 µm bins at 100 UMIs per bin, this modified test removed 5.3% of the uninjected section and 12.7% of its boundary band, against 7.3% and 16.6% for the MAD threshold alone (lower in 27 and 26 of 28 probe-based sections, $p < 0.001$). These shares were still higher than the 1.7% and 4.9% of SpatialArtifacts (higher in 28 of 28, $p < 0.001$). It recalled 99.6% and 99.7% of the 64 and 256 µm-diameter signal-loss LQRs at the edge, against 99.9% and 99.3% for the threshold alone ($p = 0.65$ and 1.0), but 46.4% of the 32 µm LQRs, against 100.0%, lower in 26 of 28 ($p < 0.001$). A 32 µm-diameter LQR covers about 800 $µm^2$, less than the 1,280 $µm^2$ a region needs. Because the MAD threshold also reads the mitochondrial fraction, the modified test recalled 99.6% and 99.8% of the 64 and 256 µm-diameter mitochondrial LQRs at the edge, against 3.1% and 1.4% for SpatialArtifacts. On 16 µm bins with A&P at 12 UMIs per bin, it removed 7.7% of the section and 14.3% of the boundary band, against 9.5% and 15.5% for the threshold on 16 µm bins (lower in 29 and 23 of 33, $p < 0.001$ and $p = 0.035$). These shares were again higher than the 1.6% and 4.9% of SpatialArtifacts (higher in 33 of 33, $p < 0.001$). It recalled 81.1% and 93.9% of the 64 and 256 µm-diameter signal-loss LQRs at the edge, against 80.7% and 93.4% for the threshold alone, higher in 24 and 31 of 33 ($p < 0.001$). In 3′ polyA sections it removed less of the boundary band than the threshold alone in 6 of 7 sections at 100 UMIs per bin and in 4 of 7 at 12 ($p = 0.13$ and 1.0), and more than SpatialArtifacts in 7 of 7 at both depths ($p = 0.016$). With the same region step, the remaining difference lies in the cutoff. SpatialArtifacts reads $\log_{10}$(library size + 1) alone, while the MAD threshold reads library size and genes detected on a $\log_2$ scale and the mitochondrial fraction as well.

### S6. The tissue boundary

At the tissue edge, the neighbourhood test recalled less than inside the tissue for every LQR type and diameter. At the bin size with the highest median recall inside the tissue, SpotSweeper recalled less at the edge in 20 to 27 of 28 probe-based sections at 100 UMIs per bin ($p \leq 0.036$) and in 25 to 31 of 33 at 12 ($p \leq 0.0046$), and in 4 to 7 of 7 3′ polyA sections. Averaged over the two LQR types, SpotSweeper on 64 µm bins with A&P recalled 41.6% of the 256 µm-diameter edge LQRs at 12 UMIs per bin, against 59.1% inside the tissue, less at the edge in 31 of 33 probe-based sections ($p < 0.001$). With A&P on 64 µm bins it still recalled more of the 256 µm-diameter edge LQRs than on 8 µm bins. It did so in 28 of 28 probe-based sections at 100 UMIs per bin for both LQR types, and in 33 and 32 of 33 at 12 for signal loss and mitochondrial elevation ($p < 0.001$). For each LQR type and diameter, the bin size with the highest median recall at the edge was either the same as inside the tissue or did not recall significantly more than it. The only exception was 64 µm signal-loss LQRs at 12 UMIs per bin, where 32 µm bins recalled more than 16 µm bins in 31 of 33 sections ($p < 0.001$).

At the edge, the false-positive rate changes as well, and only the uninjected boundary band reveals this. On the uninjected condition at 100 UMIs per bin, the MAD threshold on 8 µm bins removed 16.6% of the boundary band against 7.3% of the section, and on 64 µm bins with A&P 22.7% against 9.0% (n = 28). SpotSweeper removed 0.4% against 0.3% on 8 µm bins and 3.1% against 1.4% on 64 µm bins, and the fixed cutoff 64.8% against 57.3%. A filter that removes a fifth of the intact boundary will remove part of any edge LQR without having detected it. The MAD threshold on 64 µm bins therefore found a larger share of 256 µm-diameter signal-loss LQRs at the edge than inside the tissue, 79.0% against 72.1%. SpotSweeper on 64 µm bins, by contrast, found a smaller share, 34.7% against 53.9%, and 53.0% against 83.2% for mitochondrial elevation (n = 28). The SpotSweeper difference is likely geometric. A bin at the edge has in-tissue neighbours on one side only, and more of its neighbours straddle the edge and hold fewer molecules.

The A&P approach adds false positives of its own at the boundary, which rise with bin size. For the MAD threshold on the uninjected condition, the share of the boundary band removed was 1.37 times the share of the whole section on 8 µm bins, 2.35 on 16 µm bins, 2.72 on 32 µm bins and 2.91 on 64 µm bins (median over 127 probe-based runs). In 28 3′ polyA runs, it was 1.30 to 2.63 times. For SpotSweeper the ratio was 1.20 times on 8 µm bins and 2.30

times on 64 µm bins. Within a section, the ratio was higher on 64 µm bins than on 8 µm bins in 24 of 28 probe-based sections at 100 UMIs per bin and in 30 of 33 at 12 for the MAD threshold, and in 23 of 28 and 28 of 33 for SpotSweeper ($p < 0.001$). A large bin that straddles the boundary is partly background. It therefore reads as low-count and is removed, and projecting that verdict back removes the 8 µm bins of tissue inside it. Aggregation thus prevents the threshold’s false-positive rate from rising as sequencing depth drops, but raises it at the tissue edge.

Edge conditions are included in every run, so every comparison here is made within a section.

### S7. One section’s mitochondrial baseline hides mitochondrial damage from a section-wide test

Human kidney FFPE carries the highest mitochondrial fraction of the probe-based human sections. Before any injection, its per-bin median is 20.7%, with a 90th percentile of 46.5%, against 19.0% in human heart and 13.0% in six-cancer colorectal cancer, the next highest (**Supplementary Fig. S11**). Mouse kidney, at 5.5%, is the highest of the probe-based mouse sections. Proximal tubule cells are among the most mitochondria-rich cells of the body, which likely explains both, although we did not confirm the cellular basis histologically. Human prostate cancer is also FFPE and is the second shallowest section of the panel, at 67 UMIs per bin, yet its median is 1.9%. This suggests that neither fixation nor shallow sequencing alone raises the fraction.

Mitochondrial LQRs in human kidney FFPE stay below the threshold of the section-wide test even under the relative injection rule. The rule raises the section’s own baseline odds tenfold, which for its mean baseline of 23.1% sets a target of 75.0% (Methods). In the 64 µm condition at 100 UMIs per bin, the injected bins reached a median of 75.0%, but the section’s own spread put the threshold of 3 scaled MADs at 84.0% (median 20.6%, scaled MAD 21.1 percentage points), and no injected bin crossed it. In mouse kidney, by contrast, the same rule raised the injected bins to a median of 50.2%, above a threshold of 22.0%, and 99.6% of them crossed it. The MAD threshold on 8 µm bins therefore found 0.0%, 0.4% and 0.7% of 32, 64 and 256 µm-diameter mitochondrial LQRs in human kidney FFPE, against medians of 100.0%, 99.8% and 99.9% in the other 27 probe-based sections. In the same section, it found 99.8% to 100% of the signal-loss LQRs. SpotSweeper, which applies the same kind of threshold to each bin’s neighbourhood, found 0.0%, 6.9% and 0.5% on 64 µm bins with A&P, against 65.2%, 87.5% and 85.5% elsewhere.

Two consequences follow for a section like this one. First, a fixed cutoff of the kind in common use, which removes bins above 20% mitochondrial reads, would remove more than half of the section, since the section’s median already exceeds that value. Second, a threshold set from the section’s own spread cannot detect mitochondrial damage that stays below the top of that spread, however far the damage lies above the section’s mean. Leaving this section out changes no median recall over probe-based sections in the main text by more than 3.9 percentage points, and no median false-positive rate by more than 1.4. This holds for the MAD threshold and SpotSweeper at every bin size, LQR diameter, LQR type and depth.

### S8. The package default would change results only for the smallest damage

SpotSweeper flags a bin by comparing it with its nearest spatial neighbours. Its authors derive 36 neighbours as the third-order neighbourhood of a hexagonal grid and 48 for a square one (main text references 10 and 14). Because Visium HD is square at every bin width, every arm in the main text uses 48, and the widened arms are matched to it in turn: 192, 768 and 3072 neighbours on the 8 µm grid cover the same area as 48 neighbours on 16, 32 and 64 µm bins.

Because the package ships 36 as its default, an analyst who does not set the number of neighbours applies the hexagonal value to a square grid. The default was therefore run as its own arm on the native 8 µm grid, identical to the main arm in every other respect. **Supplementary Table S7** compares the two.

The two counts differ by one ring of neighbours, an area about 56 µm wide against one about 48 µm wide. That ring matters only for damage small enough that the larger area reaches past the damage. Falling back to the default lowered recall of 32 µm-diameter LQRs by 9.8 to 14.8 percentage points at 100 UMIs per bin, changed recall of 64 µm LQRs by at most 1.5 points, and changed recall of 256 and 512 µm LQRs by at most 0.1 points. For 32 µm-diameter signal-loss LQRs, 36 neighbours recalled less than 48 in 28 of 28 probe-based sections at 100 UMIs per bin and 33 of 33 at 12 ($p < 0.001$), and in 7 of 7 3′ polyA sections at both depths ($p = 0.016$). For 32 µm-diameter mitochondrial LQRs, they recalled less in 22 of 28 probe-based sections at 100 UMIs per bin ($p = 0.0037$). The difference was not significant at 12 (less in 20 of the 31 sections that differed, $p = 0.15$) or in 3′ polyA sections (less in 5 and 3 of 7, $p = 0.45$ and 1.0). The share of non-LQR tissue removed was 0.3% either way at 100 UMIs per bin and 0.2% at 12 (n = 28 and 33). Every claim in the main text about medium and large damage therefore holds at either count. The one claim that the choice does affect, that a neighbourhood test finds small damage but not large damage, is, if anything, made harder to support by the larger neighbourhood we used.

### S9. The same tissue type prepared more than one way

Several tissue types appear in the panel more than once, under different chemistries, preparations, slides or laboratories. These sections make it possible to ask whether a result depends on the probe set or the preparation rather than on the measurement geometry. No pair differs in only one respect. Every pair compares different specimens, from different animals or patients, and most pairs also differ in more than one property of the preparation. Each contrast must therefore be read against all of the differences listed. The two probe-based tonsil sections are both fresh-frozen tonsils with reactive follicular hyperplasia from the same supplier, run on different slides. The dataset pages do not state whether they come from one donor, so they may not be independent. **Supplementary Table S9** lists the pairs.

The bin size at which detection peaks is a property of LQR diameter rather than of preparation. For 256 µm-diameter LQRs the optimum was 64 µm in all 30 sections, and for 64 µm LQRs 32 µm in 29, the exception being human lung cancer fixed frozen at 16 µm. For 32 µm LQRs the optimum was 16 µm in all but the two probe-based tonsil sections, at 32 and 64 µm. The dependence of the native threshold on sequencing depth differs more within a tissue than the optimum does. In mouse brain the false-positive rate rose about sixfold in the three probe-based sections, from between 5.9% and 6.6% at 100 UMIs per bin to between 33.9% and 39.5% at 12, but only from 4.9% to 5.7% in the 3′ polyA section. In human tonsil the false-positive rate fell in all three sections, whatever the chemistry, from between 36.6% and 56.2% at 100 UMIs per bin to between 12.9% and 19.1% at 12.

### S10. Which sections the panel holds

Two considerations determine the panel: what a section must contribute for the claim to be tested, and what makes two sections comparable at all.

The claim concerns the interaction between bin size, sequencing depth and what a QC test compares a bin with. The panel therefore has to vary the tissue while holding that geometry fixed. Human and mouse are both present. The panel spans solid organs (pancreas, kidney, lung, ovary), epithelial tissue with pronounced architecture (colon, small intestine), lymphoid tissue (tonsil, lymph node) and muscle (heart). It also includes tumours of seven types (colorectal, prostate, lung, breast, ovarian and bladder cancer, and lymphoma), a neural tissue with high transcriptional diversity (brain) and a developmental sample with no stable cell-type composition (embryo). Each places different demands on any statistic computed per bin. Kidney and lung appear in both species. Sections are treated as replicates, between-section spread is reported throughout, and a result is called general only where it holds in both chemistries.

Thirty-one sections are human and mouse Visium HD datasets that are listed on the 10x Genomics dataset pages and served by its download server under a name we could resolve. A first search tried only names of the form Visium_HD_{Species}_{Tissue}, with the 11mm_ and 3prime_ prefixes, and found 21. Eight more are published under names that carry the preparation (_Fresh_Frozen, _Fixed_Frozen, _FFPE) or the 6p5mm_ prefix, and two more, a breast cancer FFPE and an ovarian cancer fresh-frozen section, were found by searching the dataset pages directly. A reduced-depth release of the ovarian cancer section is the same library sequenced to a lower depth and is not used. Datasets of other species (Arabidopsis, soybean, zebrafish) and a human and mouse xenograft are outside the panel. Two further human lung cancer datasets on the pages, one stained by immunofluorescence and one made after Xenium, were not found on the download server under the names we tried.

Nine sections come from two published studies. Four are the colorectal tumour and normal sections of Oliveira et al. (main text reference 3), the P1 and P5 tumours and the P3 and P5 normal tissue, of which the two P5 sections come from one patient. Their P2 tumour is the same library as the 10x human colon cancer section already in the panel, with the same number of reads, and is not counted twice. Five are FFPE tumour sections of a six-cancer platform comparison (main text reference 21), from bladder, colorectal and lung cancer, lymphoma and ovarian cancer, produced by an independent laboratory. Among the other public Visium HD data we found, a healthy human liver study offers one section with whole-capture-area matrices in another format and others held processed tables only; these are therefore not included. **Supplementary Table S10** gives the source and licence of every section.

Comparability is the second constraint, and it determines how the panel is reported rather than what it leaves out. The 40 sections do not form a single population. Seven use 3′ polyA capture and detect 33,696 genes in mouse and 38,606 in human. The other 33 are probe-based and detect 18,085 to 19,070, because the probe panel decides which genes can be counted at all. Because the mitochondrial fraction in particular is not the same quantity across that divide, a mitochondrial baseline describes a chemistry rather than the platform. Capture area differs as well, with four sections on the 11 mm slide and 36 on the 6.5 mm slide, and so do preparation, the version of the probe panel and the Space Ranger version, of which there are five (**Supplementary Table S8**).

Chemistry is therefore reported as a stratum and never averaged over. The tissues that appear under more than one preparation are compared directly in S9.
