## Supplementary Tables S1-S11 for "How should sub-cellular spatial transcriptomics be quality controlled? A guideline from a benchmark with injected damage"

Eleven tables accompany the text, numbered in the order in which the main text first cites them. Table S1 is provided as a separate file; the others follow below.

**Table S1.** Section-level tests within each chemistry. For each chemistry, the table gives, in separate blocks, the best bin size per section of the neighbourhood and section-wide tests, the recall of the region test, and the false-positive rate of each test and bin size at each sequencing depth. Each block includes its own paired comparisons. $P$ values are from the exact two-sided sign test, except for the number of sections that recalled at least half of the LQRs, which is compared with the exact McNemar test. It is provided as a separate text file, tableS1.txt.

**Table S2.** Bin size (µm) at which median recall over sections is highest, by chemistry, test, LQR type, LQR diameter and sequencing depth. Probe-based sections, n = 28 at 100 UMIs per bin and 33 at the other depths; 3′ polyA sections, n = 7. SpatialArtifacts accepts only 8 and 16 µm bins and, as it tests library size alone, is shown for signal loss only.

| | | | | UMIs per bin | | | |
|---|---|---|---|---|---|---|---|
| **Chemistry** | **Test** | **LQR type** | **LQR diameter** | **100** | **50** | **25** | **12** |
| Probe-based | Neighbourhood (SpotSweeper) | signal loss | 32 µm | 8 | 8 | 16 | 16 |
| | | | 64 µm | 16 | 16 | 16 | 16 |
| | | | 256 µm | 64 | 64 | 64 | 64 |
| | | mito. elevation | 32 µm | 16 | 16 | 32 | 32 |
| | | | 64 µm | 32 | 32 | 32 | 64 |
| | | | 256 µm | 64 | 64 | 64 | 64 |
| | Section-wide (MAD) | signal loss | 32 µm | 8 | 8 | 8 | 8 |
| | | | 64 µm | 8 | 8 | 8 | 8 |
| | | | 256 µm | 8 | 8 | 8 | 16 |
| | | mito. elevation | 32 µm | 8 | 8 | 8 | 8 |
| | | | 64 µm | 8 | 8 | 8 | 16 |
| | | | 256 µm | 8 | 16 | 32 | 32 |
| | Region (SpatialArtifacts) | signal loss | 32 µm | 16 | 16 | 16 | 16 |
| | | | 64 µm | 8 | 8 | 8 | 16 |
| | | | 256 µm | 8 | 8 | 16 | 16 |

| | | | | **UMIs per bin** | | | |
|---|---|---|---|---|---|---|---|
| **Chemistry** | **Test** | **LQR type** | **LQR diameter** | **100** | **50** | **25** | **12** |
| 3′ polyA | Neighbourhood (SpotSweeper) | signal loss | 32 µm | 8 | 8 | 8 | 16 |
| | | | 64 µm | 16 | 16 | 16 | 16 |
| | | | 256 µm | 64 | 64 | 64 | 64 |
| | | mito. elevation | 32 µm | 16 | 32 | 32 | 32 |
| | | | 64 µm | 32 | 64 | 64 | 64 |
| | | | 256 µm | 64 | 64 | 64 | 64 |
| | Section-wide (MAD) | signal loss | 32 µm | 8 | 8 | 8 | 8 |
| | | | 64 µm | 8 | 8 | 8 | 8 |
| | | | 256 µm | 8 | 8 | 8 | 16 |
| | | mito. elevation | 32 µm | 8 | 8 | 8 | 16 |
| | | | 64 µm | 8 | 8 | 32 | 16 |
| | | | 256 µm | 16 | 16 | 32 | 32 |
| | Region (SpatialArtifacts) | signal loss | 32 µm | 16 | 16 | 16 | 16 |
| | | | 64 µm | 8 | 8 | 8 | 16 |
| | | | 256 µm | 8 | 8 | 16 | 16 |

**Table S3.** Recall (%) of 512 µm-diameter LQRs by SpotSweeper with A&P on 64 and 128 µm bins, at sequencing depths of 100 and 12 UMIs per bin. Values are medians over the sections that hold these LQRs and were run with both settings. Higher on 128 µm, number of sections in which 128 µm bins recalled more; $p$, exact two-sided sign test.

| | | | Median recall (%) | | | |
| --- | --- | --- | --- | --- | --- | --- |
| **Chemistry** | **LQR type** | **UMIs/bin** | **64 µm bins** | **128 µm bins** | **Higher on 128 µm** | ***p*** |
| Probe-based | signal loss | 100 | 4.5 | 59.7 | 27 of 27 | < 0.001 |
| | | 12 | 4.4 | 51.7 | 32 of 32 | < 0.001 |
| | mito. elevation | 100 | 5.6 | 80.0 | 26 of 27, 1 tie | < 0.001 |
| | | 12 | 3.4 | 84.3 | 31 of 32 | < 0.001 |
| 3′ polyA | signal loss | 100 | 5.2 | 54.1 | 6 of 6 | 0.031 |
| | | 12 | 4.5 | 44.6 | 6 of 6 | 0.031 |
| | mito. elevation | 100 | 6.1 | 86.5 | 6 of 6 | 0.031 |
| | | 12 | 2.9 | 75.4 | 6 of 6 | 0.031 |

**Table S4.** Recall (%) of SpotSweeper on native 8 µm bins with 48 neighbours, with A&P on 16 to 64 µm bins, and on 8 µm bins with 192, 768 and 3072 neighbours. The three widened neighbourhoods cover the same areas as 48 neighbours on 16, 32 and 64 µm bins, respectively. Values are medians over probe-based sections (n = 28 at 100 UMIs per bin and 33 at 12).

| | | | **48 neighbours, on bins of** | | | | **8 µm bins, with neighbours** | | |
|---|---|---|---|---|---|---|---|---|---|
| **LQR diameter** | **UMIs/bin** | **LQR type** | **8 µm** | **16 µm** | **32 µm** | **64 µm** | **192** | **768** | **3072** |
| 32 µm | 100 | signal loss | 59.8 | 41.4 | 8.3 | 0.9 | 84.5 | 83.8 | 80.2 |
| | | mito. elevation | 72.3 | 84.0 | 82.3 | 63.0 | 85.1 | 84.5 | 82.6 |
| | 12 | signal loss | 19.1 | 33.5 | 8.3 | 0.0 | 41.8 | 40.9 | 37.2 |
| | | mito. elevation | 6.2 | 46.8 | 64.3 | 51.1 | 5.5 | 1.5 | 1.5 |
| 64 µm | 100 | signal loss | 5.8 | 52.6 | 40.2 | 11.7 | 57.6 | 81.4 | 78.3 |
| | | mito. elevation | 6.6 | 68.6 | 86.7 | 83.6 | 71.9 | 81.1 | 84.3 |
| | 12 | signal loss | 0.2 | 36.1 | 35.9 | 9.4 | 8.5 | 29.0 | 32.5 |
| | | mito. elevation | 1.1 | 27.8 | 78.0 | 81.8 | 4.7 | 4.9 | 0.7 |
| 256 µm | 100 | signal loss | 0.3 | 1.5 | 4.3 | 53.9 | 0.4 | 1.5 | 30.9 |
| | | mito. elevation | 0.4 | 0.4 | 4.2 | 83.2 | 0.7 | 4.7 | 69.5 |
| | 12 | signal loss | 0.0 | 0.2 | 3.1 | 45.8 | 0.0 | 0.0 | 1.5 |
| | | mito. elevation | 0.3 | 0.3 | 1.1 | 72.4 | 0.4 | 1.1 | 6.1 |

**Table S5.** Recall and false-positive rate of each setting of the QC procedure (**Figure 6**), by damage diameter and sequencing depth. Values are medians over probe-based sections; Uninjected tissue removed, the false-positive rate; Sections, number of sections. The 512 µm-diameter LQRs were placed only on the sections large enough to hold them. The “also SpatialArtifacts” rows give SpatialArtifacts on its own; the “either test flags the bin” rows give the bins removed when SpatialArtifacts is added to SpotSweeper.

| | | | Median recall | | | |
| --- | --- | --- | --- | --- | --- | --- |
| **Damage diameter** | **UMIs/bin** | **Setting** | **Signal loss** | **Mito. elevation** | **Uninjected tissue removed** | **Sections** |
| < 45 µm (32 µm LQRs) | ≥ 100 | 8 µm bins, 192 neighbours | 84.5% | 85.1% | 0.5% | 28 |
| | 12 | 16 µm bins + A&P, 48 neighbours | 33.5% | 46.8% | 0.4% | 33 |
| 45–130 µm (64 µm LQRs) | ≥ 100 | 8 µm bins, 768 neighbours | 81.4% | 81.1% | 0.7% | 28 |
| | ≥ 100 | also SpatialArtifacts, 8 µm bins | 98.5% | 0.4% | 1.7% | 28 |
| | ≥ 100 | either test flags the bin | 99.5% | 81.9% | 3.0% | 28 |
| | 12 | 32 µm bins + A&P, 48 neighbours | 35.9% | 78.0% | 0.8% | 33 |
| | 12 | also SpatialArtifacts, 16 µm bins + A&P | 67.2% | 0.6% | 1.6% | 33 |
| | 12 | either test flags the bin | 70.8% | 81.5% | 2.8% | 33 |
| 130–360 µm (256 µm LQRs) | ≥ 100 | 64 µm bins + A&P, 48 neighbours | 53.9% | 83.2% | 1.4% | 28 |
| | ≥ 100 | also SpatialArtifacts, 8 µm bins | 99.7% | 0.5% | 1.7% | 28 |
| | ≥ 100 | either test flags the bin | 99.7% | 83.4% | 3.2% | 28 |
| | 12 | 64 µm bins + A&P, 48 neighbours | 45.8% | 72.4% | 1.0% | 33 |
| | 12 | also SpatialArtifacts, 16 µm bins + A&P | 91.0% | 0.8% | 1.6% | 33 |
| | 12 | either test flags the bin | 92.1% | 74.5% | 2.9% | 33 |
| > 360 µm (512 µm LQRs) | ≥ 100 | 128 µm bins + A&P, 48 neighbours | 59.7% | 80.0% | 2.1% | 27 |
| | ≥ 100 | also SpatialArtifacts, 8 µm bins | 99.2% | 0.2% | 2.1% | 27 |
| | ≥ 100 | either test flags the bin | 99.6% | 81.8% | 3.9% | 27 |

| **Damage diameter** | **UMIs/bin** | **Setting** | **Median recall** | | **Uninjected tissue removed** | **Sections** |
|---|---|---|---|---|---|---|
| | | | **Signal loss** | **Mito. elevation** | | |
| | 12 | 128 µm bins + A&P, 48 neighbours | 51.7% | 84.3% | 1.5% | 32 |
| | 12 | also SpatialArtifacts, 16 µm bins + A&P | 93.9% | 0.3% | 1.7% | 32 |
| | 12 | either test flags the bin | 95.2% | 88.9% | 3.1% | 32 |

**Table S6.** Agreement between the clusterings of one section at 100 and 12 UMIs per bin under the settings of the QC procedure (**Figure 6**). Three references are given: no filter, the MAD threshold on native 8 µm bins at both sequencing depths, and the threshold with A&P on 64 µm bins at both depths. Each depth is filtered with the setting that the procedure assigns to it; for damage 45 µm in diameter or larger, the bins flagged by either test are removed. n, number of sections; the 128 µm bins of the setting for damage > 360 µm were run on 33 of the 35 sections. ARI, median adjusted Rand index between the two clusterings; Change from no filter, median of the difference within each section. Each comparison column gives the number of sections in which the ARI was lower or higher than the reference, and the exact two-sided sign test $p$ in parentheses. A&P, aggregation and projection; MAD, median absolute deviation; nb., neighbours.

| Chemistry | Setting | 100 UMIs/bin | 12 UMIs/bin | n | ARI | Change from no filter | Lower than no filter | Higher than MAD, native bins | Lower than MAD, 64 µm |
|---|---|---|---|---|---|---|---|---|---|
| Probe-based | No filter | – | – | 28 | 0.202 | – | – | 23 of 28 (< 0.001) | 9 of 28 (0.087) |
| | MAD, native bins, at both depths | MAD, 8 µm | MAD, 8 µm | 28 | 0.076 | −0.090 | 23 of 28 (< 0.001) | – | 23 of 28 (< 0.001) |
| | MAD, 64 µm, at both depths | MAD + A&P, 64 µm | MAD + A&P, 64 µm | 28 | 0.176 | −0.012 | 19 of 28 (0.087) | 23 of 28 (< 0.001) | – |
| | Section-wide test | MAD, 8 µm | MAD + A&P, 32 µm | 28 | 0.158 | −0.013 | 18 of 28 (0.18) | 22 of 28 (0.0037) | 15 of 28 (0.85) |
| | Damage < 45 µm | SpotSweeper, 8 µm, 192 nb. | SpotSweeper + A&P, 16 µm | 28 | 0.207 | +0.009 | 11 of 28 (0.34) | 24 of 28 (< 0.001) | 13 of 28 (0.85) |
| | Damage 45–130 µm | SpotSweeper, 8 µm, 768 nb.; SpatialArtifacts, 8 µm | SpotSweeper + A&P, 32 µm; SpatialArtifacts + A&P, 16 µm | 28 | 0.188 | −0.009 | 18 of 28 (0.18) | 24 of 28 (< 0.001) | 12 of 28 (0.57) |
| | Damage 130–360 µm | SpotSweeper + A&P, 64 µm; SpatialArtifacts, 8 µm | SpotSweeper + A&P, 64 µm; SpatialArtifacts + A&P, 16 µm | 28 | 0.194 | −0.024 | 21 of 28 (0.013) | 25 of 28 (< 0.001) | 14 of 28 (1.0) |
| | Damage > 360 µm | SpotSweeper + A&P, 128 µm; SpatialArtifacts, 8 µm | SpotSweeper + A&P, 128 µm; SpatialArtifacts + A&P, 16 µm | 27 | 0.210 | −0.003 | 14 of 27 (1.0) | 25 of 27 (< 0.001) | 8 of 27 (0.052) |
| 3′ polyA | No filter | – | – | 7 | 0.171 | – | – | 5 of 7 (0.45) | 3 of 7 (1.0) |
| | MAD, native bins, at both depths | MAD, 8 µm | MAD, 8 µm | 7 | 0.063 | −0.060 | 5 of 7 (0.45) | – | 6 of 7 (0.13) |
| | MAD, 64 µm, at both depths | MAD + A&P, 64 µm | MAD + A&P, 64 µm | 7 | 0.121 | −0.050 | 4 of 7 (1.0) | 6 of 7 (0.13) | – |

| Chemistry | Setting | 100 UMIs/bin | 12 UMIs/bin | n | ARI | Change from no filter | Lower than no filter | Higher than MAD, native bins | Lower than MAD, 64 µm |
| --- | --- | --- | --- | --- | --- | --- | --- | --- | --- |
| | Section-wide test | MAD, 8 µm | MAD + A&P, 32 µm | 7 | 0.149 | −0.009 | 4 of 7 (1.0) | 6 of 7 (0.13) | 5 of 7 (0.45) |
| | Damage < 45 µm | SpotSweeper, 8 µm, 192 nb. | SpotSweeper + A&P, 16 µm | 7 | 0.167 | −0.007 | 4 of 7 (1.0) | 6 of 7 (0.13) | 4 of 7 (1.0) |
| | Damage 45–130 µm | SpotSweeper, 8 µm, 768 nb.; SpatialArtifacts, 8 µm | SpotSweeper + A&P, 32 µm; SpatialArtifacts + A&P, 16 µm | 7 | 0.163 | +0.038 | 1 of 7 (0.13) | 6 of 7 (0.13) | 1 of 7 (0.13) |
| | Damage 130–360 µm | SpotSweeper + A&P, 64 µm; SpatialArtifacts, 8 µm | SpotSweeper + A&P, 64 µm; SpatialArtifacts + A&P, 16 µm | 7 | 0.145 | +0.017 | 2 of 7 (0.45) | 5 of 7 (0.45) | 2 of 7 (0.45) |
| | Damage > 360 µm | SpotSweeper + A&P, 128 µm; SpatialArtifacts, 8 µm | SpotSweeper + A&P, 128 µm; SpatialArtifacts + A&P, 16 µm | 6 | 0.175 | +0.032 | 2 of 6 (0.69) | 5 of 6 (0.22) | 3 of 6 (1.0) |

**Table S7.** Recall (%) of SpotSweeper on native 8 µm bins with 48 neighbours and with the package default of 36. Values are medians over sections. High, a sequencing depth of 100 UMIs per bin; low, 12. Difference, 36 minus 48 neighbours, in percentage points; a signed 0.0 marks a difference that rounds to zero. The 512 µm rows come from the two sections on which the default was also run with those LQRs.

| Chemistry | LQR type | LQR diameter | Depth | 48 neighbours, used here | 36 neighbours, package default | Difference | Sections |
|---|---|---|---|---|---|---|---|
| Probe-based | signal loss | 32 µm | high | 59.8 | 46.8 | -13.0 | 28 |
| | | | low | 19.1 | 7.1 | -12.0 | 33 |
| | | 64 µm | high | 5.8 | 5.6 | -0.2 | 28 |
| | | | low | 0.2 | 0.3 | +0.1 | 33 |
| | | 256 µm | high | 0.3 | 0.3 | +0.0 | 28 |
| | | | low | 0.0 | 0.0 | +0.0 | 33 |
| | | 512 µm | high | 0.1 | 0.1 | -0.0 | 2 |
| | | | low | 0.0 | 0.0 | +0.0 | 2 |
| | mito. elevation | 32 µm | high | 72.3 | 59.9 | -12.3 | 28 |
| | | | low | 6.2 | 4.3 | -1.8 | 33 |
| | | 64 µm | high | 6.6 | 6.0 | -0.6 | 28 |
| | | | low | 1.1 | 0.9 | -0.2 | 33 |
| | | 256 µm | high | 0.4 | 0.4 | -0.0 | 28 |
| | | | low | 0.3 | 0.3 | +0.0 | 33 |
| | | 512 µm | high | 0.2 | 0.2 | -0.0 | 2 |
| | | | low | 0.3 | 0.3 | +0.0 | 2 |
| 3′ polyA | signal loss | 32 µm | high | 64.9 | 50.2 | -14.8 | 7 |
| | | | low | 17.2 | 6.8 | -10.5 | 7 |
| | | 64 µm | high | 6.6 | 6.5 | -0.1 | 7 |
| | | | low | 0.3 | 0.5 | +0.2 | 7 |
| | | 256 µm | high | 0.3 | 0.3 | -0.0 | 7 |
| | | | low | 0.0 | 0.0 | +0.0 | 7 |
| | mito. elevation | 32 µm | high | 69.5 | 59.7 | -9.8 | 7 |
| | | | low | 4.6 | 3.1 | -1.5 | 7 |
| | | 64 µm | high | 10.5 | 9.1 | -1.5 | 7 |
| | | | low | 0.8 | 0.8 | +0.0 | 7 |

| Chemistry | LQR type | LQR diameter | Depth | 48 neighbours, used here | 36 neighbours, package default | Difference | Sections |
| --- | --- | --- | --- | --- | --- | --- | --- |
| | | 256 μm | high | 0.5 | 0.5 | -0.1 | 7 |
| | | | low | 0.2 | 0.3 | +0.0 | 7 |

**Table S8.** Benchmark panel. Slide, side length of the capture area. Native UMIs/bin and the mitochondrial (Mito.) baseline are means over in-tissue 8 µm bins before thinning.

| Chemistry | Section | Species | Preparation | Slide | Space Ranger | In-tissue 8 µm bins | Native UMIs/bin | Mito. baseline |
|---|---|---|---|---|---|---|---|---|
| Probe-based | Human Pancreas | human | not stated | 11 mm | 4.1.0 | 1,251,573 | 1,885 | 0.8% |
| | Human Ovarian Cancer | human | fresh frozen | 6.5 mm | 4.0.1 | 445,751 | 1,810 | 7.7% |
| | Mouse Brain | mouse | fresh frozen | 6.5 mm | 3.1.1 | 453,820 | 1,032 | 4.8% |
| | Mouse Embryo | mouse | not stated | 11 mm | 4.1.0 | 875,109 | 865 | 2.1% |
| | Human Breast Cancer | human | fresh frozen | 6.5 mm | 3.1.1 | 472,859 | 773 | 5.0% |
| | Mouse Embryo | mouse | FFPE | 6.5 mm | 4.0.1 | 344,024 | 717 | 2.8% |
| | Mouse Lung | mouse | fresh frozen | 6.5 mm | 3.1.1 | 576,389 | 642 | 0.7% |
| | Human Colon Cancer | human | fresh frozen | 11 mm | 4.1.0 | 1,720,912 | 622 | 2.2% |
| | Human Pancreas | human | FFPE | 6.5 mm | 4.0.1 | 421,485 | 557 | 2.9% |
| | Human Tonsil | human | fresh frozen | 6.5 mm | 3.1.1 | 701,631 | 545 | 0.8% |
| | Human Colon Cancer | human | FFPE | 6.5 mm | 4.0.1 | 516,880 | 523 | 5.4% |
| | Mouse Kidney | mouse | FFPE | 6.5 mm | 4.0.1 | 502,009 | 468 | 9.2% |
| | Human Colon Cancer P5 [3] | human | FFPE | 6.5 mm | 3.0.0 | 541,968 | 441 | 11.4% |
| | Human Breast Cancer | human | not stated | 11 mm | 4.1.0 | 1,466,755 | 405 | 3.8% |
| | Mouse Small Intestine | mouse | FFPE | 6.5 mm | 4.0.1 | 351,821 | 394 | 2.7% |
| | Human Lung Cancer | human | FFPE | 6.5 mm | 3.0.0 | 605,471 | 391 | 6.4% |
| | Mouse Brain | mouse | fixed frozen | 6.5 mm | 3.1.1 | 435,605 | 318 | 5.5% |
| | Human Colon Normal P5 [3] | human | FFPE | 6.5 mm | 3.0.0 | 435,773 | 298 | 11.9% |
| | Human Tonsil, immunofluorescence | human | fresh frozen | 6.5 mm | 3.1.1 | 679,294 | 296 | 0.4% |
| | Human Lung Cancer | human | fixed frozen | 6.5 mm | 3.1.1 | 617,107 | 268 | 1.1% |
| | Six-cancer Lymphoma [21] | human | FFPE | 6.5 mm | 3.0.0 | 682,273 | 257 | 2.9% |
| | Six-cancer Ovarian Cancer [21] | human | FFPE | 6.5 mm | 3.0.0 | 532,971 | 242 | 3.7% |

| Chemistry | Section | Species | Preparation | Slide | Space Ranger | In-tissue 8 µm bins | Native UMIs/bin | Mito. baseline |
| --- | --- | --- | --- | --- | --- | --- | --- | --- |
| | Mouse Brain | mouse | FFPE | 6.5 mm | 4.0.1 | 393,543 | 226 | 6.1% |
| | Six-cancer Bladder Cancer [21] | human | FFPE | 6.5 mm | 3.0.0 | 297,675 | 217 | 12.8% |
| | Human Colon Cancer P1 [3] | human | FFPE | 6.5 mm | 3.0.0 | 507,684 | 207 | 11.7% |
| | Six-cancer Colorectal Cancer [21] | human | FFPE | 6.5 mm | 3.0.0 | 538,255 | 196 | 14.0% |
| | Human Colon Normal P3 [3] | human | FFPE | 6.5 mm | 3.0.0 | 487,552 | 177 | 4.7% |
| | Human Kidney | human | FFPE | 6.5 mm | 4.0.1 | 666,695 | 114 | 23.1% |
| | Human Breast Cancer | human | FFPE | 6.5 mm | 3.1.2 | 663,857 | 97 | 2.4% |
| | Human Lymph Node | human | FFPE | 6.5 mm | 4.0.1 | 351,076 | 74 | 4.2% |
| | Human Heart | human | FFPE | 6.5 mm | 4.1.0 | 666,027 | 68 | 20.1% |
| | Human Prostate Cancer | human | FFPE | 6.5 mm | 4.0.1 | 552,642 | 67 | 2.8% |
| | Six-cancer Lung Cancer [21] | human | FFPE | 6.5 mm | 3.0.0 | 628,531 | 52 | 2.6% |
| 3′ polyA | Mouse Kidney | mouse | fresh frozen | 6.5 mm | 4.0.1 | 423,482 | 329 | 10.3% |
| | Mouse Ovary | mouse | fresh frozen | 6.5 mm | 4.1.0 | 29,140 | 304 | 2.8% |
| | Mouse Embryo | mouse | fresh frozen | 6.5 mm | 4.0.1 | 543,180 | 287 | 2.2% |
| | Human Tonsil | human | fresh frozen | 6.5 mm | 4.1.0 | 546,365 | 214 | 1.0% |
| | Mouse Brain | mouse | fresh frozen | 6.5 mm | 4.0.1 | 376,419 | 201 | 16.1% |
| | Human Lymph Node | human | fresh frozen | 6.5 mm | 4.1.0 | 401,388 | 175 | 1.2% |
| | Human Ovarian Cancer | human | fresh frozen | 6.5 mm | 4.0.1 | 451,466 | 156 | 2.1% |

**Table S9.** Tissues that appear in the panel under more than one preparation. Optimum, bin size at which SpotSweeper’s recall, averaged over the two LQR types and the sequencing depths, is highest; values for each LQR type are in **Supplementary Table S1**. The last column is the false-positive rate of the MAD threshold on 8 μm bins; where native depth is below 100 UMIs per bin, the rate at 50 is given instead. Preparation and Space Ranger version are as in **Supplementary Table S8**.

| Tissue | Section | Chemistry, preparation | Space Ranger | Optimum bin for 32 / 64 / 256 μm-diameter LQRs (μm) | MAD false-positive rate on 8 μm bins, 100 → 12 UMIs/bin |
|---|---|---|---|---|---|
| Mouse brain | Mouse Brain | probe, FFPE | 4.0.1 | 16 / 32 / 64 | 6.6% → 39.5% |
| | Mouse Brain | probe, fresh frozen | 3.1.1 | 16 / 32 / 64 | 5.9% → 33.9% |
| | Mouse Brain | probe, fixed frozen | 3.1.1 | 16 / 32 / 64 | 6.3% → 38.0% |
| | Mouse Brain | 3′ polyA, fresh frozen | 4.0.1 | 16 / 32 / 64 | 4.9% → 5.7% |
| Human tonsil | Human Tonsil | probe, fresh frozen | 3.1.1 | 32 / 32 / 64 | 55.8% → 19.1% |
| | Human Tonsil, immunofluorescence | probe, fresh frozen | 3.1.1 | 64 / 32 / 64 | 36.6% → 12.9% |
| | Human Tonsil | 3′ polyA, fresh frozen | 4.1.0 | 16 / 32 / 64 | 56.2% → 15.4% |
| Human lung cancer | Human Lung Cancer | probe, FFPE | 3.0.0 | 16 / 32 / 64 | 5.0% → 53.7% |
| | Human Lung Cancer | probe, fixed frozen | 3.1.1 | 16 / 16 / 64 | 15.0% → 17.8% |
| | Six-cancer Lung Cancer | probe, FFPE | 3.0.0 | 16 / 32 / 64 | no 100 level; 7.6% at 50 → 27.9% |
| Human lymph node | Human Lymph Node | probe, FFPE | 4.0.1 | 16 / 32 / 64 | no 100 level; 60.1% at 50 → 55.5% |
| | Human Lymph Node | 3′ polyA, fresh frozen | 4.1.0 | 16 / 32 / 64 | 10.6% → 18.9% |
| Human ovarian cancer | Human Ovarian Cancer | probe, fresh frozen | 4.0.1 | 16 / 32 / 64 | 9.1% → 15.0% |
| | Human Ovarian Cancer | 3′ polyA, fresh frozen | 4.0.1 | 16 / 32 / 64 | 10.6% → 26.7% |
| | Six-cancer Ovarian Cancer | probe, FFPE | 3.0.0 | 16 / 32 / 64 | 11.1% → 35.1% |
| Mouse kidney | Mouse Kidney | probe, FFPE | 4.0.1 | 16 / 32 / 64 | 13.9% → 24.8% |
| | Mouse Kidney | 3′ polyA, fresh frozen | 4.0.1 | 16 / 32 / 64 | 6.3% → 8.9% |
| Mouse embryo | Mouse Embryo | probe, FFPE | 4.0.1 | 16 / 32 / 64 | 8.9% → 33.2% |
| | Mouse Embryo, 11 mm | probe, not stated | 4.1.0 | 16 / 32 / 64 | 6.8% → 26.8% |
| | Mouse Embryo | 3′ polyA, fresh frozen | 4.0.1 | 16 / 32 / 64 | 6.9% → 24.9% |
| Human pancreas | Human Pancreas | probe, FFPE | 4.0.1 | 16 / 32 / 64 | 20.6% → 39.5% |
| | Human Pancreas, 11 mm | probe, not stated | 4.1.0 | 16 / 32 / 64 | 12.2% → 14.7% |
| Human colon cancer | Human Colon Cancer | probe, FFPE | 4.0.1 | 16 / 32 / 64 | 5.9% → 45.5% |

| Tissue | Section | Chemistry, preparation | Space Ranger | Optimum bin for 32 / 64 / 256 μm-diameter LQRs (μm) | MAD false-positive rate on 8 μm bins, 100 → 12 UMIs/bin |
| --- | --- | --- | --- | --- | --- |
| | Human Colon Cancer, 11 mm | probe, fresh frozen | 4.1.0 | 16 / 32 / 64 | 5.1% → 28.9% |
| | Human Colon Cancer P1 | probe, FFPE | 3.0.0 | 16 / 32 / 64 | 10.8% → 55.3% |
| | Human Colon Cancer P5 | probe, FFPE | 3.0.0 | 16 / 32 / 64 | 3.3% → 53.8% |
| | Six-cancer Colorectal Cancer | probe, FFPE | 3.0.0 | 16 / 32 / 64 | 4.9% → 7.9% |
| Human breast cancer | Human Breast Cancer | probe, fresh frozen | 3.1.1 | 16 / 32 / 64 | 4.2% → 44.7% |
| | Human Breast Cancer, 11 mm | probe, not stated | 4.1.0 | 16 / 32 / 64 | 2.8% → 38.0% |
| | Human Breast Cancer | probe, FFPE | 3.1.2 | 16 / 32 / 64 | no 100 level; 11.0% at 50 → 30.1% |

**Table S10.** Source of every section. All datasets are released under CC BY 4.0. Paths of the 10x Genomics files are relative to https://cf.10xgenomics.com/samples/spatial-exp/.

| Provider | Section | Source |
| --- | --- | --- |
| 10x Genomics | 11mm Human Breast Cancer | 4.1.0/Visium_HD_11mm_Human_Breast_Cancer/Visium_HD_11mm_Human_Breast_Cancer_binned_outputs.tar.gz |
| | 11mm Human Colon Cancer Fresh Frozen | 4.1.0/Visium_HD_11mm_Human_Colon_Cancer_Fresh_Frozen/Visium_HD_11mm_Human_Colon_Cancer_Fresh_Frozen_binned_outputs.tar.gz |
| | 11mm Human Pancreas | 4.1.0/Visium_HD_11mm_Human_Pancreas/Visium_HD_11mm_Human_Pancreas_binned_outputs.tar.gz |
| | 11mm Mouse Embryo | 4.1.0/Visium_HD_11mm_Mouse_Embryo/Visium_HD_11mm_Mouse_Embryo_binned_outputs.tar.gz |
| | 3prime Human Lymph Node | 4.1.0/Visium_HD_3prime_Human_Lymph_Node/Visium_HD_3prime_Human_Lymph_Node_binned_outputs.tar.gz |
| | 3prime Human Ovarian Cancer | 4.0.1/Visium_HD_3prime_Human_Ovarian_Cancer/Visium_HD_3prime_Human_Ovarian_Cancer_binned_outputs.tar.gz |
| | 3prime Human Tonsil | 4.1.0/Visium_HD_3prime_Human_Tonsil/Visium_HD_3prime_Human_Tonsil_binned_outputs.tar.gz |
| | 3prime Mouse Brain | 4.0.1/Visium_HD_3prime_Mouse_Brain/Visium_HD_3prime_Mouse_Brain_binned_outputs.tar.gz |
| | 3prime Mouse Embryo | 4.0.1/Visium_HD_3prime_Mouse_Embryo/Visium_HD_3prime_Mouse_Embryo_binned_outputs.tar.gz |
| | 3prime Mouse Kidney | 4.0.1/Visium_HD_3prime_Mouse_Kidney/Visium_HD_3prime_Mouse_Kidney_binned_outputs.tar.gz |
| | 3prime Mouse Ovary | 4.1.0/Visium_HD_3prime_Mouse_Ovary/Visium_HD_3prime_Mouse_Ovary_binned_outputs.tar.gz |
| | 6p5mm Human Heart | 4.1.0/Visium_HD_6p5mm_Human_Heart/Visium_HD_6p5mm_Human_Heart_binned_outputs.tar.gz |
| | Human Breast Cancer FFPE | 3.1.2/Visium_HD_Human_Breast_Cancer_FFPE/Visium_HD_Human_Breast_Cancer_FFPE_binned_outputs.tar.gz |
| | Human Breast Cancer Fresh Frozen | 3.1.1/Visium_HD_Human_Breast_Cancer_Fresh_Frozen/Visium_HD_Human_Breast_Cancer_Fresh_Frozen_binned_outputs.tar.gz |
| | Human Colon Cancer | 4.0.1/Visium_HD_Human_Colon_Cancer/Visium_HD_Human_Colon_Cancer_binned_outputs.tar.gz |
| | Human Colon Cancer P1 | 3.0.0/Visium_HD_Human_Colon_Cancer_P1/Visium_HD_Human_Colon_Cancer_P1_binned_outputs.tar.gz |
| | Human Colon Cancer P5 | 3.0.0/Visium_HD_Human_Colon_Cancer_P5/Visium_HD_Human_Colon_Cancer_P5_binned_outputs.tar.gz |
| | Human Colon Normal P3 | 3.0.0/Visium_HD_Human_Colon_Normal_P3/Visium_HD_Human_Colon_Normal_P3_binned_outputs.tar.gz |
| | Human Colon Normal P5 | 3.0.0/Visium_HD_Human_Colon_Normal_P5/Visium_HD_Human_Colon_Normal_P5_binned_outputs.tar.gz |
| | Human Kidney FFPE | 4.0.1/Visium_HD_Human_Kidney_FFPE/Visium_HD_Human_Kidney_FFPE_binned_outputs.tar.gz |
| | Human Lung Cancer | 3.0.0/Visium_HD_Human_Lung_Cancer/Visium_HD_Human_Lung_Cancer_binned_outputs.tar.gz |
| | Human Lung Cancer Fixed Frozen | 3.1.1/Visium_HD_Human_Lung_Cancer_Fixed_Frozen/Visium_HD_Human_Lung_Cancer_Fixed_Frozen_binned_outputs.tar.gz |
| | Human Lymph Node FFPE | 4.0.1/Visium_HD_Human_Lymph_Node_FFPE/Visium_HD_Human_Lymph_Node_FFPE_binned_outputs.tar.gz |
| | Human Ovarian Cancer FF | 4.0.1/Visium_HD_Human_Ovarian_Cancer_FF/Visium_HD_Human_Ovarian_Cancer_FF_binned_outputs.tar.gz |
| | Human Pancreas | 4.0.1/Visium_HD_Human_Pancreas/Visium_HD_Human_Pancreas_binned_outputs.tar.gz |
| | Human Prostate Cancer FFPE | 4.0.1/Visium_HD_Human_Prostate_Cancer_FFPE/Visium_HD_Human_Prostate_Cancer_FFPE_binned_outputs.tar.gz |
| | Human Tonsil Fresh Frozen | 3.1.1/Visium_HD_Human_Tonsil_Fresh_Frozen/Visium_HD_Human_Tonsil_Fresh_Frozen_binned_outputs.tar.gz |
| | Human Tonsil Fresh Frozen IF | 3.1.1/Visium_HD_Human_Tonsil_Fresh_Frozen_IF/Visium_HD_Human_Tonsil_Fresh_Frozen_IF_binned_outputs.tar.gz |
| | Mouse Brain | 4.0.1/Visium_HD_Mouse_Brain/Visium_HD_Mouse_Brain_binned_outputs.tar.gz |
| | Mouse Brain Fixed Frozen | 3.1.1/Visium_HD_Mouse_Brain_Fixed_Frozen/Visium_HD_Mouse_Brain_Fixed_Frozen_binned_outputs.tar.gz |

| **Provider** | **Section** | **Source** |
| --- | --- | --- |
| | Mouse Brain Fresh Frozen | 3.1.1/Visium_HD_Mouse_Brain_Fresh_Frozen/Visium_HD_Mouse_Brain_Fresh_Frozen_binned_outputs.tar.gz |
| | Mouse Embryo | 4.0.1/Visium_HD_Mouse_Embryo/Visium_HD_Mouse_Embryo_binned_outputs.tar.gz |
| | Mouse Kidney | 4.0.1/Visium_HD_Mouse_Kidney/Visium_HD_Mouse_Kidney_binned_outputs.tar.gz |
| | Mouse Lung Fresh Frozen | 3.1.1/Visium_HD_Mouse_Lung_Fresh_Frozen/Visium_HD_Mouse_Lung_Fresh_Frozen_binned_outputs.tar.gz |
| | Mouse Small Intestine | 4.0.1/Visium_HD_Mouse_Small_Intestine/Visium_HD_Mouse_Small_Intestine_binned_outputs.tar.gz |
| Cervilla et al., Zenodo record 17999961 | SixCancer Bladder Cancer | https://doi.org/10.5281/zenodo.17999961 (file visiumhd_Bladder.zip) |
| | SixCancer Colorectal Cancer | https://doi.org/10.5281/zenodo.17999961 (file visiumhd_Colorectal.zip) |
| | SixCancer Lung Cancer | https://doi.org/10.5281/zenodo.17999961 (file visiumhd_Lung.zip) |
| | SixCancer Lymphoma | https://doi.org/10.5281/zenodo.17999961 (file visiumhd_Lymphoma.zip) |
| | SixCancer Ovarian Cancer | https://doi.org/10.5281/zenodo.17999961 (file visiumhd_Ovarian.zip) |

**Table S11.** QC arms. $b$, bin size on which the method runs; every arm returns its verdict on 8 µm bins.

| Method | $b$ (µm) | Settings |
| --- | --- | --- |
| MAD, section-wide (scuttle) | 8, 16, 32, 64; 128 on runs with 512 µm-diameter LQRs | 3 MADs on library size and genes detected (low side) and mitochondrial fraction (high side) |
| SpotSweeper | 8, 16, 32, 64; 128 on runs with 512 µm LQRs | library size and genes detected (low side, log scale) and mitochondrial fraction (high side); 48 neighbours, 3 MADs; a bin flagged on any metric is removed |
| SpotSweeper, widened | 8 | 192, 768 and 3072 neighbours, otherwise as for SpotSweeper |
| SpotSweeper, package default | 8 | 36 neighbours, otherwise as for SpotSweeper |
| miQC | 8, 64 | removes bins whose posterior probability of being compromised exceeds 0.75; package defaults otherwise |
| SpatialArtifacts | 8, 16 | Visium HD mode on library size, 3 MADs, regions of at least 20 bins classed as large; this mode accepts 8 and 16 µm bins only |
| MAD, boundary corrections | 64 | library size and genes detected divided by the number of 8 µm bins covered; or partly covered bins left out of the threshold and kept |
| No filter (reference) | 8 | keeps every in-tissue bin, as in the Seurat vignette |
| Fixed cutoff (reference) | 8, 64 | removes bins with at most $100\,(b/8)^2$ UMIs, adapted from the Bioconductor spatial book |
